# Phage T7 microprotein Gp1.5 modulates Cpx-mediated stress adaptation to promote infection

**DOI:** 10.64898/2026.11.30.770192

**Authors:** Yueyue Liu, Kenn Gerdes, Yong Everett Zhang

## Abstract

Host stress adaptation can make bacteria less permissive to phage infection, but how phages overcome such physiological barriers remains poorly understood. Here we show that Gp1.5, a previously uncharacterized early T7 microprotein of fewer than 30 amino acids, promotes infection by remodeling host envelope stress adaptation. Gp1.5 inhibited *Escherichia coli* growth specifically under nutrient limitation, and a suppressor screen in this state yielded an activating *cpxA* allele. Activating alleles protected cells through CpxR while restricting T7 plaque expansion and lysis, identifying Cpx signaling as a barrier to infection; consistently, deleting *gp1.5* impaired infection in both rich and nutrient-limited media, and loss of *cpxR* partially alleviated this defect. Gp1.5 associated with CpxA, and the association tracked with function in both directions: substitutions that weakened Gp1.5 activity reduced CpxA co-recovery and impaired infection, whereas activating CpxA variants recovered less Gp1.5. Accordingly, T7Δ*gp1.5* elicited greater CpxR-dependent *cpxP* expression than wild-type T7 during early infection. Expressed alone, however, Gp1.5 raised *cpxP* output and induced a Cpx-independent phage shock response, revealing envelope effects beyond Cpx restraint. Gp1.5 thus illustrates how a phage microprotein can remodel host stress physiology to secure infection.

## Introduction

Bacteriophages replicate in bacterial populations whose physiology is continually reshaped by nutrient availability, growth history and environmental stress. They therefore encounter not only dedicated antiviral defense systems^1,2^, but also stress-associated host states that can limit productive infection^3–5^. Most characterized phage countermeasures neutralize specialized defense modules^6,7^, yet nutrient limitation, slow growth and stress adaptation can make otherwise viable cells poor substrates for viral production^3,5^. Unlike dedicated immunity, these physiological barriers do not require recognition of an invader; they arise when the cellular state cannot efficiently support a productive replication cycle. T7 Gp5.7 illustrates this principle by inhibiting RpoS-containing RNA polymerase and supporting phage development in stationary-phase cells^8^. Likewise, the T7 portal protein Gp8 counteracts stringent-response-mediated restriction^9^, showing that a global stress program can itself become a barrier to infection.

The bacterial cell envelope is a particularly important interface in this broader conflict^10,11^. Phage infection can substantially alter envelope structure and mechanics, particularly during lysis^12^. In Gram-negative bacteria, the CpxA/CpxR two-component system monitors such perturbations and coordinates adaptive responses^13,14^. Although first characterized as a periplasmic stress pathway^15^, Cpx signaling also responds to inner-membrane stress and regulates the biogenesis and turnover of respiratory complexes^16,17^. The pathway also controls protein folding, transport and other physiological functions^18–21^. Together, these properties place Cpx at the intersection of envelope homeostasis, protein quality control and metabolic adaptation, making it a plausible determinant of phage permissiveness in stress-associated host states, a possibility that has not been tested experimentally^22^.

Bacteriophage T7 provides a genetically tractable system for connecting the functions of individual phage proteins to infection phenotypes^23,24^. Its earliest genes are transcribed by host RNA polymerase before transcription switches to the phage-encoded polymerase, a transition during which Gp2 inhibits the host enzyme^25,26^, positioning early gene products to act at the host-phage interface. Several of these proteins target host physiology directly: Gp0.4 inhibits FtsZ assembly and host cell division^27^, and Gp0.6 inhibits the actin homolog MreB^28^. The *gp1.5* gene belongs to the same early transcriptional program^29^ and encodes a microprotein of fewer than 30 amino acids, but its physiological function remains unknown. We previously found that ectopic Gp1.5 expression inhibits *Escherichia coli* growth in M9 glycerol minimal medium but not detectably in rich LB medium^9^. This conditional phenotype suggested that the importance of the host process engaged by Gp1.5 depends on cellular physiological state.

Here, we exploit this conditional phenotype to define a physiological function for Gp1.5. A screen for spontaneous suppressors of Gp1.5 toxicity under nutrient limitation pointed to the CpxA/CpxR envelope stress system, and subsequent genetics placed Gp1.5 and Cpx in opposition: activating *cpxA* alleles protected cells through CpxR while restricting T7 plaque development and lysis, whereas loss of *cpxR* partially alleviated the infection defect caused by *gp1.5* deletion. Gp1.5 associated with CpxA, and Gp1.5 variants with reduced activity showed both diminished CpxA co-recovery and impaired infection, while activating CpxA variants recovered less Gp1.5. During early infection, Gp1.5 limited net CpxR-dependent *cpxP* output, although expressed alone it perturbed the envelope more broadly, inducing Cpx, a Cpx-independent Psp response and a wider transcriptional program. Together, these findings identify Cpx-mediated stress adaptation as a physiological barrier to T7 and establish Gp1.5 as an early microprotein that promotes infection by remodeling host envelope stress physiology.

## Results

### Activated Cpx signaling specifically protects against Gp1.5 toxicity under nutrient limitation

Consistent with our previous report^9^, induction of *gp1.5* caused a pronounced reduction in colony formation on M9 glycerol minimal agar, whereas no detectable toxicity was observed on LB agar (**Fig. 1A**). This conditional phenotype exposed a host state in which Gp1.5 became strongly growth inhibitory. To identify pathways that could oppose Gp1.5 in this state, we selected spontaneous suppressors that regained growth during Gp1.5 expression. Whole-genome sequencing identified a CpxA R93S substitution, and reconstruction of this allele in an otherwise wild-type background fully recapitulated suppression (**Fig. 1B**). Thus, a single substitution in the Cpx sensor kinase was sufficient to protect cells from Gp1.5.

**Figure 1.**
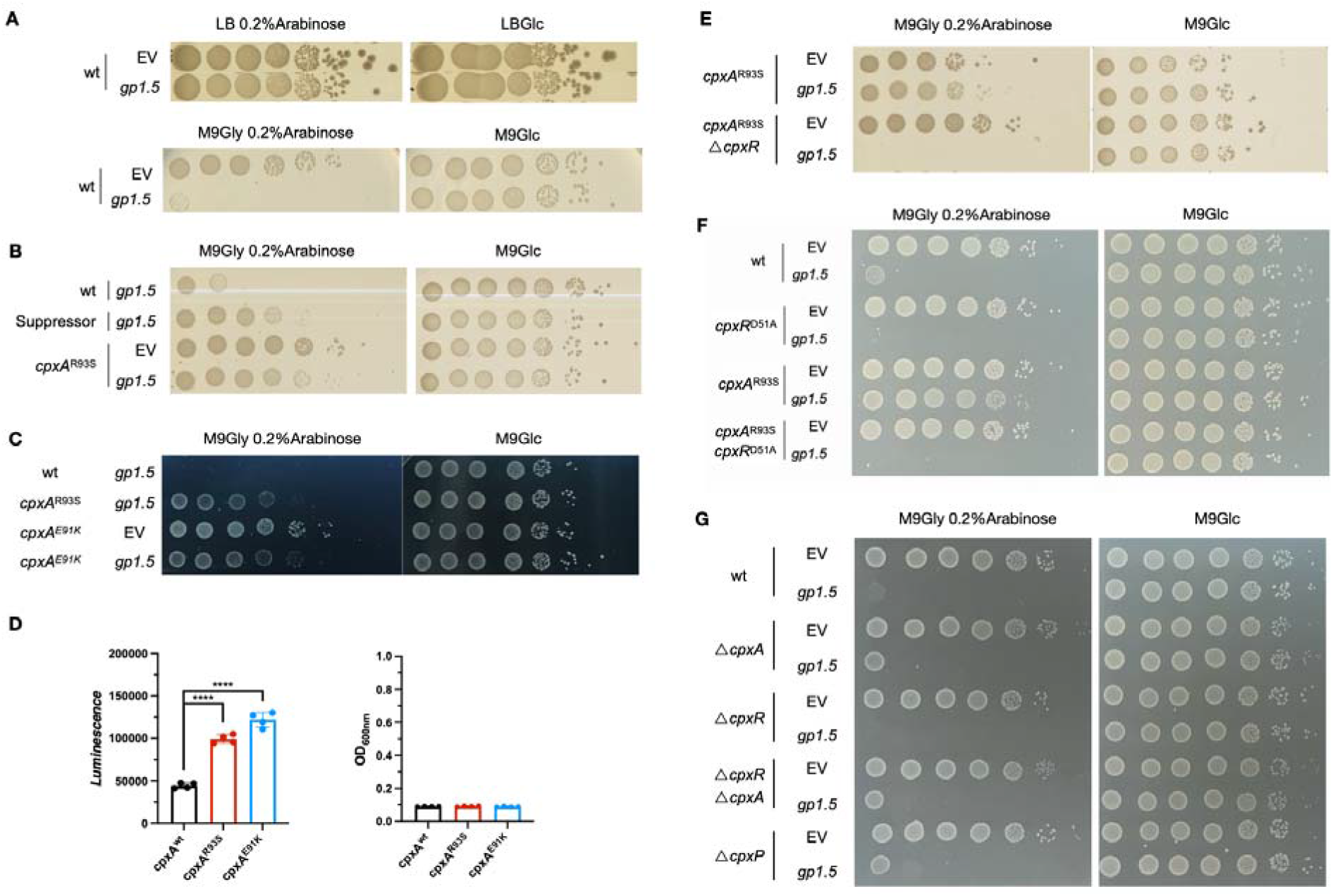
Activated Cpx signaling protects against Gp1.5 toxicity. **A**, Serial dilution assays of wild-type *Escherichia coli* MG1655 carrying empty vector (EV) or pBAD33-*gp1.5* under inducing and repressing conditions in rich (LB) and minimal (M9) media. **B**, Serial dilution assay showing recovery of growth during Gp1.5 expression in the spontaneous suppressor isolate and in the reconstructed *cpxA* R93S strain; the corresponding EV control is shown for the reconstructed strain. **C**, Suppression of Gp1.5 toxicity by the independently reconstructed activating *cpxA* alleles R93S and E91K. **D**, *cpxP* reporter output and OD_600nm_ 2 h after transfer from LB to M9 glycerol. **E**, Requirement for *cpxR* in the protection conferred by *cpxA* R93S. **F**, Requirement for phosphorylation-competent CpxR, tested using CpxR D51A, in the protection conferred by *cpxA* R93S. **G**, Gp1.5 toxicity in the indicated Cpx-pathway deletion backgrounds. For the spotting assays (**A-C** and **E-G**), the indicated strains carried EV or pBAD33-*gp1.5*. Repressing conditions were LB or M9 containing 0.2% glucose (LBGlc, M9Glc); inducing conditions were LB containing 0.2% arabinose or M9 containing 0.4% glycerol (Gly) and 0.2% arabinose. Plates contained 25 µg/mL chloramphenicol. Spotting assays are representative of at least three independent experiments. **D**, Individual values and mean ± SD are shown; comparisons are as indicated (unpaired two-tailed Student’s *t*-tests; \*\*\*\**P* < 0.0001).

Because a suppressor mutation could act by broadly increasing tolerance to phage proteins, we first tested the specificity of CpxA R93S. The allele failed to rescue the growth defects caused by six other T7 proteins that are toxic in minimal medium^9^ (**Fig. S1A**), demonstrating a specific relationship with Gp1.5. We next asked whether suppression reflected activation of the Cpx pathway rather than a unique property of R93S. R93 lies in a CpxA sensor-domain region previously implicated in signal regulation^30^, and a second activating allele, E91K, also suppressed Gp1.5 toxicity (**Fig. 1C**). Both alleles increased *cpxP* reporter output after transfer from LB to M9 glycerol, whereas output remained low in the Δ*cpxR* control (**Fig. 1D and Fig. S1B**). To determine whether protection extended beyond this sensor-domain region, we examined the juxtamembrane / cytoplasmic R191L activating allele. R191L likewise elevated *cpxP* output and suppressed Gp1.5 toxicity (**Fig. S1C-E**). Thus, protection was associated with an activated Cpx signaling state rather than with R93S alone.

Having established that several activating *cpxA* alleles suppress Gp1.5 toxicity, we asked whether protection required signaling through CpxR. Deletion of *cpxR* or replacement of its conserved phospho-accepting residue with alanine abolished the protection conferred by CpxA R93S (**Fig. 1E,F**). In contrast, deletion of *cpxA*, *cpxR*, *cpxP*, or both *cpxA* and *cpxR* did not relieve Gp1.5 toxicity (**Fig. 1G**). Thus, activated CpxA/CpxR signaling protects cells from Gp1.5, whereas Gp1.5 can inhibit growth independently of an intact Cpx pathway. This distinction suggested that Gp1.5 has additional cellular effects and prompted us to test whether the host-protective Cpx state also restricts T7 infection.

### Activated Cpx signaling restricts T7 infection whereas Gp1.5 promotes infection

The host-protective effect of activating *cpxA* alleles predicted that the same signaling state would be detrimental to T7 infection. Consistent with this prediction, wild-type T7 formed smaller plaques on CpxA R93S and E91K cells than on the wild-type host on M9 glycerol agar, whereas the differences were much smaller on LB (**Fig. 2A and Fig. S2A**). Deletion of *cpxR* produced the opposite phenotype, supporting larger plaques than the wild-type host, so CpxR-dependent output restricted T7 even without an activating *cpxA* allele. The strong condition dependence of these effects paralleled the conditional toxicity of Gp1.5: the same activating alleles restricted T7 in M9 glycerol but not appreciably in LB, so the consequence of an activated Cpx state depended on host growth state, not on Cpx activation alone.

**Figure 2.**
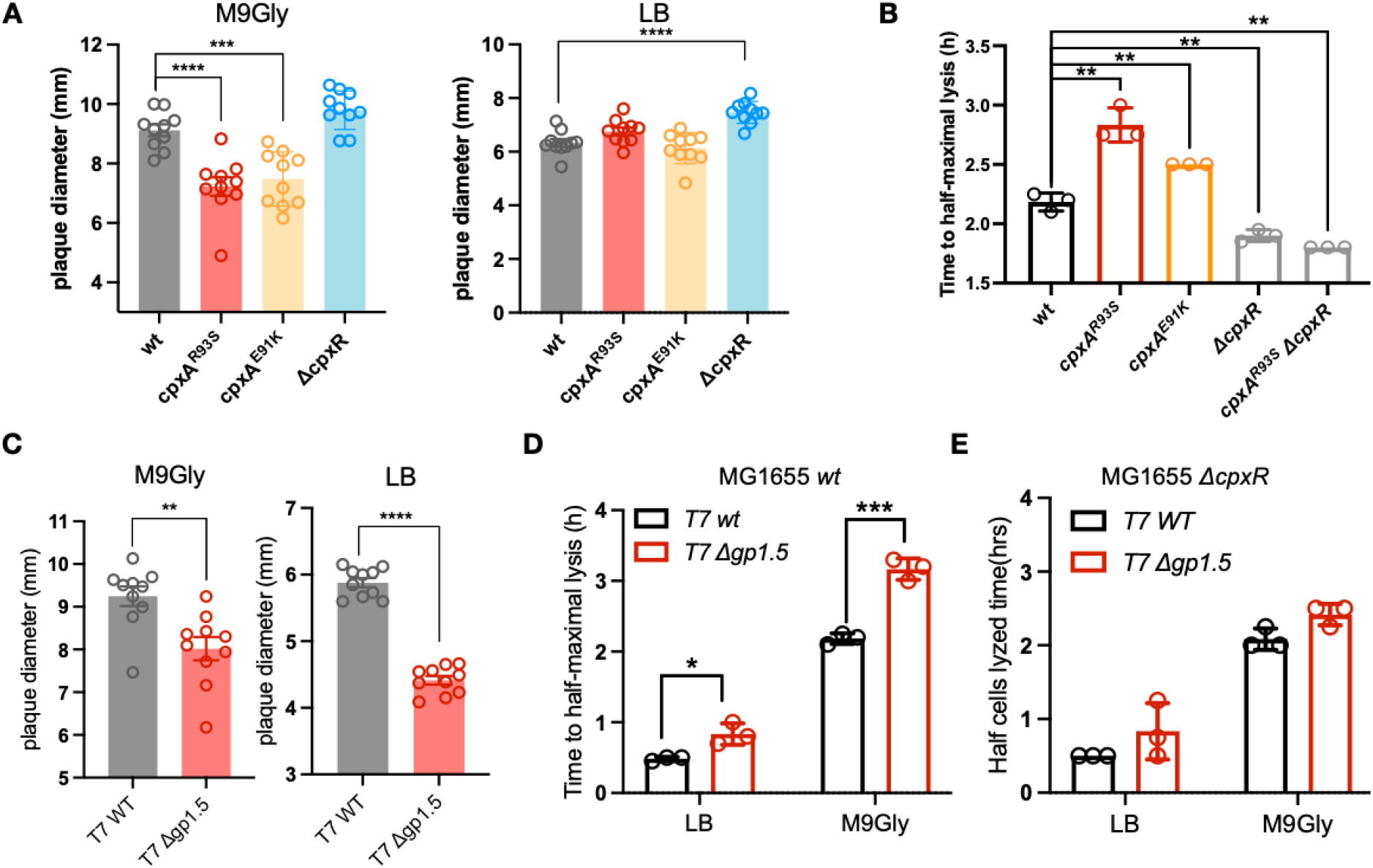
Cpx signaling state and Gp1.5 function influence T7 infection. **A**, Plaque diameters of wild-type T7 on the indicated host backgrounds in M9 glycerol (M9Gly) and LB. **B**, Time to half-maximal lysis by wild-type T7 in the indicated Cpx backgrounds after transfer to M9 glycerol. **C**, Plaque diameters of wild-type T7 and *T7*Δ*gp1.5* on wild-type MG1655 in M9 glycerol and LB. **D,E**, Time to half-maximal lysis of wild-type T7 and *T7*Δ*gp1.5* in wild-type MG1655 (**D**) or Δ*cpxR* cells (**E**) after transfer to LB or M9 glycerol. All liquid-culture assays used cells pregrown to stationary phase in LB and washed before transfer. Points in A and C represent individual plaques; points in B, D and E represent independent cultures. Data are shown as mean ± SD with individual values. Statistical annotations indicate unpaired two-tailed Student’s *t*-tests: \**P* < 0.05, \*\**P* < 0.01, \*\*\**P* < 0.001, \*\*\*\**P* < 0.0001.

Because plaque size integrates repeated rounds of infection and spatial spread, we next measured lysis in liquid culture. Stationary-phase LB cultures were washed, transferred to LB or M9 glycerol and infected with T7 at an MOI of 0.1. Activating CpxA alleles delayed lysis in M9 glycerol, and deletion of *cpxR* abolished the R93S-dependent delay (**Fig. 2B**); the effects were minor in LB (**Fig. S2B**). Accordingly, subsequent liquid-culture infection assays used M9 glycerol unless stated otherwise. Deletion of *cpxA* also delayed lysis, with a larger effect in M9 glycerol than in LB (**Fig. S2C**). However, this phenotype should not be interpreted as evidence that CpxA itself promotes infection: CpxA has both kinase and phosphatase activities, and CpxR can be phosphorylated independently of CpxA^31,32^. Thus, Δ*cpxA* creates an altered signaling state rather than a pathway-off control.

These results established that the signaling state of the host Cpx pathway influences T7 infection. We next asked whether the phage-encoded Gp1.5 protein contributes to infection. A T7 Δ*gp1.5*::*trxA* mutant, termed *T7*Δ*gp1.5* below, formed smaller plaques than wild-type T7 on both M9 glycerol and LB agar (**Fig. 2C** and **Fig. S2D**). In liquid culture, *T7*Δ*gp1.5* lysed wild-type cells more slowly in both media, with a larger delay in M9 glycerol; and a genetically complemented phage restored lysis kinetics toward the wild-type profile in M9 glycerol (**Fig. 2D** and **Fig. S2E**). Thus, Gp1.5 supports productive infection across media, with its contribution most evident in M9 glycerol.

Because activated Cpx signaling restricted T7 infection and Gp1.5 toxicity, and Gp1.5 promoted infection, we asked whether the *gp1.5* deletion infection defect can be rescued by the absence of Cpx host signal. The lysis difference between wild-type T7 and T7Δ*gp1.5* was smaller in Δ*cpxR* cells than in wild-type cells (**Fig. 2D,E**), indicating partial alleviation of the *gp1.5* deletion defect. Conversely, the activating CpxA R93S allele increased the delay caused by deletion of *gp1.5* (**Fig. S2F**). Together, these results show that CpxR-dependent restriction contributes to, but does not fully explain, the requirement for Gp1.5 during infection. This genetic relationship prompted us to test whether Gp1.5 physically associates with CpxA.

### Gp1.5 associates with CpxA through determinants that also support infection

The genetic evidence that Cpx signaling can form a physiological barrier to T7 raised the possibility that Gp1.5 physically engages CpxA. Standard bacterial two-hybrid vectors did not stably maintain the CpxA fusions, so we placed them under control of the pBAD promoter. This modified assay produced interaction signals in two fusion orientations, whereas the corresponding empty-vector combinations yielded no signal (**Fig. 3A**). In an independent assay, His-tagged CpxA co-purified C-terminally FLAG-tagged Gp1.5, whereas the vector control did not (**Fig. 3B**). As a control, FLAG-tagged Gp1.5 retained its growth-inhibitory activity (**Fig. S3A**). Together, these orthogonal assays support an association between Gp1.5 and CpxA.

**Figure 3.**
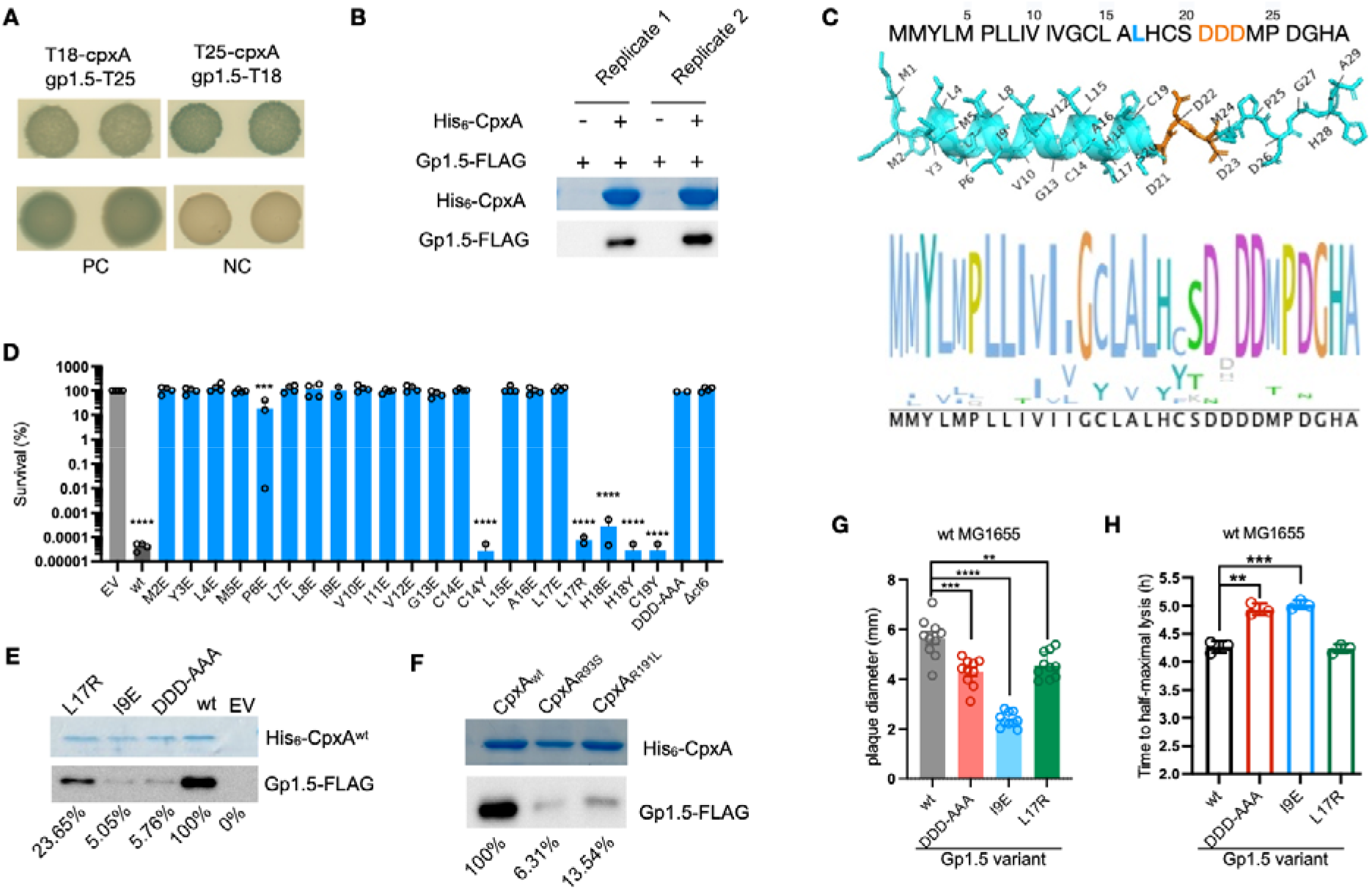
Gp1.5 association and functional determinants. **A**, Bacterial two-hybrid assays for Gp1.5 and CpxA in two fusion orientations; PC and NC denote positive and negative controls. **B**, Co-purification of Gp1.5-FLAG with His_6_-CpxA in two replicates and the corresponding vector controls. **C**, Gp1.5 sequence, predicted protein conformation and conservation, highlighting the hydrophobic segment, L17 and the acidic D21D22D23 motif. **D**, Relative colony recovery after expression of the indicated Gp1.5 variants, normalized to the corresponding repressing condition; Δct6 denotes deletion of the last six residues. **E**, Co-purification of the indicated Gp1.5-FLAG variants with wild-type His_6_-CpxA. **F**, Co-purification of wild-type Gp1.5-FLAG with His_6_-tagged wild-type, R93S or R191L CpxA. Percentages in E and F denote recovery relative to the respective wild-type reference in that assay. **G,H,** Plaque diameters (**G**) and time to half-maximal lysis (**H**) for T7 phages carrying wild-type *gp1.5*, DDD-AAA, I9E or L17R in wild-type MG1655. Plaque assays were performed on M9 glycerol agar; liquid-culture assays used stationary-phase LB cultures transferred to M9 glycerol. DDD-AAA denotes D21A/D22A/D23A. Individual values, mean ± SD and statistical annotations are shown. Panel D comparisons are versus EV; comparisons in G and H are indicated by brackets (unpaired two-tailed Student’s *t*-tests; \*\**P* < 0.01, \*\*\**P* < 0.001, \*\*\*\**P* < 0.0001). Points in G represent individual plaques and those in H independent cultures.

We next sought to identify the Gp1.5 determinants required for toxicity. Sequence analysis revealed a hydrophobic N-terminal segment and a conserved acidic D21D22D23 motif (**Fig. 3C** and **Fig. S3B**). AlphaFold 3 models repeatedly placed the Gp1.5 N terminus near the membrane-spanning region of CpxA, but the low interface scores (ipTM 0.25-0.31) did not support a reliable structural model of the complex (**Fig. S3C-E**). We therefore used the predictions only to nominate residues for experimental testing. Glutamate substitutions within the hydrophobic segment frequently abolished toxicity, as did replacement of D21D22D23 with alanines or deletion of the last six residues (**Fig. 3D**). Consistent with this pattern, L17E was non-toxic, whereas L17R retained substantial toxicity. Notably, substitutions found among Gp1.5 homologs (C14Y, C19Y, H18E and H18Y) also retained toxicity when introduced into the T7 protein, indicating that naturally occurring variation at these positions is compatible with Gp1.5 cellular activity (**Fig. 3D**). Together, these results identify both the hydrophobic N terminus and the acidic motif as determinants of Gp1.5 toxicity.

To determine whether residues that affected Gp1.5 toxicity also influenced CpxA association, we tested representative variants in the co-purification assay. The non-toxic I9E and DDD-AAA variants showed markedly reduced recovery with wild-type CpxA, whereas L17R, which retained partial toxicity, showed an intermediate level of association (**Fig. 3E**). As controls, the FLAG-tagged proteins retained the corresponding toxicity pattern (**Fig. S3A**). Reciprocally, the activating CpxA R93S and R191L variants recovered less wild-type Gp1.5 than wild-type CpxA (**Fig. 3F**). Thus, Gp1.5 toxicity correlated with CpxA co-recovery.

Finally, we asked whether the same Gp1.5 residues contribute to infection. T7 phages carrying I9E or DDD-AAA formed smaller plaques and lysed wild-type cells later than wild-type T7. L17R, which retained partial toxicity, also reduced plaque diameter but retained lysis kinetics close to wild-type T7 (**Fig. 3G,H and Fig. S3F**). Thus, residues required for Gp1.5-mediated toxicity and efficient CpxA association also support infection, although plaque development and liquid-culture lysis were not affected identically by each substitution.

### Gp1.5 modulates CpxR-dependent transcription during ectopic expression and T7 infection

Because Gp1.5 associates with CpxA, we next asked how it influences CpxR-dependent transcription. We used a *cpxP* reporter in wild-type, Δ*cpxA* and Δ*cpxR* cells to distinguish loss of CpxA from loss of CpxR-dependent output. We first examined ectopic Gp1.5 expression before testing the same reporter during infection. After transfer from LB to M9 glycerol, wild-type cells carrying *gp1.5* showed higher *cpxP* reporter activity than EV controls (**Fig. 4A**). The difference was already evident at the pre-induction time points and increased after arabinose addition at 4 h. In Δ*cpxA* cells, reporter output remained substantial in both EV and *gp1.5* cultures, with only a modest additional increase in the *gp1.5* culture after arabinose addition; by contrast, both Δ*cpxR* cultures remained low (**Fig. 4B**). Substantial output in Δ*cpxA* but not Δ*cpxR* indicates that CpxR-dependent transcription can persist without CpxA. This pattern is compatible with the fact that CpxR can receive phosphate through CpxA-independent routes^32^ and provides a plausible explanation for the inhibitory phenotype of Δ*cpxA* on T7 infection (**Fig. S2C**). The *cpxP* reporter therefore measures net CpxR-dependent transcription, not CpxA kinase activity alone.

**Figure 4.**
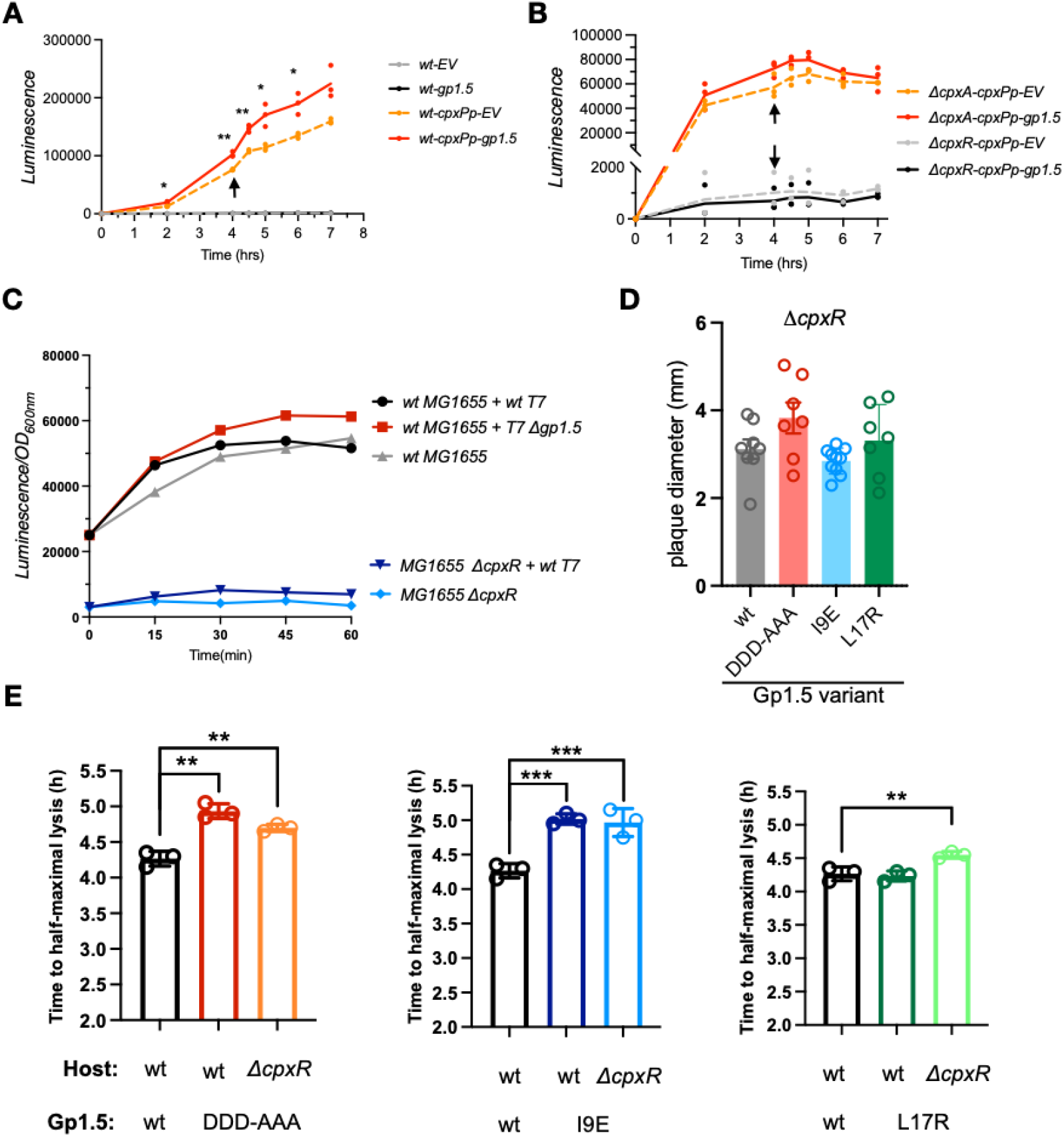
CpxR output and assay-dependent infection phenotypes. **A,B**, *cpxP* reporter output in wild-type cells (**A**) and Δ*cpxA* or Δ*cpxR* cells (**B**) carrying EV or *gp1.5*. The time axis denotes time after inoculation into M9 glycerol; arrows mark arabinose addition at 4 h. **C**, normalized *cpxP* reporter output during the first hour after infection with wild-type T7 or *T7*Δ*gp1.5*; uninfected and Δ*cpxR* controls are included. Panel C is a representative time course from three independent experiments; time zero denotes phage addition, and the corresponding OD_600nm_ measurements are shown in **Fig. S4A**. **D,** Plaque diameters of wild-type and *gp1.5* point-mutant phages on Δ*cpxR* cells on M9 glycerol agar. **E,** Time to half-maximal lysis for each point-mutant phage in wild-type and Δ*cpxR* hosts after stationary-phase LB pregrowth and transfer to M9 glycerol, with wild-type T7 in wild-type MG1655 as the reference. Reporter panels A,B show the original individual observations and curves. Time-point tests compare *gp1.5* with EV in the same host; \**P* < 0.05 and \*\**P* < 0.01. Infection summaries (D,E) show mean ± SD and individual values. Statistical brackets in E retain the original comparisons (unpaired two-tailed Student’s *t*-tests; \*\**P* < 0.01, \*\*\**P* < 0.001). Points in D denote plaques and those in E independent cultures.

We next measured the same *cpxP* output during T7 infection, comparing wild-type T7 with T7Δ*gp1.5*. During the first hour of infection, T7Δ*gp1.5* produced higher *cpxP* reporter activity than wild-type T7 at the later sampled time points, whereas Δ*cpxR* controls remained low (**Fig. 4C**). OD_600nm_ remained stable over this interval, with no detectable cell lysis (**Fig. S4A**). Reporter activity also increased in uninfected wild-type cells after transfer to M9 glycerol, consistent with the medium engaging activated Cpx signaling. Thus, Gp1.5 limits net CpxR-dependent *cpxP* output during infection. This differs from ectopic expression of *gp1.5*, where Gp1.5 increases *cpxP* output: expressed alone, Gp1.5 generates an envelope perturbation sensed by Cpx, whereas during infection it reduces the stronger Cpx response observed without *gp1.5*. Together, the reporter assays show that Gp1.5 perturbs envelope physiology while limiting CpxR-dependent adaptation in the infection context.

If Gp1.5 promotes infection in part by limiting CpxR-dependent restriction, eliminating *cpxR* should mitigate the defects of Gp1.5 point mutants. This prediction was supported by the plaque assay: the pronounced relative defects of I9E and DDD-AAA in wild-type cells (**Fig. 3G**) were no longer evident in Δ*cpxR* cells (**Fig. 4D**). In liquid culture, however, deletion of *cpxR* did not uniformly restore mutant-phage lysis. DDD-AAA shifted only modestly, I9E changed little and L17R lysed later in the comparison shown (**Fig. 4E and Fig. S4B-D**). Thus, CpxR contributes to the point-mutant phenotypes, but the incomplete and assay-dependent rescue again indicated that Gp1.5 affects host physiology beyond the Cpx branch.

### Gp1.5 elicits Cpx-independent membrane stress and broader physiological remodeling

The preceding results indicated a Cpx-independent component of Gp1.5 effect: Gp1.5 remained toxic in cells lacking CpxA or CpxR (**Fig. 1G**), and loss of *cpxR* did not uniformly rescue the infection defects of T7Δ*gp1.5* or the point-mutant phages (**Fig. 2E**, **Fig. 4E, Fig. S2F** and **Fig. S4B-D**). We therefore monitored the Psp response as a Cpx-independent readout of inner-membrane stress. Ectopic expression of Gp1.5 increased *pspA* reporter output in wild-type, Δ*cpxA* and, more importantly, the Δ*cpxR* cells (**Fig. 5A-C**), showing that its effects on the envelope extend beyond Cpx. Gp1.5 toxicity was also reduced at 30 °C relative to 37 °C (**Fig. S4E**), further indicating that its cellular activity depends on envelope physiological state.

**Figure 5.**
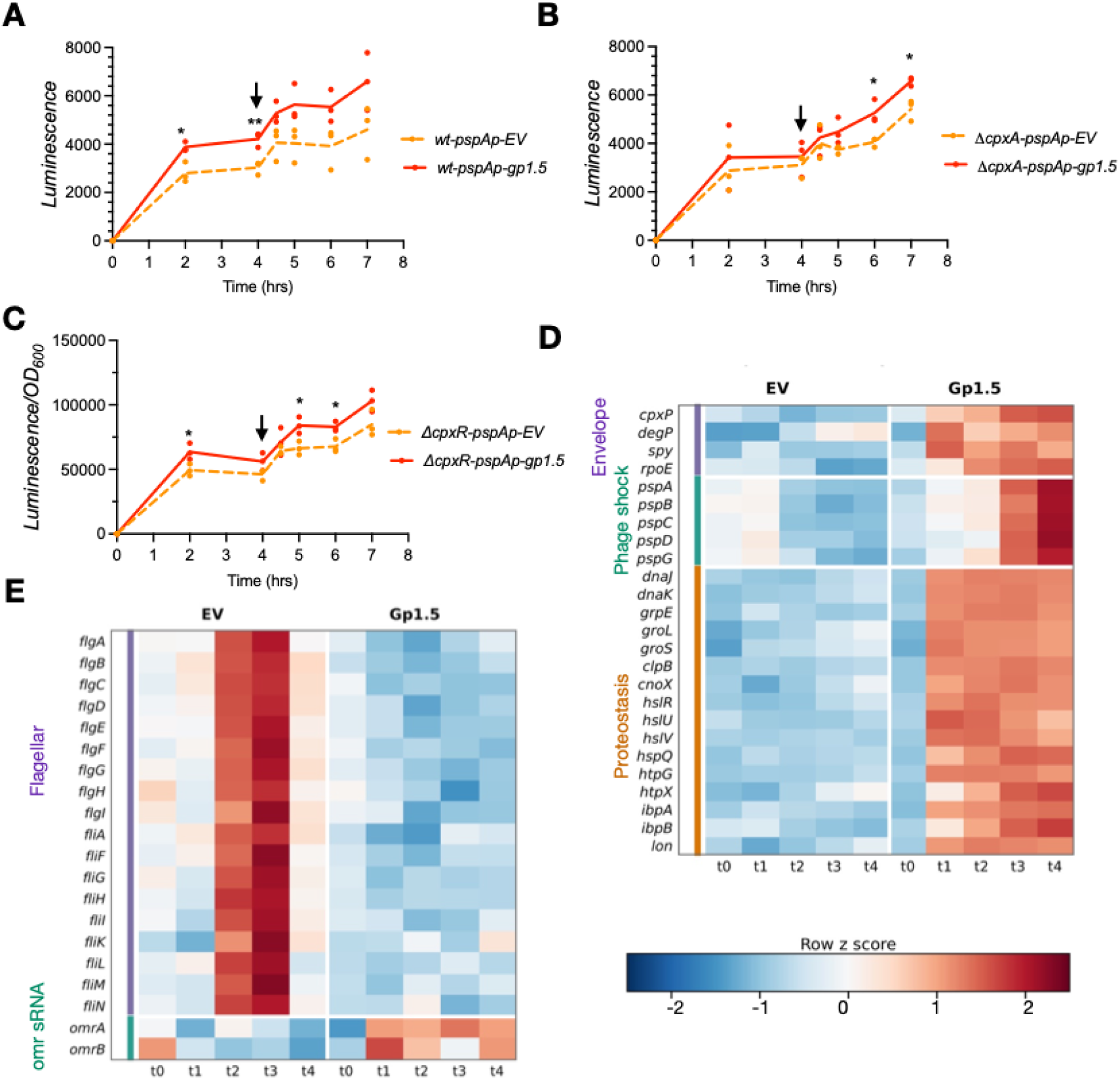
Cpx-independent stress and transcriptional responses induced by Gp1.5. **A-C**, *pspA* promoter output in wild-type (**A**), Δ*cpxA* (**B**) and Δ*cpxR* (**C**) cells carrying EV or *gp1.5*. Arrows mark arabinose addition at 4 h after inoculation. Reporter symbols indicate comparisons between *gp1.5* and EV within the same background and time point (unpaired two-tailed Student’s *t*-tests; \**P* < 0.05, \*\**P* < 0.01). **D**, Heatmap of representative envelope-stress, phage-shock and proteostasis genes. **E**, Heatmap of flagellar genes and *omrA*/*omrB*. Heatmaps show row-wise *z* scores of condition-by-time mean normalized log_2_ counts per million. t0-t4 correspond to immediately before induction and 0.5, 2, 3 and 4 h afterward. EV t4 contains two biological replicates; the other groups contain three. The color scale displayed with D also applies to E.

To determine whether the Cpx and Psp responses formed part of a broader stress-associated physiological program, we performed time-resolved RNA sequencing after *gp1.5* induction in M9 glycerol. Three independent cultures carrying empty vector or *gp1.5* were sampled immediately before induction and at 0.5, 2, 3 and 4 h thereafter. Growth inhibition became detectable after approximately 2 h (**Fig. S5A**). Of the 30 collected samples, EV4-t4 was excluded before modeling because its global expression profile resembled those of the *gp1.5* t4 samples and it contained abundant *gp1.5* reads, consistent with a sample swap; 29 samples therefore remained for analysis. Multidimensional scaling showed tight clustering of biological replicates and overlap of the two t0 before-induction groups, indicating similar baseline expression before induction (**Fig. S5B**). Interaction contrasts identified 63, 229, 210 and 283 genes with FDR < 0.05 and |log₂ fold change| ≥ 1 at the four successive time points, comprising 440 unique genes (**Fig. S5C**). In the direct t0 comparison, no genes met both thresholds, indicating that the cultures were equivalent before induction, and *araA* increased similarly in both cultures, confirming comparable induction (**Fig. S5D**).

Genes whose expression increased more strongly over time in Gp1.5-expressing cells than in empty-vector controls were enriched for protein folding, heat response, phage shock, transport, carbon metabolism and sulfur assimilation (**Fig. S5E-H**; Data S1). Genes showing the opposite pattern were enriched for flagellar assembly, chemotaxis and other physiological processes. Chaperone and proteostasis genes, including *dnaJK*, *groESL*, *clpB*, *lon* and *ibpAB*, responded at 0.5 h, before growth inhibition became detectable. The *pspABCD* operon was induced from 2 h onward, and *cpxP* also increased (**Fig. 5D**). These changes place the Cpx and Psp reporter phenotypes within a broader, time-dependent stress program.

The flagellar program provided one example of this broader reorganization. Flagellar transcripts increased coordinately in empty-vector cultures at 2-3 h, whereas this increase was largely absent from Gp1.5-expressing cultures. The small RNAs *omrA* and *omrB* increased before or alongside this divergence (**Fig. 5E**). Because *omrA* and *omrB* can inhibit *flhDC* translation^33^, they may contribute to the failure to induce flagellar genes, although this regulatory link was not tested here. Together, the reporter and transcriptomic data place the genetically defined Cpx branch within a broader Gp1.5-driven remodeling of envelope stress physiology (**Fig. 6**). This broader component provides a plausible basis for both the persistence of ectopic Gp1.5 toxicity in Cpx-deficient cells and the incomplete rescue of Gp1.5-defective phages by deletion of *cpxR*.

**Figure 6.**
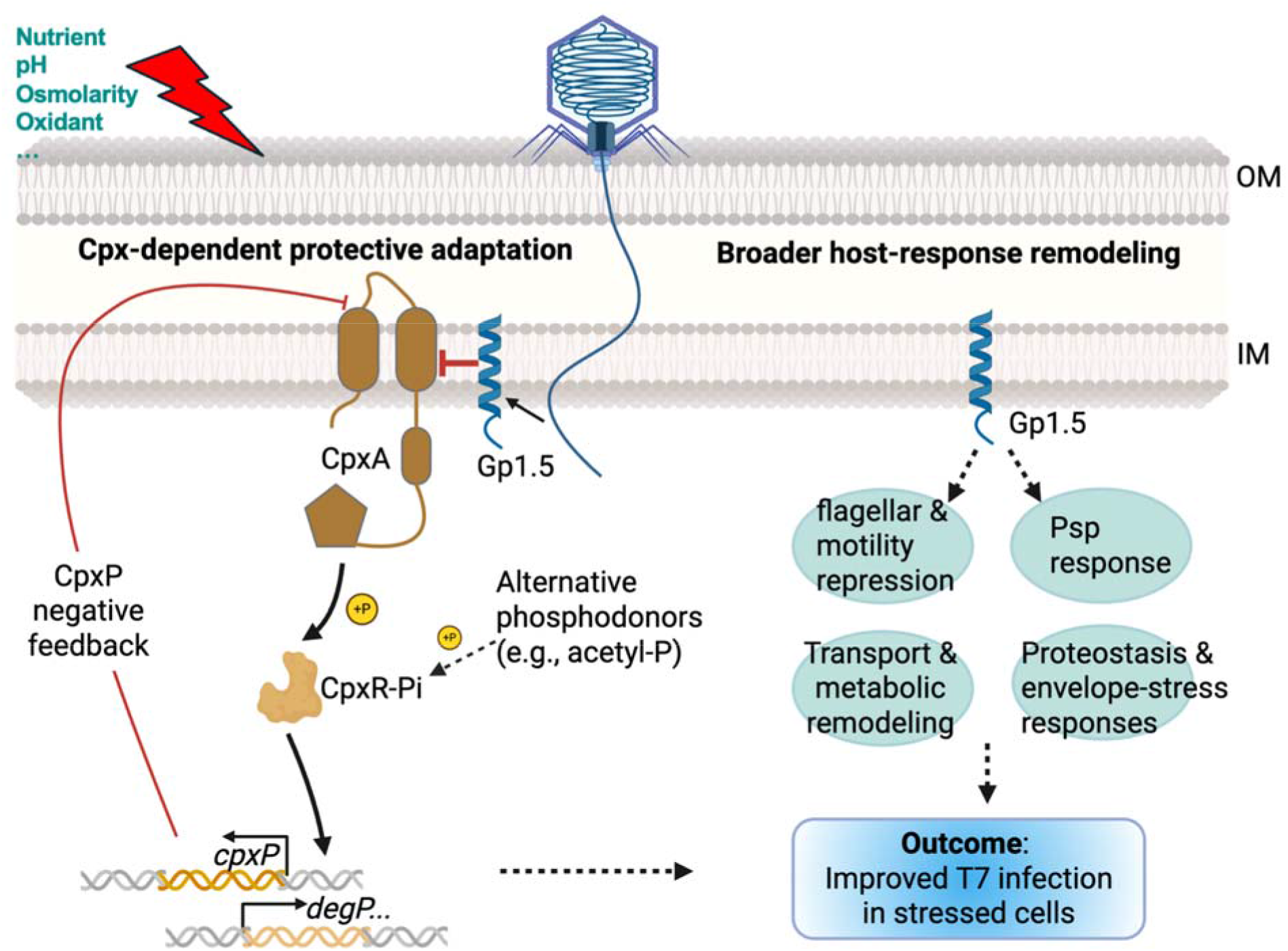
Working model of Gp1.5-mediated remodeling of host stress physiology. Environmental and host-associated stresses can engage Cpx-dependent envelope adaptation and reduce cellular permissiveness to T7. In the infection model supported here, Gp1.5 associates with CpxA and limits net CpxR-dependent output, thereby reducing one host-protective branch. Gp1.5 also perturbs envelope physiology beyond Cpx, as reflected by Psp induction and changes in proteostasis, transport, metabolism and motility during ectopic expression. These combined activities are proposed to support productive infection in physiologically constrained host cells.

## Discussion

Cpx-mediated stress adaptation restricts T7 infection, and Gp1.5 limits this restriction. What makes the relationship instructive is that Cpx is not an antiviral system. It is a housekeeping pathway that senses envelope perturbation and reallocates protein folding, transport, respiratory-complex biogenesis and metabolic capacity, the same capacities that a productive T7 burst consumes. Activating Cpx therefore lowers permissiveness without any recognition of the phage, and the restriction observed here is most simply explained as a by-product of host adaptation rather than a response directed at T7^34^. Two features of the data mark this as a physiological rather than an immune barrier. First, it was conditional: activating *cpxA* alleles restricted plaque development and delayed lysis in M9 glycerol but had minor effects in LB, and the requirement for *gp1.5* followed the same dependence on host state. A barrier of this kind is set by the host’s nutritional state, and it is largely absent in cells growing rapidly in rich medium. Second, deleting *cpxR* made cells more permissive than wild type, so the restriction came from the pathway’s own output and not from the activating alleles used to reveal it. Gp1.5 accordingly behaves not as an anti-defense protein but as a modulator of host adaptation.

Gp1.5 associated with CpxA in two orthogonal assays, and the association tracked function in both directions: variants with reduced cellular activity showed diminished CpxA co-recovery and impaired infection, whereas activating CpxA variants recovered less wild-type Gp1.5. These reciprocal correlations identify CpxA as the likely site of Gp1.5 action. The dimeric sensor architecture of CpxA, together with the clustering of activating substitutions near a regulatory interface^35^, offers a structural context for a small protein acting at this point. Interpreting the consequence requires care about what the reporter measures. CpxA is a bifunctional kinase and phosphatase, and CpxR can be phosphorylated independently of CpxA, so deleting *cpxA* removes both activities while leaving CpxR responsive to alternative inputs^32^. This explains why substantial *cpxP* output persisted in *cpxA*-deleted cells but not in *cpxR*-deleted cells, and why loss of the sensor did not phenocopy loss of the response regulator. The reporter thus tracks net CpxR-dependent transcription. Read this way, the two apparently opposing effects of Gp1.5 on Cpx signaling can be reconciled: expressed alone, Gp1.5 perturbs the envelope enough to elicit compensatory Cpx signaling, whereas during infection its engagement of CpxA holds net CpxR output below the level reached without *gp1.5*.

Cpx accounts for part, but not all, of what Gp1.5 contributes. Gp1.5 remained toxic in cells lacking CpxA or CpxR, and deleting *cpxR* gave only partial and assay-dependent rescue: it narrowed the lysis difference between wild-type T7 and T7Δ*gp1.5*, and abolished the relative plaque defects of the I9E and DDD-AAA phages, yet did not uniformly restore their lysis kinetics. Because plaque diameter integrates repeated infection cycles and spatial spread whereas optical density reports population-level lysis, the two assays need not be equally sensitive to CpxR-dependent restriction. The residual phenotypes instead point to Cpx-independent effects of Gp1.5 on host physiology, and the transcriptional data describe their scope. Psp induction was Cpx independent. Within 30 min of induction, before growth inhibition was detectable, Gp1.5 had altered genes for protein quality control and transport; later changes extended to metabolism and the flagellar program. Gp1.5 therefore engages CpxA and limits Cpx-mediated adaptation during infection while remodeling envelope stress physiology more broadly, and this dual activity provides a plausible basis both for toxicity that survives loss of the Cpx pathway and for infection defects that survive loss of *cpxR* (**Fig. 6**).

Bacteria in environmental and host-associated habitats rarely occupy uniformly growth-optimal states. They routinely encounter nutrient, pH and osmotic stresses, many of which perturb envelope homeostasis or proteostasis and recruit Cpx-mediated adaptation. The phenotype captured in M9 glycerol is one experimentally defined instance of a general situation: a host can remain viable and fully accessible to infection yet be physiologically less permissive for viral production. That such states recur provides a functional rationale for retaining *gp1.5* in the compact T7 genome, where even a gene of fewer than 30 codons must confer a fitness benefit to be maintained. Seen in this light, Gp1.5 belongs to a set of T7 proteins that act on host physiology rather than on host defense. The early protein Gp0.4 inhibits FtsZ assembly and host division^27^, the middle-gene product Gp5.7 controls RpoS-associated transcription in stationary-phase cells^8^, and the late portal protein Gp8 counteracts stringent-response-mediated restriction^9^. These proteins engage different regulatory nodes at different stages of infection, yet follow one logic: each removes a physiological constraint on phage development. T7 therefore appears to distribute host-remodeling functions across its temporal expression program, broadening the range of cellular states in which a burst can be completed.

Features of this relationship may extend beyond T7 and *E. coli*. Gp1.5 homologs retain the hydrophobic N terminus and the acidic motif implicated by our mutagenesis, and substitutions found among them remained active when introduced into the T7 protein. The CpxA region highlighted by the structural models is likewise conserved. Cognate CpxA proteins and their corresponding Gp1.5 homologs therefore offer a direct test of whether the coupling is maintained across phage-host pairs. More generally, distinguishing replication-niche barriers from dedicated immune gates^36^ complements receptor-focused approaches to phage therapy and phage engineering, since effective infection requires not only adsorption and genome entry but a host state able to support development^37^. The same distinction suggests why such factors are easy to miss: Gp1.5 has no detectable growth-inhibitory activity in rich medium, so phage proteins whose targets matter only in constrained host states will appear dispensable in any survey conducted under growth-optimal conditions.

## Limitations of the study

The biochemical consequence of the Gp1.5-CpxA association remains unresolved. The Gp1.5 substitutions tested here were identified through phenotype rather than designed to disrupt a mapped contact surface, and AlphaFold 3 models of the complex gave low interface scores, so reduced co-recovery cannot assign interface residues or distinguish loss of binding from broader effects on protein activity or stability. The *cpxP* reporter is similarly uninformative about the step involved, because it tracks net CpxR-dependent transcription; resolving whether Gp1.5 influences CpxA kinase activity, phosphatase activity or conformational coupling will require direct phospho-state and biochemical measurements. Transcriptional profiling was performed during ectopic Gp1.5 expression and therefore does not establish which responses recur, or contribute causally, during infection; infection-resolved measurements will be needed to define those contributions. Finally, the conditional phenotypes were defined in *E. coli* MG1655 using one rich and one nutrient-limited medium. Many of the physiological states that activate Cpx in host-associated environments were not examined, leaving open whether Cpx-mediated restriction shapes phage infection in pathogenic strains and under infection-relevant conditions.

## ACKNOWLEDGEMENTS

This work was supported by a Carlsberg Foundation Semper Ardens Accelerate grant (CF24-1843) and a Danmarks Frie Forskningsfond grant (2032-00030B) to Y.E.Z., and by the Chinese Scholarship Council program (No. 202206870009) to Y.Y.L.

## AUTHOR CONTRIBUTIONS

Y.E.Z. conceived, designed and supervised the study and acquired funding. Y.Y.L. performed the experiments. K.G. and Y.E.Z. performed bioinformatic analyses. Y.Y.L., K.G., and Y.E.Z. wrote the manuscript. All authors analyzed the data, revised the manuscript, and approved the final version.

## DECLARATION OF GENERATIVE AI AND AI-ASSISTED TECHNOLOGIES IN THE MANUSCRIPT PREPARATION PROCESS

During the preparation of this work, the authors used OpenAI ChatGPT to assist with language editing and organization of the manuscript and Biomni (Phylo; analysis tooling package phylo-biomni-tool v0.1.7) to assist with the implementation and documentation of the RNA-seq analysis workflow. All AI-assisted outputs, analysis code, statistical results, figures, references, and scientific interpretations were independently reviewed, verified, and edited by the authors. The authors take full responsibility for the content of the published article.

## EXPERIMENTAL MODEL AND SUBJECT DETAILS

For cloning, *Escherichia coli DH5*α (Stratagene) or *iVEC3* was used as indicated; *E. coli* K-12 MG1655 and derived strains were used for physiological and infection experiments (Table S1). Cloning cultures were grown in nutrient broth or LB with the appropriate antibiotics. MG1655-derived strains were cultivated in LB or M9 minimal medium (1× M9 salts, pH 7.4, 1 mM MgSO_4_, 0.1 mM CaCl_2_, and thiamine) supplemented with 0.2% glucose (M9Glc) or 0.4% glycerol (M9Gly), as indicated, at 37°C with shaking at 160 rpm.

## METHOD DETAILS

### Strain construction

All strains and oligonucleotides used in this study are listed in **Tables S1** and **S2**, respectively. All chromosomal in situ *cpxA* mutations were generated using the I-SceI-based λ-Red recombineering method^38^.

#### Reconstruction of the cpxA^R93S^ suppressor mutation

The pWRG99 plasmid was transformed into wt *E. coli* MG1655 (*YZ142*) creating MG1655 pWRG99. The SceI site of the pWRG100 vector was PCR amplified using the primers pYZ1050/1051. The PCR product was then electroporated into MG1655 pWRG99 creating MG1655 pWRG99 *cpxA^R93: cam-I-SceI^* (YZ1719). Primers pYZ1040/1041 were used to amplify the *cpxA*R93S region from suppressor strain (YZ1346). Then, the *cpxA^R93S^* fragment was used to introduce the R93S mutation into the *YZ1719*, generating the R93S mutant strain (*YZ1717*). The R93S mutation was confirmed by sequencing with pYZ1040/1041.

#### Construction of additional activating cpxA mutants

To construct *cpxA^E91K^*, the oligo pYZ1142 was used to introduce E91K into the *YZ1719*, generating the E91K mutant strain (*YZ17*28). To construct *cpxA^A^*^187^*^E^* and *cpxA^R^*^191^*^L^*, primers pYZ1488/1489 were used to amplify the SceI site from the pWRG100 vector. The PCR product was then electroporated into MG1655 pWRG99 creating MG1655 pWRG99 *ΔcpxA: cam-I-SceI* (YZ2021). Primer pairs pYZ1496/1497 and pYZ1498/1499 were used to generate A187E and R191L by overlap PCR with primers pYZ1040/1041. Then, the *cpxA^A^*^187^*^E^* and *cpxA^R^*^191^*^L^* fragments were used to introduce the A187E and R191L mutations into the YZ2021, generating the A187E and R191L mutant strains (*YZ2036* and *YZ2032*). The E91K, A187E, and R191L mutations were confirmed by sequencing with pYZ1040/1041.

#### Construction of cpxR^D51A^

The pWRG99 plasmid was transformed into wt *E. coli* MG1655 (*YZ142*) and MG1655 *cpxA^R93S^*. The SceI site of the pWRG100 vector was PCR amplified using the primers pYZ1517/1518. The PCR product was then electroporated into the two strains creating MG1655 pWRG99 *cpxR^D51: cam-I-SceI^* (YZ2022) and MG1655 pWRG99 *cpxA^R93S^ cpxR^D51: cam-IScel^* (*YZ2027*). Then, the oligo pYZ1519 was electroporated into *YZ2022* and *YZ2027* to introduce *cpxR^D51A^*, generating the D51A mutant strain (*YZ2030*, *YZ2031*).

#### Curing of pWRG99 plasmid in E. coli

Essentially the same as in Zhang et al^39^. Briefly, to cure the pWRG99 plasmid, cells harboring pWRG99 were incubated at 42 °C overnight (approximately 18 h). Loss of the plasmid was confirmed by streaking cells onto LB agar plates supplemented with 100 µg mL⁻¹ ampicillin; colonies that failed to grow were considered plasmid-free.

#### P1 phage transduction

Essentially the same as in Zhang et al^39^. Briefly, the *E. coli* MG1655 *ΔcpxA:kan*, *ΔcpxR:kan*, *ΔcpxP:kan* and *ΔcpxRΔcpxA:kan* strains were constructed via P1 phage transduction. Donor strains used for P1 lysate preparation were obtained from the Keio collection^40^, which carries an in-frame gene replacement marked by a kanamycin resistance cassette. P1 lysates were prepared from the respective donor strains and used to infect wt *E. coli* MG1655 (*YZ142*). Kanamycin-resistant transductants were selected and verified by diagnostic PCR.

To generate the double-deletion strain *E. coli* MG1655 *ΔcpxRΔcpxA:kan*, the kanamycin resistance cassette in MG1655 Δ*cpxR:kan* was first excised using the temperature-sensitive plasmid pCP20, which encodes FLP recombinase^41^. Loss of the kanamycin marker was confirmed prior to the second transduction. Subsequently, a P1 lysate prepared from the Δ*cpxA:kan* donor strain was used to transduce the Δ*cpxR* recipient strain. Kanamycin-resistant transductants were selected and confirmed by diagnostic PCR.

### Plasmid construction

#### Construction of pBAD33-gp1.5 mutant plasmids

To construct the Gp1.5 mutants on plasmid pBAD33, quick-change mutagenesis was carried out using pBAD33-*gp1.5*(wt) as template and the primers pYZ1238 to1279, pYZ954/955, pYZ1217/1218 and pYZ1219/1220. To construct pBAD33-*gp1.5*(I9E)-flag, pBAD33-*gp1.5*(L17R)-flag and pBAD33-*gp1.5*(DDD-AAA)-flag, quick-change mutagenesis was carried out using pBAD33-*gp1.5*(wt)-flag as template and the primers pYZ954/955, pYZ1217/1218 and pYZ1219/1220. All plasmids were transformed into *E. coli DH5*α (see **Table S1**), purified using a commercial miniprep kit (NEB-T1110L), and confirmed by sequencing with primers pYZ404 and pYZ405 (Eurofins Genomics).

#### Construction of B2H plasmids with an arabinose-inducible promoter

Based on the previously defined bacterial two-hybrid (B2H) method^42^, we integrated the *araCBAD* operon into pKT25, pKNT25, pUT18C and pUT18 to obtain pBADT25C, pBADT25n, pBADT18C and pBADT18n, respectively. First, we amplified linear versions of pKT25, pKNT25, pUT18C and pUT18 by adding an extra 20-nt extensions that harbor the same homologous region as the pBAD33 plasmid with primers pYZ1158/1159. Next, we amplified linear *araCBAD* fragment using the pBAD33 plasmid as a template with primers pYZ1160/1161. The resulting fragment, which contains the arabinose BAD promoter and *araC* regulator, was ligated with the linear pKT25, pKNT25, pUT18C and pUT18 through the 20-nt homologous extensions using the iVEC cloning method^43^. All plasmids were confirmed by colony PCR and sequencing with primers pYZ404/1162/1163, pYZ471 for pBADT25C and pYZ588 for pBADT25n, pBADT18C and pBADT18n (Eurofins Genomics).

*Construction of cpxA on pBADT25C, pBADT25n, pBADT18C and pBADT18n plasmids* To construct pBADT25C-*cpxA*, pBADT25N-*cpxA*, pBADT18C-*cpxA*, and pBADT18N-*cpxA*, standard molecular cloning procedures were performed. The *cpxA* coding sequence was amplified from *E. coli* MG1655 wt (*YZ142*) genomic DNA using primers pYZ1073 and pYZ1074. The PCR product and the pBADT25C, pBADT25N, pBADT18C, and pBADT18N vectors were digested with XbaI and XmaI, and ligated using T4 DNA ligase to generate the respective recombinant plasmids. All constructs were transformed into *E. coli DH5*α (see **Table S1**) and plasmid DNA was purified using a commercial miniprep kit (NEB T1110L). Correct constructs were confirmed by Sanger sequencing using primers pYZ470-472, pYZ588, pYZ869, or pYZ1159 (Eurofins Genomics).

#### Construction of gp1.5 on pUT18 and pKNT25 plasmids

To construct pUT18-*gp1.5* and pKNT25-*gp1.5*, standard molecular cloning procedures were performed. The *gp1.5* coding sequence was amplified from T7 phage genomic DNA using primers pYZ1075 and pYZ1076. The PCR product and the pUT18 and pKNT25 vectors were digested with XbaI and XmaI, and ligated using T4 DNA ligase to generate the respective recombinant plasmids. All constructs were transformed into *E. coli DH5*α (see **Table S1**) and plasmid DNA was purified using a commercial miniprep kit (NEB T1110L). Correct constructs were confirmed by Sanger sequencing using primers pYZ870 (Eurofins Genomics).

#### pCA24N-cpxA mutants construction

To construct the plasmid pCA24N-*cpxA*(R93S), pCA24N-*cpxA*(A187E) and pCA24N-*cpxA*(R191L), quick-change mutagenesis was carried out using pCA24N-*cpxA*(wt) as template and the primers pYZ1528/1529, pYZ1496/1497 and pYZ1498/1499. All plasmids were transformed into *E. coli DH5*α (see **Table S1**), purified using a commercial miniprep kit (NEB-T1110L), and confirmed by sequencing with primers pYZ34 and pYZ35 (Eurofins Genomics).

#### Construction of pGEN-luxCDABE-cpxPp and pGEN-luxCDABE-pspAp

To construct pGEN-*luxCDABE*-cpxPp and pGEN-*luxCDABE*-pspAp, the *cpxP* and *pspA* promoter regions were amplified from wt *E. coli* cells with primers p*YZ1226*/1227 and pYZ1505/1506. pGEN-*luxCDABE* plasmid was cut open by restriction enzyme *EcoRI* and purified from 1% agarose gel. Linear promoter fragment and plasmid were transformed into *iVEC3* competent cells to permit recombination^43^. All plasmids were confirmed by colony PCR and sequencing with primers pYZ1228/1229 (Eurofins Genomics).

### Toxicity test of T7 genes on pBAD vector

pBAD vectors containing T7 genes or their mutants were individually transformed into chemically competent *E. coli* MG1655 cells. Transformants were plated on LB agar supplemented with chloramphenicol (25 µg mL⁻¹), and a single colony from each transformant was inoculated into 1 mL LB broth and cultured overnight at 37 °C with shaking at 160 rpm. Cells from each culture were pelleted, washed twice with phosphate-buffered saline (PBS), and normalized to an OD□□□_nm_ of 5. Serial tenfold dilutions (10□-10¹ colony-forming units (CFU) mL⁻¹) were prepared in 96-well plates by mixing 20 µL of bacterial suspension with 180 µL PBS per well. From each dilution, 5 µL was spotted onto pre-dried LB plates containing chloramphenicol and either 0.2% glucose or 0.2% arabinose, or M9 plates containing chloramphenicol and either 0.2% glucose or 0.4% glycerol plus 0.2% arabinose. Plates were incubated at 37 °C or 30 °C and photographed every 24 h to monitor colony growth and induction-dependent phenotypic changes.

### Bacterial two-hybrid assay

To test the interaction between CpxA and Gp1.5, *E. coli BTH101* cells were co-transformed with *cpxA* on pBADT25C, pBADT25N, pBADT18C, or pBADT18N vectors, and *gp1.5* on pKT25, pKNT25, pUT18C, or pUT18 vectors. Transformants were selected on LB agar plates supplemented with 0.2% glucose, 25 µg mL⁻¹ kanamycin, and 100 µg mL⁻¹ ampicillin, and incubated at 37 °C. Overnight cultures were grown at 37 °C with shaking at 160 rpm. The following day, cells were washed twice with PBS and resuspended in PBS to an OD□□□_nm_ of 5. A 5 µL aliquot of the normalized cell suspension was then spotted onto LB agar plates containing 0.2% arabinose, 25 µg mL⁻¹ kanamycin, 100 µg mL⁻¹ ampicillin, and 40 µg mL⁻¹ X-gal. Plates were incubated at 30 °C overnight.

### Affinity co-purification and Western blot

Overnight cultures were grown in LB medium supplemented with 25 µg mL⁻¹ chloramphenicol and 30 µg mL⁻¹ ampicillin at 37 °C with shaking at 160 rpm. The following day, cultures were back-diluted 1:50 into 0.5-1 L of fresh LB medium containing the appropriate antibiotics and grown at 37 °C with shaking at 160 rpm to an OD□□□_nm_ of 0.4-0.7. Protein expression was induced by the addition of isopropyl β-D-1-thiogalactopyranoside (IPTG) to a final concentration of 0.1 mM and arabinose to 0.2% (w/v), followed by incubation overnight at 24 °C with shaking. Cells were harvested by centrifugation (5,000 rpm, 10 min, 4 °C), washed with 45 mL cold PBS, and pelleted again (4,000 rpm, 20 min, 4 °C). The resulting pellets were resuspended in 40 mL cold lysis buffer (50 mM Tris-HCl, pH 8.0; 150 mM NaCl; 2 mM dithiothreitol (DTT); 10 mM imidazole; 0.1% Triton X-100) supplemented with ½ tablet of Pierce™ Protease Inhibitor Mini (Thermo Scientific, A32955). Cells were lysed by sonication on ice for 24 min at 20% amplitude, and lysates were cleared by centrifugation (14,000 rpm, 45 min, 4 °C). Cleared lysates were incubated with 0.5-1 mL nickel-nitrilotriacetic acid (Ni-NTA) agarose resin (Qiagen) overnight at 4 °C with gentle inversion. The following day, the resin was collected by centrifugation (1,000 rpm, 2 min) and washed with 30 mL lysis buffer (1 h, 4 °C), followed by 30 mL wash buffer (same composition as lysis buffer, except with 20 mM imidazole). The resin was transferred to a Bio-Rad gravity-flow column, and bound proteins were eluted with 700 µL elution buffer (50 mM Tris-HCl, pH 8.0; 150 mM NaCl; 2 mM dithiothreitol (DTT); 500 mM imidazole; 0.1% Triton X-100). Samples were centrifuged (1,000 rpm, 2 min), and 35 µL of supernatant was mixed with 11.6 µL 4× SDS-Loading buffer, boiled at 95 °C for 15 min, and 12 µL of each sample was loaded onto a 12% sodium dodecyl sulfate-polyacrylamide gel electrophoresis (SDS-PAGE) gel. Following electrophoresis, proteins were transferred to a polyvinylidene difluoride (PVDF) membrane by wet transfer (300 mA, 1 h, 4 °C) using transfer buffer containing 20% methanol, 0.2 M glycine, and 25 mM Tris (pH 8.3). The membrane was blocked overnight at 4 °C in Tris-buffered saline with Tween 20 (TBST) supplemented with 5% (w/v) milk powder. The membrane was then incubated with anti-FLAG or anti-6×His primary antibody diluted in TBST + 5% (w/v) milk for 1 h at 4 °C, followed by three washes in TBST (10 min each). Subsequently, the membrane was incubated with anti-mouse or anti-rabbit secondary antibody in TBST + 5% (w/v) milk for 1 h at 4 °C. After three additional washes in TBST, the membrane was developed using Pierce® enhanced chemiluminescence (ECL) Western Blotting Substrate (Thermo Scientific, #32209) and imaged using an ImageQuant LAS4000 system.

### Multiple sequence analysis of Gp1.5 and CpxA homologs

Protein homologs of Gp1.5 and CpxA were identified by BLASTP searches against NCBI protein databases. For Gp1.5, hits with >70% query coverage and E-values < 1 × 10□¹□ were retained. For CpxA, the *E. coli* CpxA protein sequence was used as the query against the NCBI ClusteredNR database, and the top 100 homologous sequences were retained. Multiple sequence alignments of both Gp1.5 and CpxA homologs were generated in Jalview using Clustal Omega with default parameters. Alignments were manually inspected, and sequence conservation of the N-terminal hydrophobic region and acidic C-terminal motif of Gp1.5, as well as the CpxA region highlighted by the structural models, was visualized using Jalview sequence logos. A cropped view of the CpxA alignment surrounding this region is shown in Figure S3D. The complete alignment of all 100 CpxA sequences was exported directly from Jalview as a PDF and is provided as Supplementary File 1.

### Luminescence reporter assays in *E. coli*

Strains carrying pGEN-*luxCDABE*-cpxPp or pGEN-*luxCDABE*-pspAp were grown overnight in LB, washed twice with PBS, and inoculated into prewarmed M9Gly at an OD_600nm_ of 0.1. Cultures were grown for 4 h before arabinose was added to 0.2% (w/v) to induce *gp1.5*, followed by a further 3 h incubation. OD_600nm_ and luminescence were measured at 2 h, 4 h (immediately before induction), 4.5 h, 5 h, 6 h, and 7 h. For luminescence measurements, 150 µL culture was transferred to a white flat-bottom 96-well plate and read using a BioTek microplate reader. Reporter values are presented as raw luminescence or normalized to the corresponding OD_600nm_ where indicated in the figures.

### Phage stock preparation

Phages were propagated using MG1655 as the host. An overnight culture of MG1655 was diluted into 50 mL LB and incubated at 37 °C with shaking at 160 rpm until reaching an OD□□□_nm_ of ∼0.4. Phage stock (100 µL; ∼10□ plaque-forming units (PFU)) was then added, and the culture was incubated at 37 °C for 15 min to allow phage attachment. The culture was subsequently incubated at 37 °C with shaking until extensive lysis was observed (approximately 2 h for T7). Then, 5 mL of chloroform was added to each lysate, followed by vortex and incubation for 5 min at room temperature. The samples were centrifuged at 5,000 rpm for 5 min, and the supernatant was collected and filtered through a 0.22 µm filter to remove residual bacteria. To concentrate the phages and exchange the buffer, a 5× polyethylene glycol (PEG) solution (5 M NaCl, 20% [w/v] PEG 8000) was added to the lysate, followed by incubation overnight at 4 °C. The precipitated phages were pelleted by centrifugation (1 h, 4 °C, 19,000 × g), resuspended in 2 mL phage buffer (150 mM NaCl, 40 mM Tris, 10 mM MgSO₄), and the PFU was determined via plaque assay. Phage stocks were stored at 4 °C.

### Construction of T7 mutants *Δgp1.5: trxA*

The *trxA* gene was PCR-amplified from genomic DNA of *E. coli* MG1655 using primers pYZ1203 and pYZ1204, each containing 40 bp extensions homologous to sequences flanking the *gp1.5* locus in the T7 phage genome. Amplification was performed using Q5 High-Fidelity DNA Polymerase (New England Biolabs) with an annealing temperature of 57 °C. The purified PCR product was introduced into *E. coli* MG1655 cells by electroporation during co-infection with T7 phage. Immediately following electroporation, LB medium was added, and the culture was incubated at 37 °C with shaking at 160 rpm until lysis was observed (approximately 1.5 h). Phage lysates were harvested by chloroform treatment and clarified by centrifugation (5 min, 5,000 rpm). An *E. coli* MG1655 Δ*trxA* strain was used to select for T7 Δ*gp1.5: trxA* recombinant phages.

### Construction of T7 *gp1.5* point-mutant and complemented phages

Construction of the T7 *gp1.5* point-mutant and complemented phages was performed in two steps using homologous recombination during phage infection.

#### Step 1. Construction of the T7 Δgp1-gp1.6:trxA intermediate phage

The *trxA* gene was PCR-amplified from genomic DNA of *E. coli* MG1655 using primers pYZ1532 and pYZ1204, each containing 40-bp homologous extensions corresponding to sequences flanking the *gp1-gp1.6* region of the T7 genome. PCR amplification was performed using Q5 High-Fidelity DNA Polymerase (New England Biolabs) with an annealing temperature of 57 °C. The purified PCR product was introduced into BL21(DE3) cells by electroporation during co-infection with wt T7 phage. Immediately after electroporation, LB medium was added, and the culture was incubated at 37 °C with shaking (160 rpm) until complete lysis was observed (approximately 1.5 h). Phage lysates were treated with chloroform and clarified by centrifugation (5 min, 5,000 rpm). Recombinant T7 Δ*gp1-gp1.6:trxA* phages were selected on a BL21(DE3) Δ*trxA* strain.

#### Step 2. Construction of gp1.5 point-mutant and complemented phages

A DNA fragment spanning *gp1-gp1.7*, including 240 bp upstream and 350 bp downstream homologous regions, was PCR-amplified from the T7 genome using primers pYZ1533 and pYZ1516. Point mutations encoding *gp1.5^DDD-AAA^, gp1.5^I9E^* and *gp1.5^L17R^* were introduced by overlap extension PCR using primer pairs pYZ954/pYZ955, pYZ1217/pYZ1218, and pYZ1219/pYZ1220, respectively. The complemented phage was generated by the same two-step homologous-recombination procedure, using the wild-type *gp1.5* allele in place of a point-mutant allele. The full-length *gp1*-*gp1.7* fragments were subsequently amplified using primers pYZ1533 and pYZ1516. PCR amplification was performed using Q5 High-Fidelity DNA Polymerase (New England Biolabs) with an annealing temperature of 57 °C. The purified PCR products were introduced into *BL21(DE3)* Δ*trxA* cells by electroporation during co-infection with T7 Δ*gp1-gp1.6:trxA* phages. Following electroporation, LB medium and 100 μL of an overnight *E. coli* MG1655 culture were added to amplify the recombinant phages, and cultures were incubated at 37 °C with shaking (160 rpm) until lysis occurred (approximately 3 h). Phage lysates were harvested by chloroform treatment and clarified by centrifugation (5 min, 5,000 rpm). Recombinant phages carrying the indicated *gp1.5* alleles were selected on *E. coli* MG1655. Individual plaques were purified through two successive rounds of plaque purification and verified by Sanger sequencing using primers pYZ1533, pYZ1535, pYZ1536, and pYZ1516.

### Plaque assay

The indicated strains were grown to stationary phase overnight in LB at 37 °C with shaking at 160 rpm. The following day, 200 µL of each culture was mixed with 100 µL phage at an MOI of 0.1 and incubated at 37 °C for 15 min to allow adsorption. The mixtures were combined with 3 mL molten 0.7% LB or M9Gly top agar maintained at 50 °C and immediately poured onto prewarmed 1% LB or M9Gly agar plates. Plates were incubated overnight at 37 °C, photographed and used to measure plaque diameters.

### T7 infection and lysis kinetics

The indicated *E. coli* MG1655 strains were grown overnight in LB medium at 37 °C with shaking at 160 rpm. The following day, stationary-phase cultures were washed twice with 1× phosphate-buffered saline (PBS) and adjusted to an OD_600nm_ of 0.4 in LB or prewarmed M9Gly, as indicated. Unless stated otherwise, liquid-culture infection assays used cells transferred to M9Gly. For infection assays, 500 µL aliquots of each normalized culture were infected with the indicated T7 phage at an MOI of 0.1. Immediately after phage addition, 150 µL of each infected culture was transferred to a flat-bottom 96-well plate (Greiner). Optical density was monitored at 37 °C using a BioTek plate reader. For each OD_600nm_ curve, the half-maximal lysis threshold was defined as the midpoint between the starting and final plateau OD_600nm_ values. A horizontal line was drawn at this midpoint, and the time at which it intersected the OD_600nm_ curve was recorded as the time to half-maximal lysis.

### Luminescence signal assay for T7 phage infection

Wt MG1655 or MG1655 Δ*cpxR* carrying pGEN-*luxCDABE*-cpxPp was grown overnight in LB at 37 °C with shaking, washed twice with PBS, and resuspended in prewarmed M9Gly to an OD_600nm_ of 0.4. Cultures were infected with the indicated T7 phages at an MOI of 10 and incubated at 37 °C with shaking for 1 h. OD_600nm_ and luminescence were measured immediately after phage addition (0 min) and at 15, 30, 45, and 60 min. For luminescence measurements, 150 µL culture was transferred to a white flat-bottom 96-well plate and read using a BioTek microplate reader. Reporter activity was normalized to the corresponding OD_600nm_.

### Sample preparation for RNA-sequencing

Three independent cultures of *E. coli* MG1655 carrying pBAD33 empty vector or pBAD33-*gp1.5* were grown overnight in LB medium, washed twice with PBS, and inoculated into prewarmed M9Gly medium at an OD_600nm_ of 0.1. Cultures were grown for 4 h, after which arabinose was added to 0.2% (w/v) to induce *gp1.5* expression. Samples were collected approximately 1 min before induction (t0) and at 0.5, 2, 3, and 4 h after induction (t1-t4), immediately snap-frozen in liquid nitrogen, and stored at −80 °C. OD_600nm_ was monitored throughout the time course.

Total RNA was purified with the RNeasy Mini Kit (Qiagen; 74104), and ribosomal RNA was depleted using the Ribo-Zero Plus rRNA Depletion Kit (Illumina; 20040892). First- and second-strand cDNA synthesis was performed with the Illumina cDNA Synthesis Kit (20040895). RNA Index Anchors (Illumina; 20040899) were ligated to double-stranded cDNA for dual indexing. Libraries were sequenced by GENEWIZ (Azenta Life Sciences) on an Illumina NovaSeq 6000 platform in paired-end 150-bp mode, yielding a median of 10.36 million read pairs per sample before trimming.

#### Bioinformatic analysis

Paired-end RNA-seq reads were processed using the versioned workflow described below. Adapter trimming and quality filtering of paired-end reads were performed with fastp v1.4.0 using the recorded default paired-end settings. Automatic poly-G trimming was applied by fastp for the two-color Illumina reads, whereas poly-X trimming was not enabled. Read pairs were aligned in end-to-end mode with Bowtie 2 v2.5.4 to a combined reference comprising the *Escherichia coli* K-12 MG1655 chromosome (NC_000913.3, equivalent to U00096.3; RefSeq GCF_000005845.2) and the 5,490-bp pBAD33-T7*gp1.5* plasmid. Default paired-end fragment-length settings were used (0-500 bp). Alignments were sorted and indexed with SAMtools v1.22.1. Gene-level fragment counts were generated with featureCounts v2.1.1 using paired-end, unstranded counting and the options -p --countReadPairs -B -C -Q 10 -s 0 -t gene -g Name. Library strandedness was assessed in a representative library by comparing fragment-assignment rates under unstranded, forward-stranded, and reverse-stranded counting modes (93.5%, 46.8%, and 46.0%, respectively), supporting the use of unstranded counting. Plasmid features, rRNA and tRNA genes, verified insertion-sequence loci, and the chromosomal and plasmid *araC* copies were excluded from host-gene modeling; plasmid *gene1.5* counts were reported separately.

One sample, EV4-t4, was excluded before modeling because its global expression profile clustered more strongly with *gp1.5* t4 samples and it contained abundant *gp1.5* reads, consistent with a sample swap; the sample was retained in raw-count and quality-control outputs. The remaining 29 samples were analyzed in R v4.4.2 using edgeR v4.4.0, limma v3.62.1, and variancePartition v1.36.3. Low-abundance genes were removed with filterByExpr, leaving 4,060 host genes, followed by trimmed mean of M values (TMM) normalization. Repeated measurements from each culture were modeled using voomWithDreamWeights and dream with a condition-by-time group as a fixed effect and culture identity as a random intercept, Satterthwaite degrees of freedom, and empirical-Bayes moderation. Primary contrasts quantified the Gp1.5-specific change from t0 at each post-induction time point: (Gp1.5 tX − Gp1.5 t0) − (EV tX − EV t0), for X = t1-t4. Secondary contrasts compared each post-induction time point with t0 separately within EV and Gp1.5 cultures to distinguish active decreases from a failure to induce. Direct contrasts also compared Gp1.5 and EV cultures at each time point, including t0 (Gp1.5 tX − EV tX, for X = t0-t4); complete results are provided in Data S1 (DE_direct). The four interaction contrasts were also evaluated jointly in an omnibus test. P values were adjusted by the Benjamini-Hochberg method. Genes with FDR < 0.05 and |log₂ fold change| ≥ 1 were classified as substantial differentially expressed genes. Temporal descriptions in the Results refer to the sampled time points at which these criteria were met; no direct statistical comparisons were performed between post-induction time points.

Classical metric multidimensional scaling was performed on Euclidean distances calculated from the 500 host genes with the highest variance in the normalized log₂ CPM matrix. Heatmaps show row-wise *z* scores calculated from condition-by-time mean normalized log₂ CPM values; biological replicates were averaged before row scaling. Gene Ontology Biological Process overrepresentation analysis used the GO Consortium 5 August 2026 release (*E. coli* UniProt-GAF annotations and go.obo ontology). Positive Biological Process annotations were propagated to all is_a and part_of ancestors; NOT annotations were excluded, alternative identifiers were resolved, and obsolete terms were excluded unless a replacement term was specified. For each of the eight substantial interaction-gene lists (positive and negative effects at t1-t4), a one-sided Fisher exact test was applied to all 2,625 terms represented in the annotated universe of 3,087 genes from the 4,060-gene filtered background. Benjamini-Hochberg correction was performed separately within each list; FDR < 0.05 defined enrichment, and a minimum of two contributing genes was applied only for display.

### AlphaFold 3 structural modeling

The Gp1.5-CpxA complex was modeled at a 1:1 stoichiometry using AlphaFold 3^44^ with five model seeds. Prediction confidence was evaluated using the predicted TM-score (pTM), interface predicted TM-score (ipTM), ranking score, and predicted aligned error (PAE). Across the five models, ipTM values ranged from 0.25 to 0.31, pTM values from 0.55 to 0.57, ranking scores from 0.34 to 0.39, and minimum cross-chain PAE values from approximately 10.6 to 14.1 Å. Because interface confidence was low, the models were used only to nominate candidate contact regions for hypothesis generation and not as evidence of physical interaction. Alternative models containing a CpxA dimer and one or more Gp1.5 molecules were also explored but were not interpreted because of similarly low confidence. Structural models were visualized using PyMOL.

### Other bioinformatic procedures

Protein sequence alignments were generated using Jalview^45^.

## QUANTIFICATION AND STATISTICAL ANALYSIS

The numbers of biological and technical replicates are specified in the corresponding figure legends. Unless otherwise indicated, quantitative data are shown as mean ± standard deviation (SD) with individual values displayed. For experiments analyzed using unpaired two-tailed Student’s *t*-tests, statistical comparisons are indicated by brackets or described in the legend; \**P* < 0.05, \*\**P* < 0.01, \*\*\**P* < 0.001, and \*\*\*\**P* < 0.0001. For reporter time courses, significance symbols denote comparisons between *gp1.5* and EV within the same host background at the indicated time point. Lysis kinetics are summarized as time to half-maximal lysis where indicated.

Plaque-diameter comparisons are interpreted against the controls within the same experimental panel. Absolute diameters from separately performed experiments are not directly compared because incubation and other batch conditions can vary. Optical-density measurements are described as lysis kinetics rather than direct measurements of viable-cell killing.

## DATA AND CODE AVAILABILITY

The RNA-seq data generated in this study have been deposited in the NCBI Sequence Read Archive under BioProject accession PRJNA1538843. Processed RNA-seq data and complete statistical outputs are provided in Data S1. The analysis code is available at GitHub (https://github.com/zhangy830328-debug/gp15-rnaseq-analysis) and has been archived at Zenodo (10.5281/zenodo.23312418).

## Supplementary data files

**Table S1. Bacterial strains used in this study**

**Table S2. Oligonucleotides used in this study**

**Data S1**. RNA-seq data and statistical analyses, related to **Fig. 5 and Fig. S5**. The workbook contains sample metadata and quality-control metrics, raw gene-level fragment counts, gene-exclusion flags, TMM normalization factors, normalized log₂ CPM values, complete interaction, omnibus, within-condition and direct-condition tests, gene1.5 counts, source data for RNA-seq panels, and Gene Ontology results.

**Supplementary File 1. Complete multiple sequence alignment of CpxA homologs, related to Figure S3D.** PDF containing the complete alignment of the top 100 CpxA homologs identified by BLASTP searches against the NCBI ClusteredNR database using *Escherichia coli* CpxA as the query. Sequences were aligned using Clustal Omega with default parameters in Jalview. Figure S3D shows a cropped region of this alignment.

## Supplementary Figures

**Figure S1.**
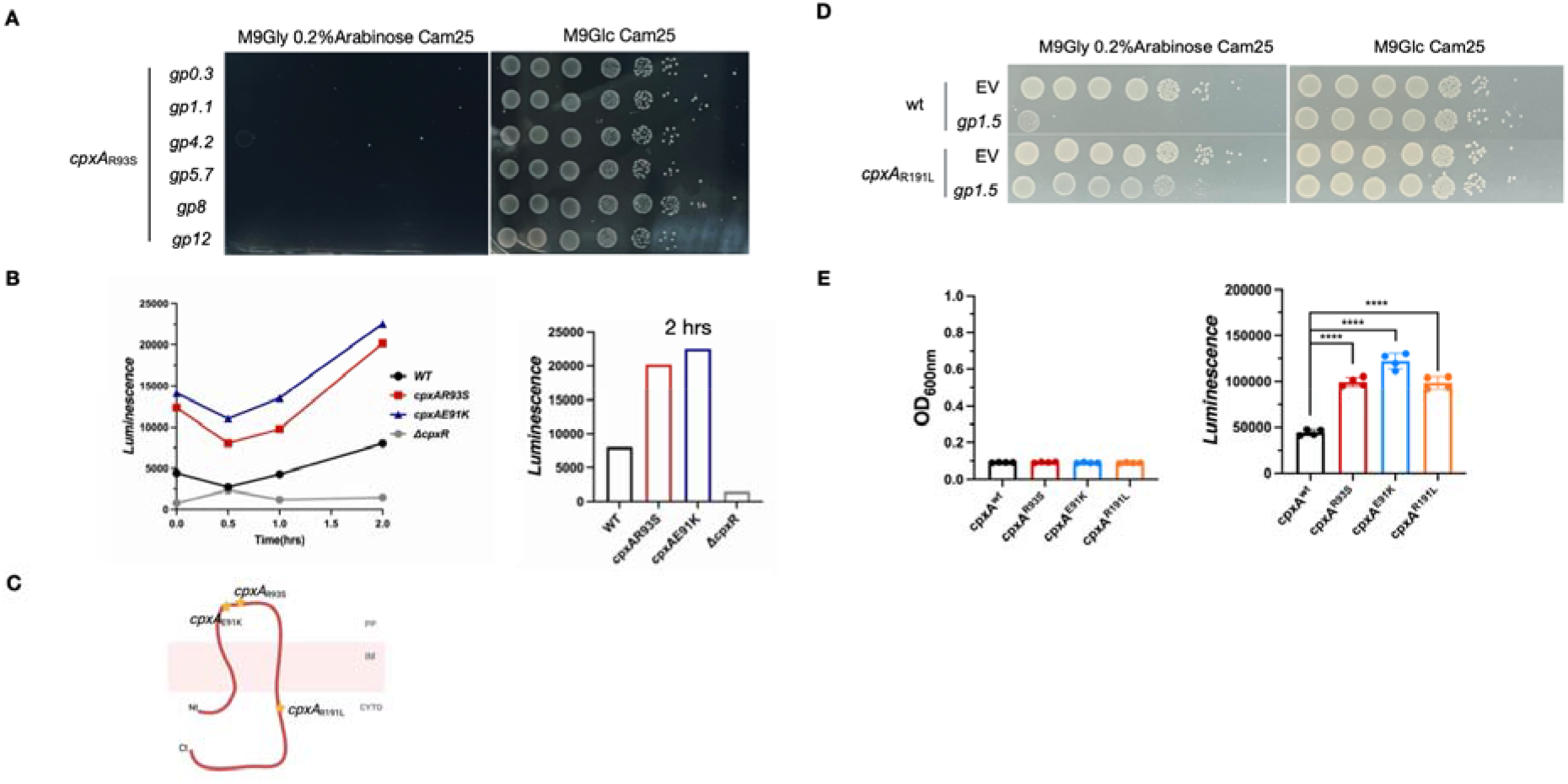
Suppressor specificity and Cpx activation. **A**, Toxicity of T7 Gp0.3, Gp1.1, Gp4.2, Gp5.7, Gp8 and Gp12 in the *cpxA* R93S background under inducing and repressing conditions. **B**, *cpxP* reporter activity after transfer from LB to M9 glycerol in the indicated strains; left, time course; right, 2 h values. One representative of two independent experiments is shown. **C**, Positions of R93S, E91K and R191L in CpxA. **D**, Spotting assay comparing wild-type and R191L cells carrying EV or *gp1.5*. **E**, OD_600nm_ and *cpxP* luminescence at 2 h after transfer to minimal medium. Individual points and mean ± SD are shown; comparisons are with wild type (unpaired two-tailed Student’s *t*-tests; \*\*\*\**P* < 0.0001).

**Figure S2.**
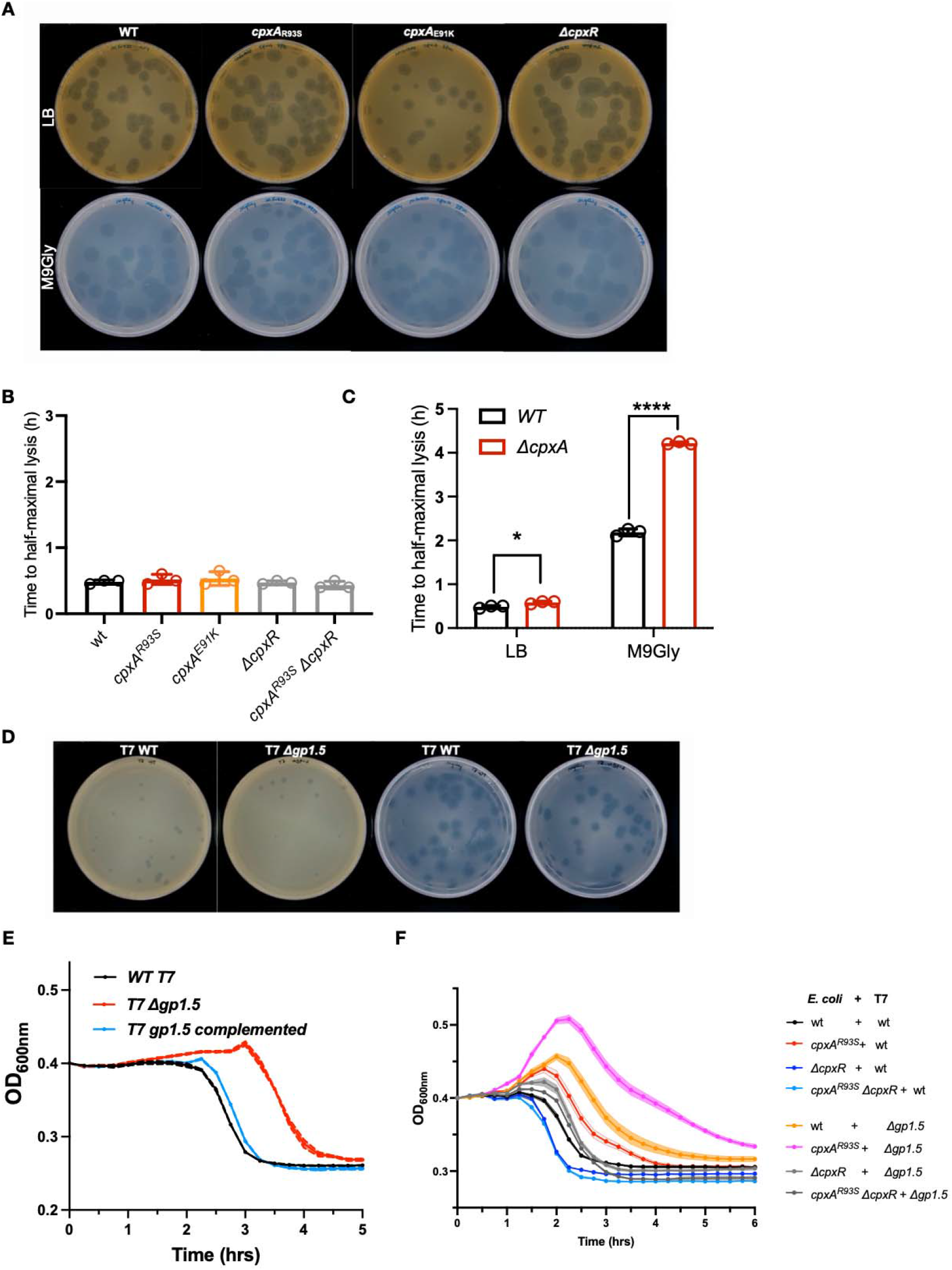
Additional infection comparisons and genetic complementation of *gp1.5*. **A,** Representative plaques formed by wild-type T7 on the indicated Cpx host backgrounds in LB and M9 glycerol. **B,** Time to half-maximal lysis by wild-type T7 in the indicated Cpx host backgrounds in LB. **C,** Time to half-maximal lysis of wild-type and Δ*cpxA* cells infected with wild-type T7 in LB or M9 glycerol. **D,** Representative plaques formed by wild-type T7 and *T7*Δ*gp1.5* on wild-type MG1655 in LB and M9 glycerol. **E,** Lysis kinetics of wild-type T7, *T7*Δ*gp1.5* and the complemented derivative in wild-type MG1655 in M9 glycerol. **F,** Lysis kinetics of wild-type T7 and *T7*Δ*gp1.5* in the indicated Cpx host backgrounds in M9 glycerol. All liquid-culture assays used cells pregrown to stationary phase in LB before transfer to the indicated medium. Data in B and C are shown as mean ± SD with individual values representing independent cultures. Statistical comparisons in C used unpaired two-tailed Student’s *t*-tests (\**P* < 0.05, \*\*\*\**P* < 0.0001). Curves and their shades in E and F show mean ± SD from three independent cultures. Plaque images in A and D are representative of three independent experiments.

**Figure S3.**
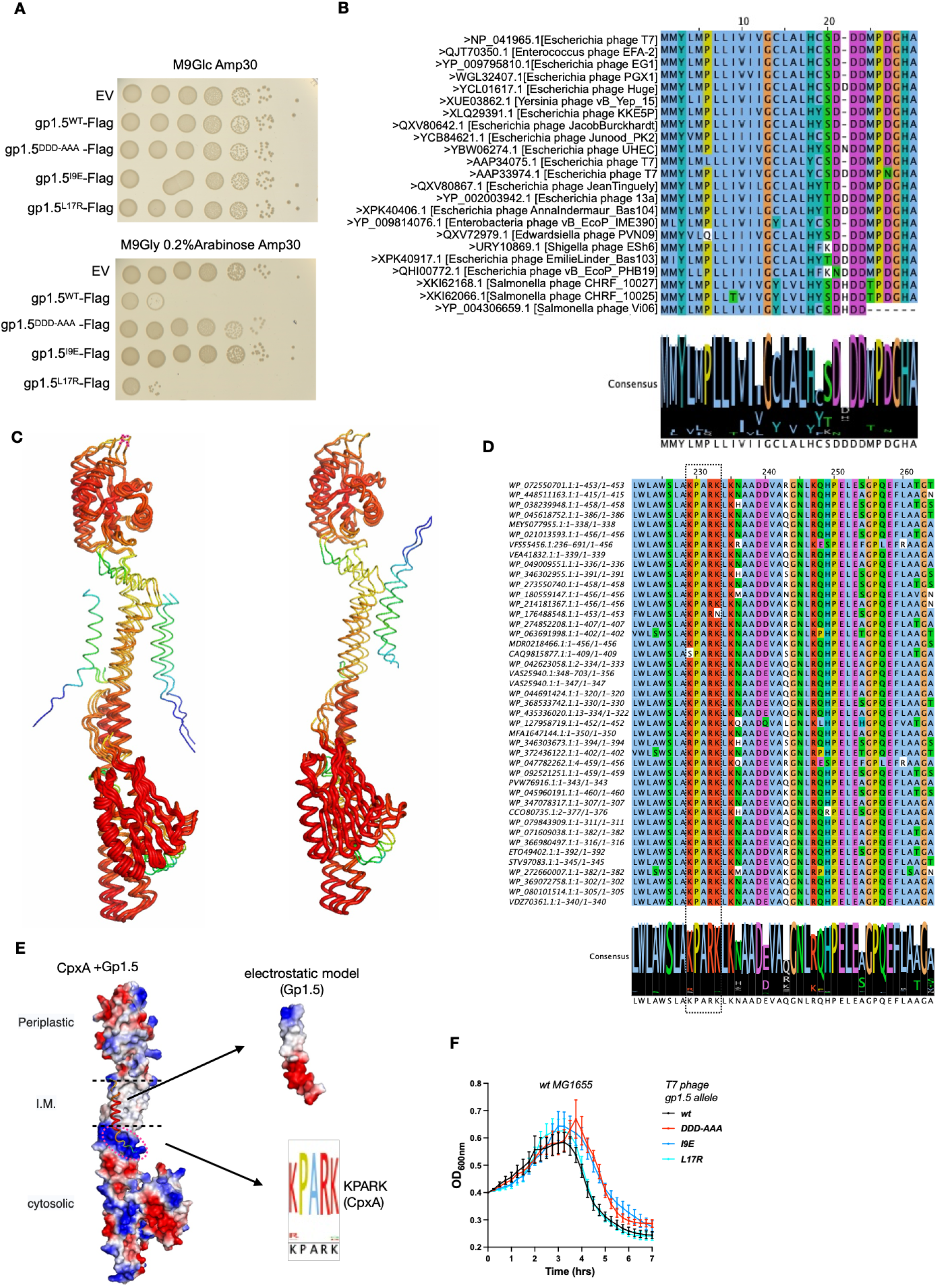
Structural hypotheses, conservation and Gp1.5 activity controls. **A,** Growth phenotypes of C-terminally FLAG-tagged Gp1.5 and the indicated variants under repressing and inducing conditions. **B,** Alignment of Gp1.5 homologs with the original database host annotations and accession numbers. **C,D,** Representative low-confidence 1:1 AlphaFold 3 predictions of a Gp1.5-CpxA complex; D also shows the cropped alignment of CpxA homologs around the region considered in the predictions. The complete alignment of 100 CpxA sequences is provided in Supplementary File 1. Across five seeds, ipTM was 0.25-0.31; the predictions were used for hypothesis generation, not as evidence of a resolved interface. **E,** Additional rendering of the representative complex model, electrostatic surface and conservation near the proposed contact region. **F,** Full lysis curves of wild-type T7 and the DDD-AAA, I9E and L17R *gp1.5* mutant phages in wild-type MG1655. The spotting assay in A is representative of three independent experiments. Curves in F show mean ± SD from three independent cultures.

**Figure S4.**
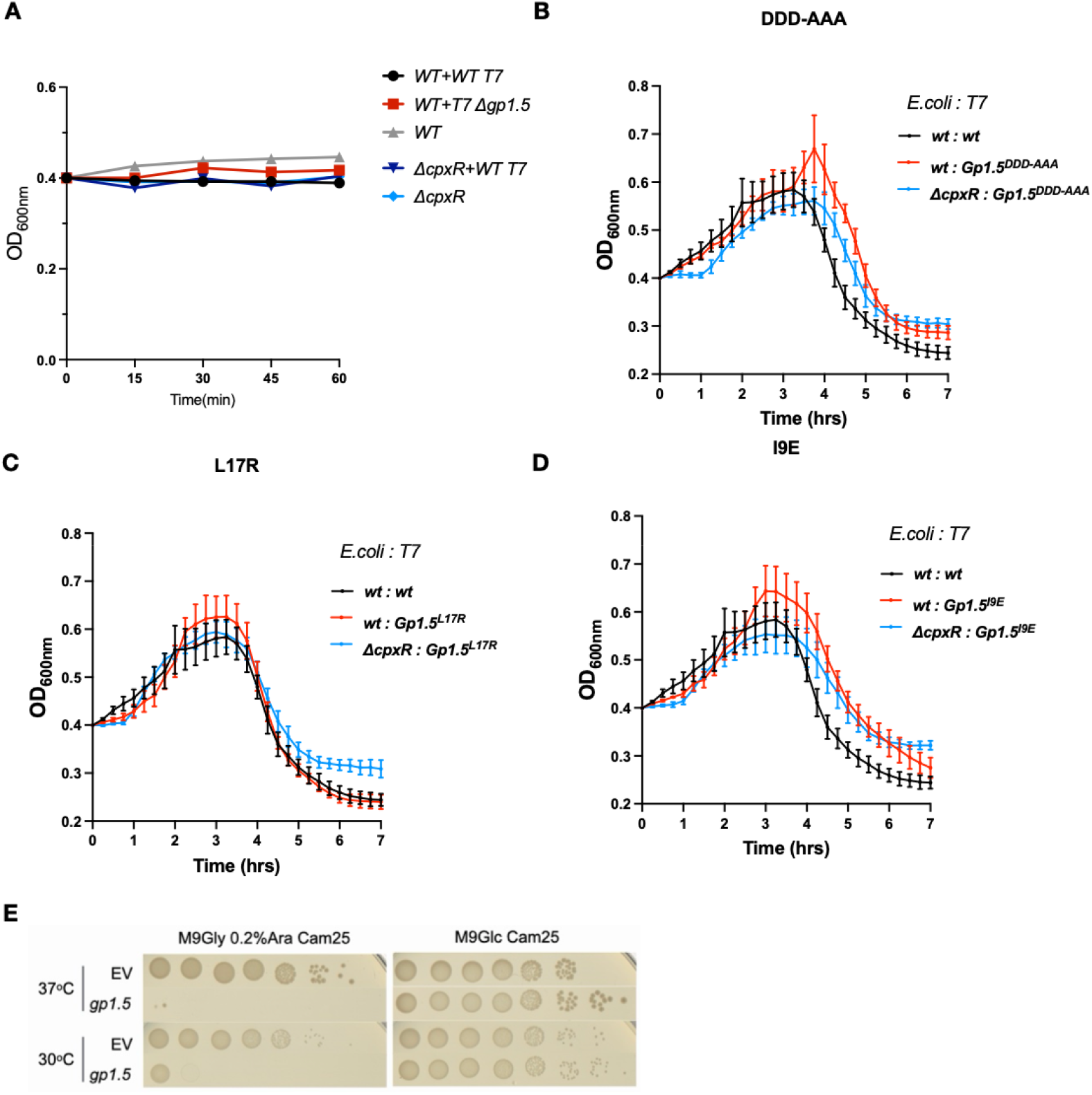
Reporter-assay OD_600nm_ controls, point-mutant lysis kinetics and temperature dependence of Gp1.5 toxicity. **A**, OD_600nm_ measurements during the 60-min infection-reporter experiment shown in Fig. 4C for wild-type MG1655 infected with wild-type T7 or *T7*Δ*gp1.5*, and for Δ*cpxR* cells infected with wild-type T7; uninfected wild-type and Δ*cpxR* controls are also shown. OD_600nm_ remained stable over the measurement window. **B-D**, Full lysis curves for the DDD-AAA (**B**), L17R (**C**) and I9E (**D**) *gp1.5* mutant phages in wild-type and Δ*cpxR* hosts, with wild-type T7 in wild-type MG1655 as the reference. **E**, Temperature dependence of Gp1.5 toxicity at 30 °C and 37 °C under inducing and repressing conditions. Panel A shows the OD_600nm_ trace corresponding to the representative reporter time course in Fig. 4C. For B-D, cells were pregrown to stationary phase in LB, washed and transferred to M9 glycerol before infection; curves show mean ± SD from three independent cultures. The spotting assay in E is representative of two independent experiments.

**Figure S5.**
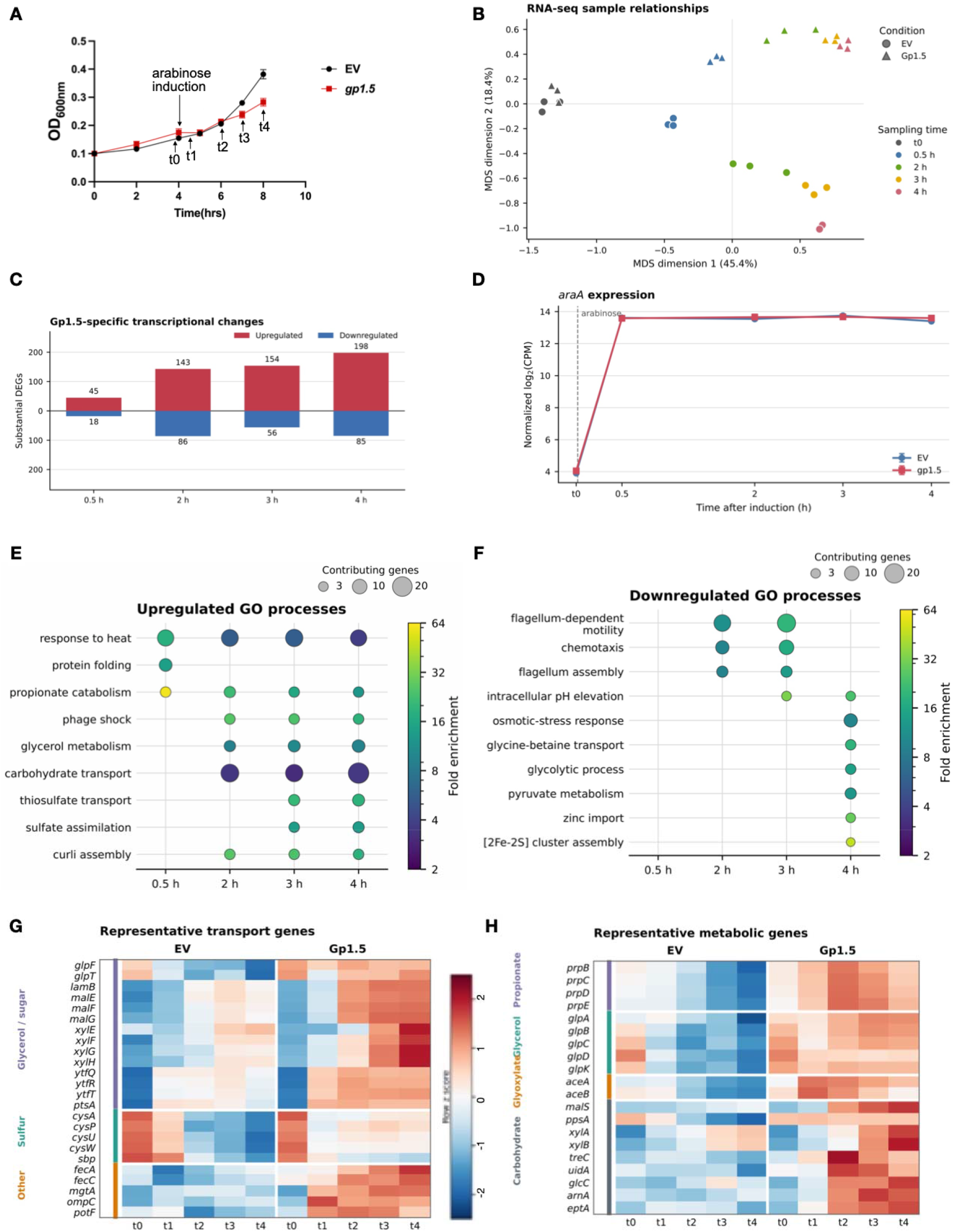
Time-resolved transcriptional responses. **A**, Growth of EV and *gp1.5* cultures; an arrow marks arabinose addition at 4 h. Mean ± SD from three cultures is shown. t0 was collected approximately 1 min before induction, followed by t1-t4 at 0.5, 2, 3 and 4 h afterward. **B**, Multidimensional scaling of 29 modeled samples using the 500 most variable host genes; EV4-t4 was excluded as described in Methods. **C**, Numbers of substantial genes in condition-by-time interaction contrasts (FDR < 0.05 and |log_2_ fold change| ≥ 1). **D**, Normalized *araA* expression. **E,F**, Selected nonredundant Gene Ontology Biological Process terms enriched among positive (**E**) or negative (**F**) interaction effects; size denotes gene count and color denotes fold enrichment. Only FDR < 0.05 terms are shown. **G,H**, Representative transport (**G**) and metabolic (**H**) genes, shown as row-wise *z* scores of condition-by-time mean normalized log_2_ CPM. EV t4 includes two replicates and the other groups three. Source values are in Data S1.

