## Supplemented file 1 for "Phage T7 microprotein Gp1.5 modulates Cpx-mediated stress adaptation to promote infection"

```
                                    10        20        30        40
MFU0777515.1:233-689/1-457  MIGSLTARIFAIFWLTLALVLMLVLMLPKLDSRQMTELLDSEQ-
WP_326971658.1:1-457/1-457  MIGSLTARIFAIFWLTLALVLMLVLMLPKLDSRQMTELLDSEQ-
CEC18609.1:1-457/1-457      MIGSLTARIFAIFWLTLALVLMLVLMLPKLDSRQMTELLDSEQ-
WP_313815891.1:1-457/1-457  MIGSLTARIFAIFWLTLALVLMLVLMLPKLDSRQMTELLDSEQ-
WP_219135180.1:1-457/1-457  MIXSLTARIFAIFWLTLALVLMLVLMLPKLDSRQMTELLDSEQ-
WP_440481846.1:1-453/1-453  MIGSLTARIFAIFWLTLALVLMLVLMLPKLDSRQMTELLDSEQ-
WP_024142286.1:1-451/1-451  MIGSLTARIFAIFWLTLALVLMLVLMLPKLDSRQMTELLDSEQ-
WP_162511297.1:1-437/1-437  MIGSLTARIFAIFWLTLALVLMLVLMLPKLDSRQMTELLDSEQ-
MCH5758577.1:1-435/1-435    MIGSLTARIFAIFWLTLALVLMLVLMLPKLDSRQMTELLDSEQ-
WP_141027719.1:1-431/1-431  MIGSLTARIFAIFWLTLALVLMLVLMLPKLDSRQMTELLDSEQ-
WP_000580400.1:1-429/1-429  MIGSLTARIFAIFWLTLALVLMLVLMLPKLDSRQMTELLDSEQ-
EJD2174219.1:1-427/1-427    MIGSLTARIFAIFWLTLALVLMLVLMLPKLDSRQMTELLDSEQ-
WP_059327478.1:1-415/1-415  ------------------------------------------K-
WP_447518914.1:1-456/1-456  MIGSLTARIFAIFWLTLALVLMLVLMLPKLDSRQMTELLESEQ-
WP_109010238.1:1-413/1-413  MIGSLTARIFAIFWLTLALVLMLVLMLPKLDSRQMTELLDSEQ-
EKT9704796.1:1-483/1-483    MIGSLTARIFAIFWLTLALVLMLVLMLPKLDSRQMTELLESEQ-
MDF2529073.1:214-643/1-430  ---------------------------PKLDSRQMTELLDSEQ-
WP_053276419.1:1-397/1-397  MIGSLTARIFAIFWLTLALVLMLVLMLPKLDSRQMTELLDSEQ-
WP_226573558.1:1-457/1-457  MIGSLTARIFAIFWLTLALVLMLVLMLPKLDSRQMTELLQSEQ-
WP_238712356.1:1-457/1-457  MIGSLTARIFAIFWLTLALVLMLVLMLPKLDSRQMTELLESEQ-
SUH90468.1:1-388/1-388      MIGSLTARIFAIFWLTLALVLMLVLMLPKLDSRQMTELLDSEQ-
WP_465017646.1:1-425/1-425  MIGSLTARIFAIFWLTLALVLMLVLMLPKLDSRQMTELLDSEQ-
WP_061799768.1:1-456/1-456  MINSLTARIFAIFWFTLALVLMLVLMVPKLDSRQMTSLLDSEQ-
WP_287148938.1:1-455/1-455  MINSLTARIFAIFWFTLALVLMLVLMVPKLDSRQMTSLLDSEQ-
WP_009637716.1:1-456/1-456  MINSLTARIFAIFWFTLALVLMLVLMVPKLDSRQLTPLLDSEQ-
WP_087637565.1:1-421/1-421  MIGSLTARIFAIFWLTLALVLMLVLMLPKLDSRQMTELLESEQ-
WP_075183282.1:1-454/1-454  MIGSLTTRIFAIFWLTLALVLMLVLMLPKLDSRQMTPLIESEQ-
WP_011411993.1:1-453/1-453  MINSLTARIFAIFWLTLALVLMLVLMVPKLDSRQMTQLLDSEQ-
WP_200547474.1:1-454/1-454  MISSLTTRIFAIFWLTLALVLMLVLMLPKLDSRQMTPLLDSEE-
MDF7679492.1:1-457/1-457    MIGSLTARIFAIFWLTLALVLMLVLMLPKLDMRKMTELLESEQ-
WP_275770795.1:1-454/1-454  MIGSLTTRIFAIFWLTLALVLMLVLMVPKLDSRQMTPLLESEQ-
WP_130994546.1:1-456/1-456  MINSLTARIFAIFWLTLALVLMVVLMLPKFDSRQLTSLLDSER-
WP_038244702.1:1-454/1-454  MINSLTTRIFAIFWFTLALVLMLVLMVPKLDSRQLTPLLDNEQ-
MHO1689840.1:1-440/1-440    MISSLTARIFAIFWLTLALVLMLVLMLPKLDSRQMTNLMENEQ-
WP_029685069.1:1-454/1-454  MISSLTTRIFAIFWLTLALVLMLVLMVPKLDSRQMASLLGSEQ-
CAK9886973.1:1-457/1-457    MISSLTTRIFAIFWLTLALVLLLVLMLPKLDTRQITPLLDSEQ-
WP_250332878.1:1-454/1-454  MIASLTTRIFAIFWLTLALVLMLVLMVPKLDSRQITSLLPSEY-
WP_331122116.1:1-456/1-456  MINSLTARIFAIFWLTLALVLMLVLMVPKLDSRQLTTLLDSEQ-
MDI5822559.1:1-363/1-363    --------------------------------------------
CAK8738061.1:1-453/1-453    MINSLTARIFAIFWLTLALVLMLVLMVPKLDSRQMTQLLDSEQ-
KMJ05144.1:1-447/1-447      MINSLTARIFAIFWFTLALVLMLVLMVPKLDSRQMTSLLDSEQ-
WP_262980282.1:1-466/1-466  MINSLTARIFAIFWFTLALVLMLVLMVPKLDSRQLTSLLENEYR
WP_222159117.1:1-457/1-457  MIDSLTSRIFAIFWLTLALVLMQVLMLPKLDSRQMTALLENEY-
WP_308953884.1:1-393/1-393  --------------------------------------------
WP_311746338.1:1-452/1-452  MINSLSARIFAIFWLTLALVLVLVMMVPKLDSRQLTPLLESEY-
WP_005290989.1:1-457/1-457  MINSLTARIFAIFWLTLALVLMVVLMLPKLDSRQITSLLDSER-
WP_150436050.1:1-456/1-456  MINSLTARIFAIFWFTLALVLMLVLMVPKLDSRKLTSLLDSEQ-
WP_136166646.1:1-456/1-456  MINSLTARIFAIFWLTLALVLMLVLMVPKLDSRQLTALLESEQ-
WP_099120890.1:1-456/1-456  MINSLTARIFAIFWLTLALVLMVALMVPKLDSRQLTPLLDSEY-
WP_026740871.1:1-456/1-456  MINSLTARIFAIFWLTLVLVLMLVLMLPKLDSRQLTPLLESEQ-
WP_059290299.1:1-345/1-345  --------------------------------------------
WP_057084397.1:1-455/1-455  MINSLTARIFAIFWLTLALVLMLVLMLPKLDSRQLTPLLENEQ-
WP_079847877.1:1-351/1-351  MIGSLTARIFAIFWLTLALVLMLVLMLPKLDSRQMTELLDSEQ-
WP_038223658.1:1-456/1-456  MINSLTARIFAIFWLTLALVLMVALMAPKLDSRQLTPLLDSEY-
VDZ81716.1:1-347/1-347      --------------------------------------------
WP_115458042.1:1-453/1-453  MINSLTARIFAIFWLTLVLVLMVVLMLPKLDSRQMTALLDSER-
VDZ91286.1:1-354/1-354      MIGSLTARIFAIFWLTLALVLMLVLMLPKLDSRQMTELLDSEQ-
WP_092512122.1:1-458/1-458  MINSLTARIFAIFWLTLALVLMVALMAPKLDSRQLTPLLDNEY-
```

```
                                 50        60        70        80
MFU0777515.1:233-689/1-457  ---------RQGLMIEQHVEAELANDPP----------------
WP_326971658.1:1-457/1-457  ---------RQGLMIEQHVEAELANDPP----------------
CEC18609.1:1-457/1-457      ---------RQGLMIEQHVEAELANDPP----------------
WP_313815891.1:1-457/1-457  ---------RQGLMIEQHVEAELANDPP----------------
WP_219135180.1:1-457/1-457  ---------RQGLMIEQHVEAELANDPP----------------
WP_440481846.1:1-453/1-453  ---------RQGLMIEQHVEAELANDPP----------------
WP_024142286.1:1-451/1-451  ---------RQGLMIEQHVEAELANDPP----------------
WP_162511297.1:1-437/1-437  ---------RQGLMIEQHVEAELANDPP----------------
MCH5758577.1:1-435/1-435    ---------RQGLMIEQHVEAELANDPP----------------
WP_141027719.1:1-431/1-431  ---------RQGLMIEQHVEAELANDPP----------------
WP_000580400.1:1-429/1-429  ---------RQGLMIEQHVEAELANDPP----------------
EJD2174219.1:1-427/1-427    ---------RQGLMIEQHVEAELANDPP----------------
WP_059327478.1:1-415/1-415  ---------RQGLMIEQHVEAELANDPP----------------
WP_447518914.1:1-456/1-456  ---------RQGIMIEQHVEAELANDPP----------------
WP_109010238.1:1-413/1-413  ---------RQGLMIEQHVEAELANDPP----------------
EKT9704796.1:1-483/1-483    ---------RQGIMIEQHVEAELANDPPNDLMWWRRLFRAIDKH
MDF2529073.1:214-643/1-430  ---------RQGVMIEQHVEAELANDPP----------------
WP_053276419.1:1-397/1-397  ---------RQGLMIEQHVEAELANDPP----------------
WP_226573558.1:1-457/1-457  ---------RQGMMIEQHVEAELANDPP----------------
WP_238712356.1:1-457/1-457  ---------RQGTMIEQHVEAELANDPP----------------
SUH90468.1:1-388/1-388      ---------RQGLMIEQHVEAELANDPP----------------
WP_465017646.1:1-425/1-425  ---------RQGLMIEQHVEAELANDPP----------------
WP_061799768.1:1-456/1-456  ---------RQGLMLEQHVEAELQNDPA----------------
WP_287148938.1:1-455/1-455  ---------RQGLMLEQHVEAELQNDPA----------------
WP_009637716.1:1-456/1-456  ---------RQGLMIEQHVEAELAGDPA----------------
WP_087637565.1:1-421/1-421  ---------RQGIMIEQHVEAELANDPP----------------
WP_075183282.1:1-454/1-454  ---------RQGIMIEQHVEAELIQDPA----------------
WP_011411993.1:1-453/1-453  ---------RQGVMLQQHVEAELAADPA----------------
WP_200547474.1:1-454/1-454  ---------RQGVMIEQHVEAELAQDPP----------------
MDF7679492.1:1-457/1-457    ---------RQGIMIEQHVEAELATNPP----------------
WP_275770795.1:1-454/1-454  ---------RQGIMIEQHVEAELSQDPP----------------
WP_130994546.1:1-456/1-456  ---------RQGIMLEQHVEAELAVDPA----------------
WP_038244702.1:1-454/1-454  --------RQGVMLEQHIEAELARDPA-----------------
MHO1689840.1:1-440/1-440    ---------RQGDMIEQHVEAELAIDPP----------------
WP_029685069.1:1-454/1-454  ---------RQGVMIEQHVEAELAQDPP----------------
CAK9886973.1:1-457/1-457    ---------RQGTMLEQHIEAELSQDPP----------------
WP_250332878.1:1-454/1-454  ---------REGAMVEQHIEAELRQDPP----------------
WP_331122116.1:1-456/1-456  ---------RQGIMLQQHVEAELAGDPA----------------
MDI5822559.1:1-363/1-363    --------------------------------------------
CAK8738061.1:1-453/1-453    ---------RQGVMLQQHVEAELAADPA----------------
KMJ05144.1:1-447/1-447      ---------RQGLMLEQHVEAELQNDPA----------------
WP_262980282.1:1-466/1-466  QGVMLENEYRQGVMLEQHIEAELAQDPA----------------
WP_222159117.1:1-457/1-457  ---------RQGVMLEQHIEADLAADPP----------------
WP_308953884.1:1-393/1-393  --------------------------------------------
WP_311746338.1:1-452/1-452  ---------RQGVMLEQHIEAELAQDPA----------------
WP_005290989.1:1-457/1-457  ---------RQGIMLEQHVEAELAVDPP----------------
WP_150436050.1:1-456/1-456  ---------RQGTMLEKHIEIELANDPP----------------
WP_136166646.1:1-456/1-456  ---------RQGIMLEQHIEADLANTPA----------------
WP_099120890.1:1-456/1-456  ---------HQGNQLARHIEAELTRHPP----------------
WP_026740871.1:1-456/1-456  ---------RQGLMLEQHIEAELANDPA----------------
WP_059290299.1:1-345/1-345  --------------------------------------------
WP_057084397.1:1-455/1-455  ---------RQGLMLEQHIEAELASDPA----------------
WP_079847877.1:1-351/1-351  ---------RQGLMIEQHVEAELANDPP----------------
WP_038223658.1:1-456/1-456  ---------QQGTILAKQIEKELTRYPA----------------
VDZ81716.1:1-347/1-347      --------------------------------------------
WP_115458042.1:1-453/1-453  ---------RQGVMLEQHVEAELAADPA----------------
VDZ91286.1:1-354/1-354      ---------RQGVMIEQHVEAELANDPP----------------
WP_092512122.1:1-458/1-458  ---------QQGRMLAKQIEEELALYPA----------------
```

```
                             90        100       110       120       130
MFU0777515.1:233-689/1-457  ----------NDLMWWRRLFRAIDKWAPPGQRLLLVTTE-GRVI
WP_326971658.1:1-457/1-457  ----------NDLMWWRRLFRAIDKWAPPGQRLLLVTTE-GRVI
CEC18609.1:1-457/1-457      ----------NDLMWWRRLFRAIDKWAPPGQRLLLVTSE-GRVI
WP_313815891.1:1-457/1-457  ----------NDLMWWRRLFRAIDKWAPPGQRLLLVTSE-GRVI
WP_219135180.1:1-457/1-457  ----------NDLMWWRRLFRAIDKWAPPGQRLLLVTSE-GRVI
WP_440481846.1:1-453/1-453  ----------NDLMWWRRLFRAIDKWAPPGQRLLLVTSE-GRVI
WP_024142286.1:1-451/1-451  ----------NDLMWWRRLFRAIDKWAPPGQRLLLVTSE-GRVI
WP_162511297.1:1-437/1-437  ----------NDLMWWRRLFRAIDKWAPPGQRLLLVTTE-GRVI
MCH5758577.1:1-435/1-435    ----------NDLMWWRRLFRAIDKWAPPGQRLLLVTSE-GRVI
WP_141027719.1:1-431/1-431  ----------NDLMWWRRLFRAIDKWAPPGQRLLLVTSE-GRVI
WP_000580400.1:1-429/1-429  ----------NDLMWWRRLFRAIDKWAPPGQRLLLVTSE-GRVI
EJD2174219.1:1-427/1-427    ----------NDLMWWRRLFRAIDKWAPPGQRLLLVTSE-GRVI
WP_059327478.1:1-415/1-415  ----------NDLMWWRRLFRAIDKWAPPGQRLLLVTTE-GRVI
WP_447518914.1:1-456/1-456  ----------NDLMWWRRLFRAIDKWAPPGQRLLLVTSE-GRVI
WP_109010238.1:1-413/1-413  ----------NDLMWWRRLFRAIDKWAPPGQRLLLVTTE-GRVI
EKT9704796.1:1-483/1-483    VEAELANDPPNDLMWWRRLFRAIDKWAPPGQRLLLVTSE-GRVI
MDF2529073.1:214-643/1-430  ----------NDLMWWRRLFRAIDKWAPPGQRLLLVTSE-GRVI
WP_053276419.1:1-397/1-397  ----------NDLMWWRRLFRAIDKWAPPGQRLLLVTTE-GRVI
WP_226573558.1:1-457/1-457  ----------NDLMWWRRLFRAIDKWAPPGQRLLLVTSE-GRVI
WP_238712356.1:1-457/1-457  ----------NDLMWWRRLFRSIDKWAPPGQRLLLVTSE-GRVI
SUH90468.1:1-388/1-388      ----------NDLMWWRRLFRAIDKWAPPGQRLLLVTSE-GRVI
WP_465017646.1:1-425/1-425  ----------NDLMWWRRLFRAIDKWAPPGQRLLLVTTE-G---
WP_061799768.1:1-456/1-456  ----------NDLMWWRRLFRAIDKWAPPGQRLILVTSE-GRVI
WP_287148938.1:1-455/1-455  ----------NDLMWWRRLFRAIDKWAPPGQRLLLVTSE-GRVI
WP_009637716.1:1-456/1-456  ----------NDLMWWRRLFRAIDKWAPPGQRLLLVTSE-GRVI
WP_087637565.1:1-421/1-421  ----------NDLMWWRRLFRAIDKWAPPGQRLLLVTSE-GRVI
WP_075183282.1:1-454/1-454  ----------NDLMWWRRLFRAIDKWAPPGQRLLLVTSE-GRVI
WP_011411993.1:1-453/1-453  ----------NDLMWWRRLFRAIDKWAPPGQRLILVTSE-GRVI
WP_200547474.1:1-454/1-454  ----------NDLMWWRRLFRAIDKWAPPGQRLLLVTSE-GRVI
MDF7679492.1:1-457/1-457    ----------NDLMWWRRLSHAIEKWAPPGQRLLLVTSE-GRII
WP_275770795.1:1-454/1-454  ----------NDLMWWRRLFRAVEKWAPPGQRLLLVTSE-GRVI
WP_130994546.1:1-456/1-456  ----------NDLMWWRRLFRAIDKWSPPGQRLLLVTSE-GRVI
WP_038244702.1:1-454/1-454  ---------NDLMWWRRLYRAIEKWAPPGQHLVLVTSE-GRVIG
MHO1689840.1:1-440/1-440    ----------NDLMWWRRLFRVIDKWAPPGQRLLLVTSE-GRII
WP_029685069.1:1-454/1-454  ----------NDLMWWRRLYRAIDKWAPPGQHLLLVTSE-GRVI
CAK9886973.1:1-457/1-457    ----------NDLMWWRRLLRAIDKWAPPGQRLLLVTSE-GRVI
WP_250332878.1:1-454/1-454  ----------NDLMWWRRLYRAIDKWAPPGQHLLLVTSE-GRVI
WP_331122116.1:1-456/1-456  ----------NDLMWWRRLFRSIDKWAPPGQRLILVTSE-GRVI
MDI5822559.1:1-363/1-363    -------------------------------------SE-GRVI
CAK8738061.1:1-453/1-453    ----------NDLMWWRRLFRAIDKWAPPGQRLILVTSE-GRVI
KMJ05144.1:1-447/1-447      ----------NDLMWWRRLFRAIDKWAPPGQRLLLVTSE-GRVI
WP_262980282.1:1-466/1-466  ----------NDLLWWRRLFRAIEKWAPPSQRLILVTSE-GRVI
WP_222159117.1:1-457/1-457  ----------NDLFWWRRLFRVIEKWSPPGQRLVFVTSE-GRIF
WP_308953884.1:1-393/1-393  ------------LMWWRRLFRAIDKWAPPGQRLLLVTSE-GRVI
WP_311746338.1:1-452/1-452  ----------NDLLWWRRLIRAIDKWAPPGQRLIIVTSE-GRII
WP_005290989.1:1-457/1-457  ----------NDLLWWRRLFRAIDKWSPPGQRLLLVTSE-GRVI
WP_150436050.1:1-456/1-456  ----------NDLLWWRRLFHVIEKWAPPGQRLLLVTSE-GRVL
WP_136166646.1:1-456/1-456  ----------NDLRWWVRLFWVIEKWAPPGQRLLLVTSE-GRVL
WP_099120890.1:1-456/1-456  ----------SDLFWWLRLDRAIVKWVPPDQRLFLATGE-GRVI
WP_026740871.1:1-456/1-456  ----------NDLLWWRRLFHAIEKWAPPGQRLLLVTTE-GRVI
WP_059290299.1:1-345/1-345  --------------------------------------------
WP_057084397.1:1-455/1-455  ----------NDLLWWRRLFRVIEKWAPPGQRLLLVTSE-GRVI
WP_079847877.1:1-351/1-351  ----------NDLMWWRRLFRAIDKWAPPGQRLLLVTSE-GRVI
WP_038223658.1:1-456/1-456  ----------NELFWWLRLDRAIAKWTPPGQLLLLVTSE-GRIV
VDZ81716.1:1-347/1-347      -----------------------------------MTSE-GRVI
WP_115458042.1:1-453/1-453  ----------NDLLWWRRLFRAIDKWSPPGQRLILVTSE-GRVI
VDZ91286.1:1-354/1-354      ----------NDLMWWRRLFRAIDKWAPPGQRLLLVTSE-GRVI
WP_092512122.1:1-458/1-458  ----------DDMFWWLRLDRAIAQLTPPSQRILLVTRE-GRII
```

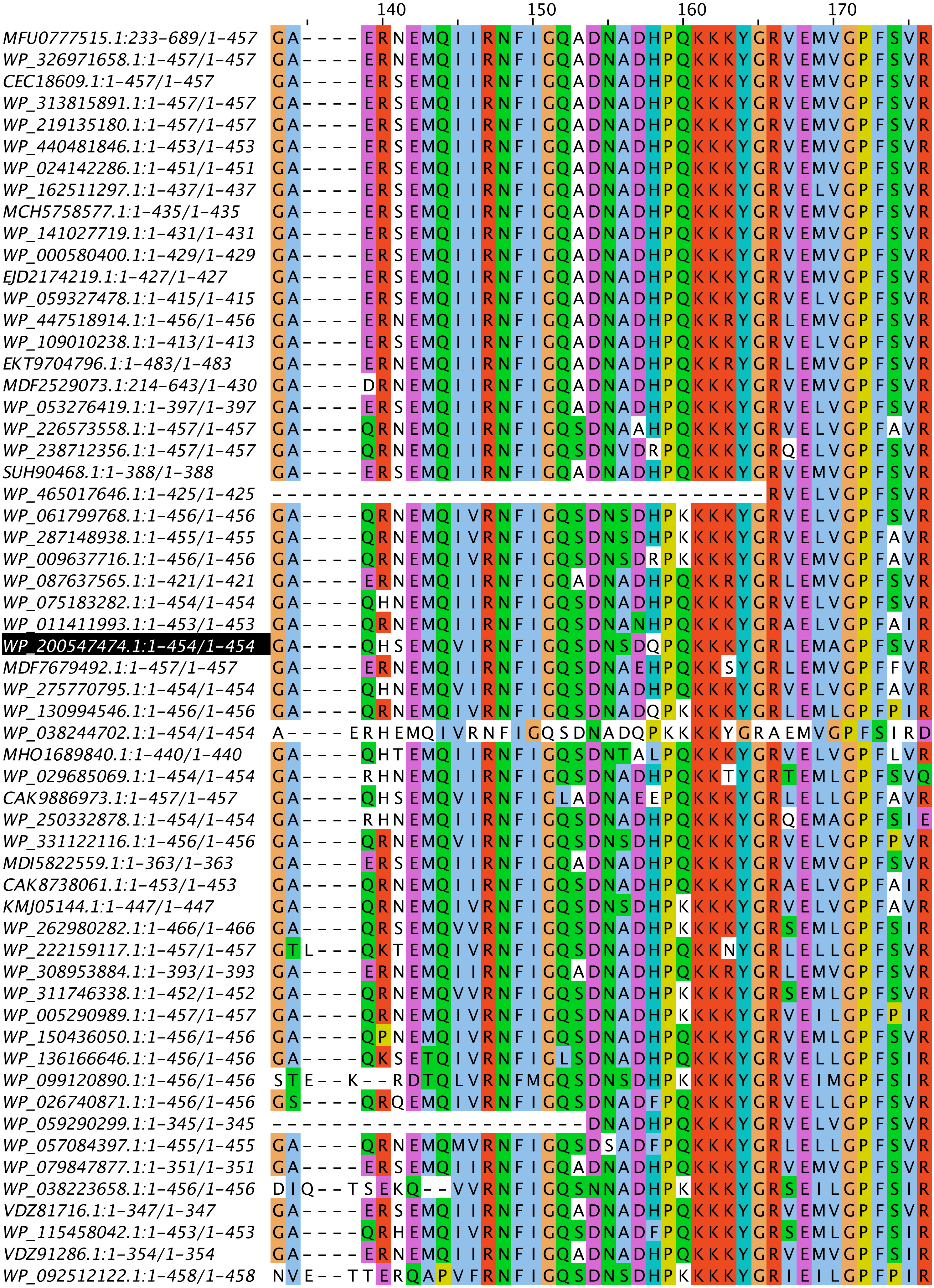

140 150 160 170
MFU0777515.1:233-689/1-457 GA----ERNEMQIIRNFIGQADNADHPQKKKYGRVEMVGPFSVR
WP_326971658.1:1-457/1-457 GA----ERNEMQIIRNFIGQADNADHPQKKKYGRVEMVGPFSVR
CEC18609.1:1-457/1-457 GA----ERSEMQIIRNFIGQADNADHPQKKKYGRVEMVGPFSVR
WP_313815891.1:1-457/1-457 GA----ERSEMQIIRNFIGQADNADHPQKKKYGRVEMVGPFSVR
WP_219135180.1:1-457/1-457 GA----ERSEMQIIRNFIGQADNADHPQKKKYGRVEMVGPFSVR
WP_440481846.1:1-453/1-453 GA----ERSEMQIIRNFIGQADNADHPQKKKYGRVEMVGPFSVR
WP_024142286.1:1-451/1-451 GA----ERSEMQIIRNFIGQADNADHPQKKKYGRVEMVGPFSVR
WP_162511297.1:1-437/1-437 GA----ERSEMQIIRNFIGQADNADHPQKKKYGRVELVGPFSVR
MCH5758577.1:1-435/1-435 GA----ERSEMQIIRNFIGQADNADHPQKKKYGRVEMVGPFSVR
WP_141027719.1:1-431/1-431 GA----ERSEMQIIRNFIGQADNADHPQKKKYGRVEMVGPFSVR
WP_000580400.1:1-429/1-429 GA----ERSEMQIIRNFIGQADNADHPQKKKYGRVEMVGPFSVR
EJD2174219.1:1-427/1-427 GA----ERSEMQIIRNFIGQADNADHPQKKKYGRVEMVGPFSVR
WP_059327478.1:1-415/1-415 GA----ERSEMQIIRNFIGQADNADHPQKKKYGRVELVGPFSVR
WP_447518914.1:1-456/1-456 GA----ERNEMQIIRNFIGQADNADHPQKKRYGRLEMVGPFSVR
WP_109010238.1:1-413/1-413 GA----ERSEMQIIRNFIGQADNADHPQKKKYGRVELVGPFSVR
EKT9704796.1:1-483/1-483 GA----ERNEMQIIRNFIGQADNADHPQKKRYGRLEMVGPFSVR
MDF2529073.1:214-643/1-430 GA----DRNEMQIIRNFIGQADNADHPQKKKYGRVEMVGPFSVR
WP_053276419.1:1-397/1-397 GA----ERSEMQIIRNFIGQADNADHPQKKKYGRVELVGPFSVR
WP_226573558.1:1-457/1-457 GA----QRNEMQIIRNFIGQSDNAAHPQKKKYGRVELVGPFAVR
WP_238712356.1:1-457/1-457 GA----QRNEMQIIRNFIGQSDNVDRPQKKKYGRQELVGPFSVR
SUH90468.1:1-388/1-388 GA----ERSEMQIIRNFIGQADNADHPQKKKYGRVEMVGPFSVR
WP_465017646.1:1-425/1-425 ---------------------------------RVELVGPFSVR
WP_061799768.1:1-456/1-456 GA----QRNEMQIVRNFIGQSDNSDHPKKKKYGRVELVGPFSVR
WP_287148938.1:1-455/1-455 GA----QRNEMQIVRNFIGQSDNSDHPKKKKYGRVELVGPFAVR
WP_009637716.1:1-456/1-456 GA----QRNEMQIVRNFIGQSDNSDRPKKKKYGRVEMVGPFAVR
WP_087637565.1:1-421/1-421 GA----ERNEMQIIRNFIGQADNADHPQKKRYGRLEMVGPFSVR
WP_075183282.1:1-454/1-454 GA----QHNEMQIIRNFIGQSDNADHPQKKKYGRVELVGPFSVR
WP_011411993.1:1-453/1-453 GA----QRNEMQIIRNFIGQSDNANHPQKKKYGRAELVGPFAIR
WP_200547474.1:1-454/1-454 GA----QHSEMQVIRNFIGQSDNSDQPQKKKYGRLEMAGPFSVR
MDF7679492.1:1-457/1-457 GA----ERNEMQIIRNFIGQSDNAEHPQKKSYGRLEMVGPFFVR
WP_275770795.1:1-454/1-454 GA----QHNEMQVIRNFIGQSDNADHPQKKKYGRVELVGPFAVR
WP_130994546.1:1-456/1-456 GA----QRNEMQIVRNFIGQSDNADQPKKKKYGRLEMLGPFPIR
WP_038244702.1:1-454/1-454 A----ERHEMQIVRNFIGQSDNADQPKKKKYGRAEMVGPFSIRD
MHO1689840.1:1-440/1-440 GA----QHTEMQIIRNFIGQSDNTALPQKKKYGRVELVGPFLVR
WP_029685069.1:1-454/1-454 GA----RHNEMQIIRNFIGQSDNADHPQKKTYGRTEMLGPFSVQ
CAK9886973.1:1-457/1-457 GA----QHSEMQVIRNFIGLADNAEEPQKKKYGRLELLGPFAVR
WP_250332878.1:1-454/1-454 GA----RHNEMQIIRNFIGQSDNADHPQKKKYGRQEMAGPFSIE
WP_331122116.1:1-456/1-456 GA----QRNEMQVIRNFIGQSDNSDHPQKKKYGRVELVGPFPVR
MDI5822559.1:1-363/1-363 GA----ERSEMQIIRNFIGQADNADHPQKKKYGRVEMVGPFSVR
CAK8738061.1:1-453/1-453 GA----QRNEMQIIRNFIGQSDNADHPQKKKYGRAELVGPFAIR
KMJ05144.1:1-447/1-447 GA----QRNEMQIVRNFIGQSDNSDHPKKKKYGRVELVGPFAVR
WP_262980282.1:1-466/1-466 GA----QRSEMQVVRNFIGQSDNADHPKKKKYGRSEMLGPFSIR
WP_222159117.1:1-457/1-457 GTL---QKTEMQIVRNFIGQSDNADHPQKKNYGRLELLGPFSVR
WP_308953884.1:1-393/1-393 GA----ERNEMQIIRNFIGQADNADHPQKKRYGRLEMVGPFSVR
WP_311746338.1:1-452/1-452 GA----QRNEMQVVRNFIGQSDNADHPKKKKYGRSEMLGPFSVR
WP_005290989.1:1-457/1-457 GA----QRNEMQIVRNFIGQSDNADHPKKKKYGRVEILGPFPIR
WP_150436050.1:1-456/1-456 GA----QPNEMQIVRNFIGQSDNADHPQKKKYGRVEMLGPFSVR
WP_136166646.1:1-456/1-456 GA----QKSETQIVRNFIGLSDNADHPQKKKYGRVELLGPFSIR
WP_099120890.1:1-456/1-456 STE--K--RDTQLVRNFMGQSDNSDHPKKKKYGRVEIMGPFSIR
WP_026740871.1:1-456/1-456 GS----QRQEMQIVRNFIGQSDNADFPQKKKYGRVELLGPFSVR
WP_059290299.1:1-345/1-345 ---------------------DNADHPQKKKYGRVELVGPFSVR
WP_057084397.1:1-455/1-455 GA----QRNEMQMVRNFIGQSDSADFPQKKKYGRLELLGPFSVR
WP_079847877.1:1-351/1-351 GA----ERSEMQIIRNFIGQADNADHPQKKKYGRVEMVGPFSVR
WP_038223658.1:1-456/1-456 DIQ--TSEKQ--VVRNFIGQSNNADHPKKKKYGRSEILGPFSIR
VDZ81716.1:1-347/1-347 GA----ERSEMQIIRNFIGQADNADHPQKKKYGRVEMVGPFSVR
WP_115458042.1:1-453/1-453 GA----QRHEMQIVRNFIGQSDNADFPQKKKYGRSEMLGPFSIR
VDZ91286.1:1-354/1-354 GA----ERNEMQIIRNFIGQADNADHPQKKKYGRVEMVGPFSIR
WP_092512122.1:1-458/1-458 NVE--TTERQAPVFRNFIGQSDNSDHPKKKKYGRIEILGPFPIR

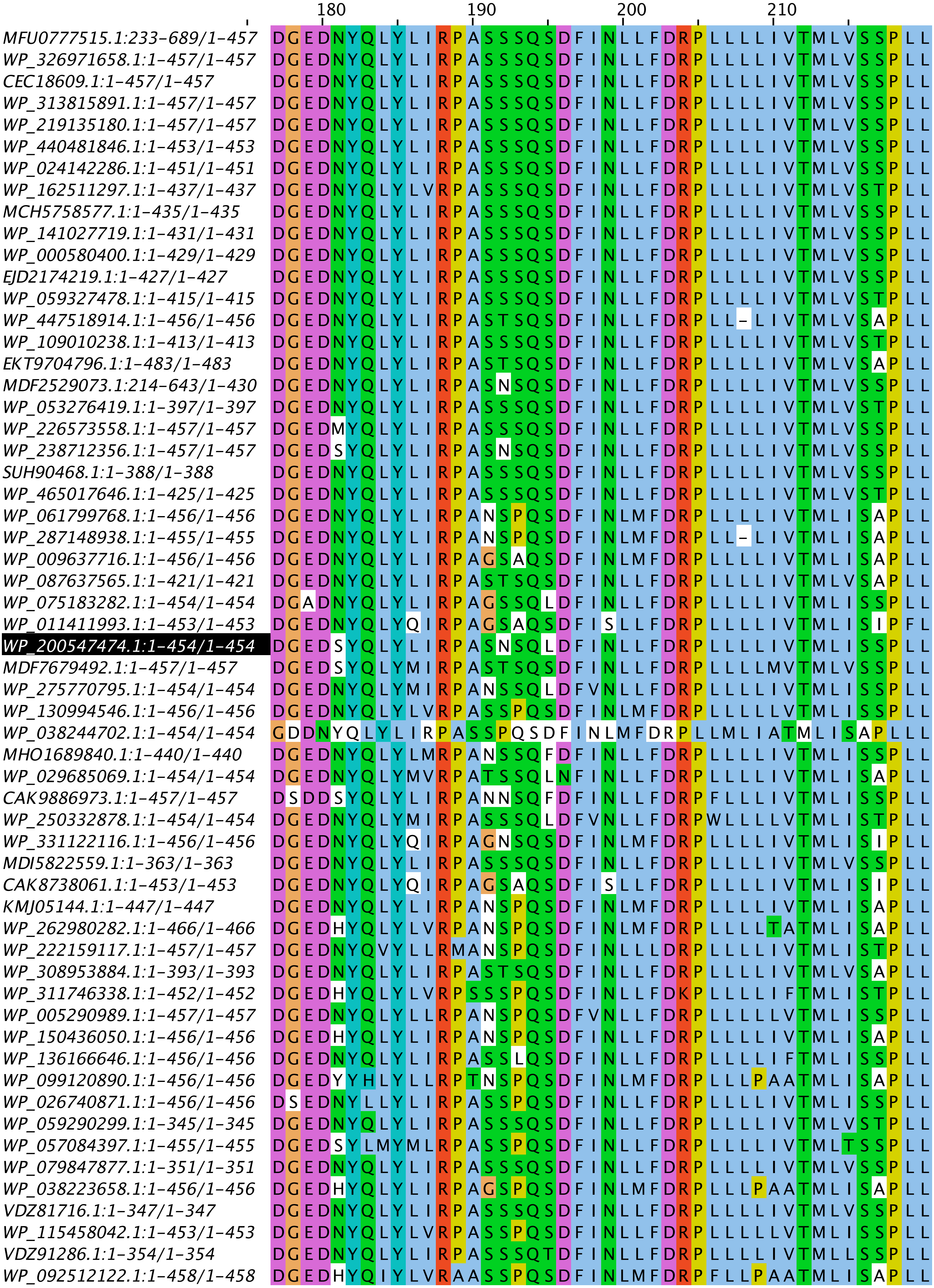

180 190 200 210
MFU0777515.1:233-689/1-457 DGEDNYQLYLIRPASSSQSDFINLLFDRPLLLLIVTMLVSSPLL
WP_326971658.1:1-457/1-457 DGEDNYQLYLIRPASSSQSDFINLLFDRPLLLLIVTMLVSSPLL
CEC18609.1:1-457/1-457 DGEDNYQLYLIRPASSSQSDFINLLFDRPLLLLIVTMLVSSPLL
WP_313815891.1:1-457/1-457 DGEDNYQLYLIRPASSSQSDFINLLFDRPLLLLIVTMLVSSPLL
WP_219135180.1:1-457/1-457 DGEDNYQLYLIRPASSSQSDFINLLFDRPLLLLIVTMLVSSPLL
WP_440481846.1:1-453/1-453 DGEDNYQLYLIRPASSSQSDFINLLFDRPLLLLIVTMLVSSPLL
WP_024142286.1:1-451/1-451 DGEDNYQLYLIRPASSSQSDFINLLFDRPLLLLIVTMLVSSPLL
WP_162511297.1:1-437/1-437 DGEDNYQLYLVRPASSSQSDFINLLFDRPLLLLIVTMLVSTPLL
MCH5758577.1:1-435/1-435 DGEDNYQLYLIRPASSSQSDFINLLFDRPLLLLIVTMLVSSPLL
WP_141027719.1:1-431/1-431 DGEDNYQLYLIRPASSSQSDFINLLFDRPLLLLIVTMLVSSPLL
WP_000580400.1:1-429/1-429 DGEDNYQLYLIRPASSSQSDFINLLFDRPLLLLIVTMLVSSPLL
EJD2174219.1:1-427/1-427 DGEDNYQLYLIRPASSSQSDFINLLFDRPLLLLIVTMLVSSPLL
WP_059327478.1:1-415/1-415 DGEDNYQLYLIRPASSSQSDFINLLFDRPLLLLIVTMLVSTPLL
WP_447518914.1:1-456/1-456 DGEDNYQLYLIRPASTSQSDFINLLFDRPLL-LIVTMLVSAPLL
WP_109010238.1:1-413/1-413 DGEDNYQLYLIRPASSSQSDFINLLFDRPLLLLIVTMLVSTPLL
EKT9704796.1:1-483/1-483 DGEDNYQLYLIRPASTSQSDFINLLFDRPLLLLIVTMLVSAPLL
MDF2529073.1:214-643/1-430 DGEDNYQLYLIRPASNSQSDFINLLFDRPLLLLIVTMLVSSPLL
WP_053276419.1:1-397/1-397 DGEDNYQLYLIRPASSSQSDFINLLFDRPLLLLIVTMLVSTPLL
WP_226573558.1:1-457/1-457 DGEDMYQLYLIRPASSSQSDFINLLFDRPLLLLIVTMLVSSPLL
WP_238712356.1:1-457/1-457 DGEDSYQLYLIRPASNSQSDFINLLFDRPLLLLIVTMLVSSPLL
SUH90468.1:1-388/1-388 DGEDNYQLYLIRPASSSQSDFINLLFDRPLLLLIVTMLVSSPLL
WP_465017646.1:1-425/1-425 DGEDNYQLYLIRPASSSQSDFINLLFDRPLLLLIVTMLVSTPLL
WP_061799768.1:1-456/1-456 DGEDNYQLYLIRPANSPQSDFINLMFDRPLLLLIVTMLISAPLL
WP_287148938.1:1-455/1-455 DGEDNYQLYLIRPANSPQSDFINLMFDRPLL-LIVTMLISAPLL
WP_009637716.1:1-456/1-456 DGEDNYQLYLIRPAGSAQSDFINLMFDRPLLLLIVTMLISAPLL
WP_087637565.1:1-421/1-421 DGEDNYQLYLIRPASTSQSDFINLLFDRPLLLLIVTMLVSAPLL
WP_075183282.1:1-454/1-454 DGADNYQLYLIRPAGSSQLDFINLLFDRPLLLLIVTMLISSPLL
WP_011411993.1:1-453/1-453 DGEDNYQLYQIRPAGSAQSDFISLLFDRPLLLLIVTMLISIPFL
WP_200547474.1:1-454/1-454 DGEDSYQLYLIRPASNSQLDFINLLFDRPLLLLIVTMLISSPLL
MDF7679492.1:1-457/1-457 DGEDSYQLYMIRPASTSQSDFINLLFDRPLLLLMVTMLVSSPLL
WP_275770795.1:1-454/1-454 DGEDNYQLYMIRPANSSQLDFVNLLFDRPLLLLIVTMLISSPLL
WP_130994546.1:1-456/1-456 DGEDNYQLYLVRPASSPQSDFINLMFDRPLLLLLVTMLISSPLL
WP_038244702.1:1-454/1-454 GDDNYQLYLIRPASSPQSDFINLMFDRPLLMLIATMLISAPLLL
MHO1689840.1:1-440/1-440 DGEDNYQLYLMRPANSSQFDFINLLFDRPLLLLIVTMLISSPLL
WP_029685069.1:1-454/1-454 DGEDNYQLYMVRPATSSQLNFINLLFDRPLLLLIVTMLISAPLL
CAK9886973.1:1-457/1-457 DSDDSYQLYLIRPANNSQFDFINLLFDRPFLLLIVTMLISSPLL
WP_250332878.1:1-454/1-454 DGEDNYQLYMIRPASSSQLDFVNLLFDRPWLLLLVTMLISTPLL
WP_331122116.1:1-456/1-456 DGEDNYQLYQIRPAGNSQSDFINLMFDRPLLLLIVTMLISIPLL
MDI5822559.1:1-363/1-363 DGEDNYQLYLIRPASSSQSDFINLLFDRPLLLLIVTMLVSSPLL
CAK8738061.1:1-453/1-453 DGEDNYQLYQIRPAGSAQSDFISLLFDRPLLLLIVTMLISIPLL
KMJ05144.1:1-447/1-447 DGEDNYQLYLIRPANSPQSDFINLMFDRPLLLLIVTMLISAPLL
WP_262980282.1:1-466/1-466 DGEDHYQLYLVRPANSPQSDFINLMFDRPLLLLTATMLISAPLL
WP_222159117.1:1-457/1-457 DGEDNYQVYLLRMANSPQSDFINLLLDRPLLLLIVTMLISTPLL
WP_308953884.1:1-393/1-393 DGEDNYQLYLIRPASTSQSDFINLLFDRPLLLLIVTMLVSAPLL
WP_311746338.1:1-452/1-452 DGEDHYQLYLVRPSSSPQSDFINLLFDKPLLLLIFTMLISTPLL
WP_005290989.1:1-457/1-457 DGEDNYQLYLLRPANSPQSDFVNLLFDRPLLLLLVTMLISSPLL
WP_150436050.1:1-456/1-456 DGEDHYQLYLIRPANSPQSDFINLLFDRPLLLLIVTMLISAPLL
WP_136166646.1:1-456/1-456 DGEDNYQLYLIRPASSLQSDFINLLFDRPLLLLIFTMLISSPLL
WP_099120890.1:1-456/1-456 DGEDYYHLYLLRPTNSPQSDFINLMFDRPLLLPAATMLISAPLL
WP_026740871.1:1-456/1-456 DSEDNYLLYLIRPASSPQSDFINLLFDRPLLLLIVTMLISSPLL
WP_059290299.1:1-345/1-345 DGEDNYQLYLIRPASSSQSDFINLLFDRPLLLLIVTMLVSTPLL
WP_057084397.1:1-455/1-455 DGEDSYLMYMLRPASSPQSDFINLLFDRPLLLLIVTMLTSSPLL
WP_079847877.1:1-351/1-351 DGEDNYQLYLIRPASSSQSDFINLLFDRPLLLLIVTMLVSSPLL
WP_038223658.1:1-456/1-456 DGEDHYQLYLIRPAGSPQSDFINLMFDRPLLLPAATMLISAPLL
VDZ81716.1:1-347/1-347 DGEDNYQLYLIRPASSSQSDFINLLFDRPLLLLIVTMLVSSPLL
WP_115458042.1:1-453/1-453 DGEDNYQLYLVRPASSPQSDFINLLFDRPLLLLLVTMLISSPLL
VDZ91286.1:1-354/1-354 DGEDNYQLYLIRPASSSQTDFINLLFDRPLLLLIVTMLLSSPLL
WP_092512122.1:1-458/1-458 DGEDHYQIYLVRAASSPQSDFINLMFDRPFLLPAATMLISAPLL

```
                                     230       240       250       260
MFU0777515.1:233-689/1-457  LWLAWSLAKPARKLKNAADEVAQGNLRQHPELEAGPQEFLAAGA
WP_326971658.1:1-457/1-457  LWLAWSLAKPARKLKNAADEVAQGNLRQHPELEAGPQEFLAAGA
CEC18609.1:1-457/1-457      LWLAWSLAKPARKLKNAADEVAQGNLRQHPELEAGPQEFLAAGA
WP_313815891.1:1-457/1-457  LWLAWSLAKPARKLKNAADEVAQGNLRQHPELEASPQEFLAAGA
WP_219135180.1:1-457/1-457  LWLAWSLAKPARKLKNAADEVAQGNLRQHPELEAGPQEFLAAGA
WP_440481846.1:1-453/1-453  LWLAWSLAKPARKLKNAADEVAQGNLRQHPELEAGPQEFLAAGA
WP_024142286.1:1-451/1-451  LWLAWSLAKPARKLKNAADEVAQGNLRQHPELEAGPQEFLAAGA
WP_162511297.1:1-437/1-437  LWLAWSLAKPARKLKNAADEVAQGNLRQHPELEAGPQEFLAAGA
MCH5758577.1:1-435/1-435    LWLAWSLAKPARKLKNAADEVAQGNLRQHPELEAGPQEFLAAGA
WP_141027719.1:1-431/1-431  LWLAWSLAKPARKLKNAADEVAQGNLRQHPELEAGPQEFLAAGA
WP_000580400.1:1-429/1-429  LWLAWSLAKPARKLKNAADEVAQGNLRQHPELEAGPQEFLAAGA
EJD2174219.1:1-427/1-427    LWLAWSLAKPARKLKNAADEVAQGNLRQHPELEAGPQEFLAAGA
WP_059327478.1:1-415/1-415  LWLAWSLAKPARKLKNAADEVAQGNLRQHPELEAGPQEFLAAGA
WP_447518914.1:1-456/1-456  LWLAWSLAKPARKLKNAADEVAQGNLRQHPELEAGPQEFLAAGA
WP_109010238.1:1-413/1-413  --------------------------------------------
EKT9704796.1:1-483/1-483    LWLAWSLAKPARKLKNAADEVAQGNLRQHPELEAGPQEFLAAGA
MDF2529073.1:214-643/1-430  LWLAWSLAKPARKLKNAADEVAQGNLRQHPELEAGPQEFLAAGT
WP_053276419.1:1-397/1-397  LWLAWSLAKPARKLKNAADEVAQGNLRQHPELEAGPQEFLAAGA
WP_226573558.1:1-457/1-457  LWLAWSLARPARRLKLAADEVAHGDLRQHPELESGPQEFLAAGS
WP_238712356.1:1-457/1-457  LWLAWSLAKPARKLKNAADEVAQGNLRQHPELESGPQEFHAAGA
SUH90468.1:1-388/1-388      LWLAWSLAKPARKLKNAADEVAQGNLRQHPELEAGPQEFLAAGA
WP_465017646.1:1-425/1-425  LWLAWSLAKPARKLKNAADEVAQGNLRQHPELEAGPQEFLAAGA
WP_061799768.1:1-456/1-456  LWLAWSLAKPARKLKNAADDVARGNLKQHPELEAGPQEFLATGA
WP_287148938.1:1-455/1-455  LWLAWSLAKPARKLKNAADEVARGNLKQHPELEAGPQEFLATGA
WP_009637716.1:1-456/1-456  LWLAWSLAKPARQLKNAADDVARGNLKQHPELESGPQEFLATGV
WP_087637565.1:1-421/1-421  LWLAWSLAKPARKLKNAADEVAQGNLRQHPELEAGPQEFLAAGA
WP_075183282.1:1-454/1-454  LWLAWSLAKPARKLKHAADEVAQGNLRQHPELESGPQEFLAAGA
WP_011411993.1:1-453/1-453  LWLAWSLAKPARKLKHAADEVARGNLRQHPELEAGPQEFLATGV
WP_200547474.1:1-454/1-454  LWLAWSLAKPARKLKHAADDVAAGNLRQRPELEAGPQEFLAAGA
MDF7679492.1:1-457/1-457    LWLAWSLAKPARKLKNAADEVAQGNLRQHPELEAGPQEFVATGA
WP_275770795.1:1-454/1-454  LWLAWSLARPARKLKYAADEVASGNLRQHPELESGPQEFLAAGS
WP_130994546.1:1-456/1-456  LWLAWSLASPARKLKNAADDVASGNLKQHPELEAGPQEFLATGA
WP_038244702.1:1-454/1-454  WLAWSLAKPARKLKNAADDVARGNLKQHPELESGPQEFLATGAS
MHO1689840.1:1-440/1-440    LWLAWSLAKPARKLKNAADEVAQGNLRQHPELESGPQEFLAAGA
WP_029685069.1:1-454/1-454  LWLAWSLAKPARKLKHAADEVAIGNLRQHPELESGPQEFIAAGA
CAK9886973.1:1-457/1-457    LWLAWSLAKPARKLKYAADEVAAGNLRQHPELEKGTQEFIAAGA
WP_250332878.1:1-454/1-454  LWLAWSLAKPARKLKYAADEVARGNLRQHPELESGPQEFLAAGA
WP_331122116.1:1-456/1-456  LWLAWSLAKPARKLKHAADEVARGNLRQHPELESGPQEFLATGV
MDI5822559.1:1-363/1-363    LWLAWSLAKPARKLKNAADEVAQGNLRQHPELEAGPQEFLAAGA
CAK8738061.1:1-453/1-453    LWLAWSLAKPARKLKHAADEVARGNLRQHPELEAGPQEFLATGV
KMJ05144.1:1-447/1-447      LWLAWSLAKPARKLKNAADDVARGNLKQHPELEAGPQEFLATGA
WP_262980282.1:1-466/1-466  LWLAWSLAKPARKLKNAADDVAKGNLRQHPELEAGPQEFLAAGN
WP_222159117.1:1-457/1-457  LWLAWSLAKPARKLKIAADEVAQGNLRQHPELEAGPQEFLATGV
WP_308953884.1:1-393/1-393  LWLAWSLAKPARKLKNAADEVAQGNLRQHPELEAGPQEFLAAGA
WP_311746338.1:1-452/1-452  VWLSWSLAKPARQLKNAADDVAKGNLRPHPELETGPQEFLAAGT
WP_005290989.1:1-457/1-457  LWLAWSLASPARKLKMAADEVASGNLRQHPELESGPQEFLATGV
WP_150436050.1:1-456/1-456  LWLAWSLAKPARKLKNAADDVARGNLRQHPELESGPQEFLATGA
WP_136166646.1:1-456/1-456  LWLAWSLAKPARKLKYAADEVARGSLRQHPELEAGPQEFLATGV
WP_099120890.1:1-456/1-456  LWLAWSLARPARKLKNAADQVAKGNLKQHPELESGPQEFLAAGS
WP_026740871.1:1-456/1-456  LWLAWSLAKPARKLKIAADEVARGNLRQHPELESGPHEFRATGA
WP_059290299.1:1-345/1-345  LWLAWSLAKPARKLKNAADEVAQGNLRQHPELEAGPQEFLAAGA
WP_057084397.1:1-455/1-455  LWLAWSLAKPARKLKNAADEVARGNLKQHPELESGPQEFRATGS
WP_079847877.1:1-351/1-351  LWLAWSLAKPARKLKNAADEVAQGNLRQHPELEAGPQEFLAAGA
WP_038223658.1:1-456/1-456  LWLAWSLAKPARKLKNAADQVAKGNLRPHPELESGPQEFLAAGS
VDZ81716.1:1-347/1-347      LWLAWSLAKPARKLKNAADEVAQGNLRQHPELEAGPQEFLAAGA
WP_115458042.1:1-453/1-453  LWLAWSLAKPARKLKNAADDVAKGNLRQHPELESGPQEFLAAGA
VDZ91286.1:1-354/1-354      LWLAWSLAKPARKLKNAADEVAQGNLRQHPELEAGPQEFLAAGA
WP_092512122.1:1-458/1-458  LWLAWSLAKPARKLKNAADDVARGNLRQHPELESGPQEFLATGS
```

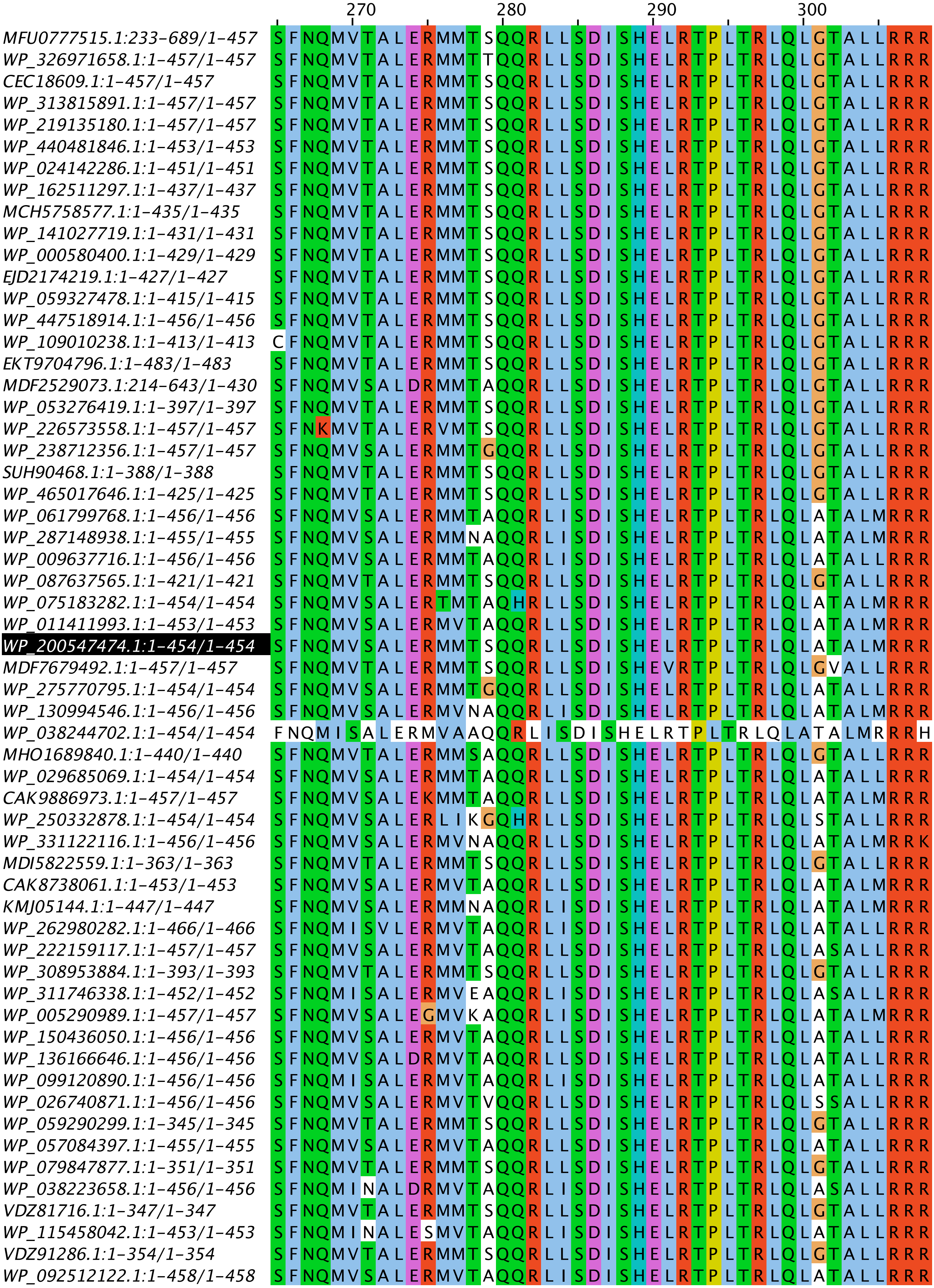

270 280 290 300
MFU0777515.1:233-689/1-457 SFNQMVTALERMMTSQQRLLSDISHELRTPLTRLQLGTALLRRR
WP_326971658.1:1-457/1-457 SFNQMVTALERMMTTQQRLLSDISHELRTPLTRLQLGTALLRRR
CEC18609.1:1-457/1-457 SFNQMVTALERMMTSQQRLLSDISHELRTPLTRLQLGTALLRRR
WP_313815891.1:1-457/1-457 SFNQMVTALERMMTSQQRLLSDISHELRTPLTRLQLGTALLRRR
WP_219135180.1:1-457/1-457 SFNQMVTALERMMTSQQRLLSDISHELRTPLTRLQLGTALLRRR
WP_440481846.1:1-453/1-453 SFNQMVTALERMMTSQQRLLSDISHELRTPLTRLQLGTALLRRR
WP_024142286.1:1-451/1-451 SFNQMVTALERMMTSQQRLLSDISHELRTPLTRLQLGTALLRRR
WP_162511297.1:1-437/1-437 SFNQMVTALERMMTSQQRLLSDISHELRTPLTRLQLGTALLRRR
MCH5758577.1:1-435/1-435 SFNQMVTALERMMTSQQRLLSDISHELRTPLTRLQLGTALLRRR
WP_141027719.1:1-431/1-431 SFNQMVTALERMMTSQQRLLSDISHELRTPLTRLQLGTALLRRR
WP_000580400.1:1-429/1-429 SFNQMVTALERMMTSQQRLLSDISHELRTPLTRLQLGTALLRRR
EJD2174219.1:1-427/1-427 SFNQMVTALERMMTSQQRLLSDISHELRTPLTRLQLGTALLRRR
WP_059327478.1:1-415/1-415 SFNQMVTALERMMTSQQRLLSDISHELRTPLTRLQLGTALLRRR
WP_447518914.1:1-456/1-456 SFNQMVTALERMMTSQQRLLSDISHELRTPLTRLQLGTALLRRR
WP_109010238.1:1-413/1-413 CFNQMVTALERMMTSQQRLLSDISHELRTPLTRLQLGTALLRRR
EKT9704796.1:1-483/1-483 SFNQMVTALERMMTSQQRLLSDISHELRTPLTRLQLGTALLRRR
MDF2529073.1:214-643/1-430 SFNQMVSALDRMMTAQQRLLSDISHELRTPLTRLQLGTALLRRR
WP_053276419.1:1-397/1-397 SFNQMVTALERMMTSQQRLLSDISHELRTPLTRLQLGTALLRRR
WP_226573558.1:1-457/1-457 SFNKMVTALERVMTSQQRLLSDISHELRTPLTRLQLGTALLRRR
WP_238712356.1:1-457/1-457 SFNQMVSALERMMTGQQRLLSDISHELRTPLTRLQLGTALLRRR
SUH90468.1:1-388/1-388 SFNQMVTALERMMTSQQRLLSDISHELRTPLTRLQLGTALLRRR
WP_465017646.1:1-425/1-425 SFNQMVTALERMMTSQQRLLSDISHELRTPLTRLQLGTALLRRR
WP_061799768.1:1-456/1-456 SFNQMVSALERMMTAQQRLISDISHELRTPLTRLQLATALMRRR
WP_287148938.1:1-455/1-455 SFNQMVSALERMMNAQQRLISDISHELRTPLTRLQLATALMRRR
WP_009637716.1:1-456/1-456 SFNQMVSALERMMTAQQRLISDISHELRTPLTRLQLATALLRRR
WP_087637565.1:1-421/1-421 SFNQMVTALERMMTSQQRLLSDISHELRTPLTRLQLGTALLRRR
WP_075183282.1:1-454/1-454 SFNQMVSALERTMTAQHRLLSDISHELRTPLTRLQLATALMRRR
WP_011411993.1:1-453/1-453 SFNQMVSALERMVTAQQRLLSDISHELRTPLTRLQLATALMRRR
WP_200547474.1:1-454/1-454 SFNQMVSALERMMTSQQRLLSDISHELRTPLTRLQLATALMRRR
MDF7679492.1:1-457/1-457 SFNQMVTALERMMTSQQRLLSDISHEVRTPLTRLQLGVALLRRR
WP_275770795.1:1-454/1-454 SFNQMVSALERMMTGQQRLLSDISHELRTPLTRLQLATALLRRR
WP_130994546.1:1-456/1-456 SFNQMVSALERMVNAQQRLISDISHELRTPLTRLQLATALMRRR
WP_038244702.1:1-454/1-454 FNQMISALERMVAAQQRLISDISHELRTPLTRLQLATALMRRRH
MHO1689840.1:1-440/1-440 SFNQMVTALERMMSAQQRLLSDISHELRTPLTRLQLGTALLRRR
WP_029685069.1:1-454/1-454 SFNQMVSALERMMTAQQRLLSDISHELRTPLTRLQLATALLRRR
CAK9886973.1:1-457/1-457 SFNQMVSALEKMMTAQQRLLSDISHELRTPLTRLQLATALMRRR
WP_250332878.1:1-454/1-454 SFNQMVSALERLIKGQHRLLSDISHELRTPLTRLQLSTALLRRR
WP_331122116.1:1-456/1-456 SFNQMVSALERMVNAQQRLLSDISHELRTPLTRLQLATALMRRK
MDI5822559.1:1-363/1-363 SFNQMVTALERMMTSQQRLLSDISHELRTPLTRLQLGTALLRRR
CAK8738061.1:1-453/1-453 SFNQMVSALERMVTAQQRLLSDISHELRTPLTRLQLATALMRRR
KMJ05144.1:1-447/1-447 SFNQMVSALERMMNAQQRLISDISHELRTPLTRLQLATALMRRR
WP_262980282.1:1-466/1-466 SFNQMISVLERMVTAQQRLISDISHELRTPLTRLQLATALLRRR
WP_222159117.1:1-457/1-457 SFNQMVSALERMVTAQQRLLSDISHELRTPLTRLQLASALLRRR
WP_308953884.1:1-393/1-393 SFNQMVTALERMMTSQQRLLSDISHELRTPLTRLQLGTALLRRR
WP_311746338.1:1-452/1-452 SFNQMISALERMVEAQQRLISDISHELRTPLTRLQLASALLRRR
WP_005290989.1:1-457/1-457 SFNQMVSALEGMVKAQQRLISDISHELRTPLTRLQLATALMRRR
WP_150436050.1:1-456/1-456 SFNQMVSALERMVTAQQRLLSDISHELRTPLTRLQLATALLRRR
WP_136166646.1:1-456/1-456 SFNQMVSALDRMVTAQQRLLSDISHELRTPLTRLQLATALLRRR
WP_099120890.1:1-456/1-456 SFNQMISALERMVTAQQRLISDISHELRTPLTRLQLATALLRRR
WP_026740871.1:1-456/1-456 SFNQMVSALERMVTVQQRLLSDISHELRTPLTRLQLSSALLRRR
WP_059290299.1:1-345/1-345 SFNQMVTALERMMTSQQRLLSDISHELRTPLTRLQLGTALLRRR
WP_057084397.1:1-455/1-455 SFNQMVSALERMVTAQQRLLSDISHELRTPLTRLQLATALLRRR
WP_079847877.1:1-351/1-351 SFNQMVTALERMMTSQQRLLSDISHELRTPLTRLQLGTALLRRR
WP_038223658.1:1-456/1-456 SFNQMINALDRMVTAQQRLISDISHELRTPLTRLQLASALLRRR
VDZ81716.1:1-347/1-347 SFNQMVTALERMMTSQQRLLSDISHELRTPLTRLQLGTALLRRR
WP_115458042.1:1-453/1-453 SFNQMINALESMVTAQQRLISDISHELRTPLTRLQLATALLRRR
VDZ91286.1:1-354/1-354 SFNQMVTALERMMTSQQRLLSDISHELRTPLTRLQLGTALLRRR
WP_092512122.1:1-458/1-458 SFNQMVSALERMVTAQQRLISDISHELRTPLTRLQLATALLRRR

```
                             310       320       330       340       350
MFU0777515.1:233-689/1-457  SGESKELERIETEAHRLDSMINDLLVMSRNQQK----NALVSET
WP_326971658.1:1-457/1-457  SGESKELERIETEAHRLDSMINDLLVMSRNQQK----NALVSET
CEC18609.1:1-457/1-457      GGESKELERIETEAQRLDSMINDLLVMSRNQQK----NALVSET
WP_313815891.1:1-457/1-457  GGESKELERIETEAQRLDSMINDLLVMSRNQQK----NALVSET
WP_219135180.1:1-457/1-457  GGESKELERIETEAQRLDSMINDLLVMSRNQQK----NALVSET
WP_440481846.1:1-453/1-453  GGESKELERIETEAQRLDSMINDLLVMSRNQQK----NALVSET
WP_024142286.1:1-451/1-451  GGESKELERIETEAQRLDSMINDLLVMSRNQQK----NALVSET
WP_162511297.1:1-437/1-437  SGESKELERIETEAQRLDSMINDLLVMSRNQQK----NALVSET
MCH5758577.1:1-435/1-435    GGESKELERIETEAQRLDSMINDLLVMSRNQQK----NALVSET
WP_141027719.1:1-431/1-431  GGESKELERIETEAQRLDSMINDLLVMSRNQQK----NALVSET
WP_000580400.1:1-429/1-429  GGESKELERIETEAQRLDSMINDLLVMSRNQQK----NALVSET
EJD2174219.1:1-427/1-427    GGESKELERIETEAQRLDSMINDLLVMSRNQQK----NALVSET
WP_059327478.1:1-415/1-415  SGESKELERIETEAQRLDSMINDLLVMSRNQQK----NALVSET
WP_447518914.1:1-456/1-456  SGESKELERIETEAHRLDSMINDLLVVSRNQAK----NALVSET
WP_109010238.1:1-413/1-413  SGESKELERIETEAQRLDSMINDLLVMSRNQQK----NALVSET
EKT9704796.1:1-483/1-483    SGESKELERIETEAHRLDSMINDLLVMSRNQAK----NALVSET
MDF2529073.1:214-643/1-430  SGESKELERIETEAHRLDSMINDLLVMSRNQQK----NALVSET
WP_053276419.1:1-397/1-397  SGESKELERIETEAQRLDSMINDLLVMSRNQQKNAQKNALVSET
WP_226573558.1:1-457/1-457  AGESKELERIEMEAQRLDSMINDLLVMSRNQQK----NALVSET
WP_238712356.1:1-457/1-457  SGESKELERIETEAQRLDSMINDLLVMSRTQQK----NALVSET
SUH90468.1:1-388/1-388      GGESKELERIETEAQRLDSMINDLLVMSRNQQK----NALVSET
WP_465017646.1:1-425/1-425  SGESKELERIETEAQRLDSMINDLLVMSRNQQK----NALVSET
WP_061799768.1:1-456/1-456  HGEGHELARIETEAQRLDSMINDLLVLSRGQQK----SELAREQ
WP_287148938.1:1-455/1-455  HGEGHELARIETEAQRLDSMINDLLALSRGQQK----SELAREQ
WP_009637716.1:1-456/1-456  HGEGKELQRIEMEAQRLDGMINDLLVLSRSQHK----NELTREQ
WP_087637565.1:1-421/1-421  SGESKELERIETEAHRLDSMINDLLVMSRNQAK----NALVSET
WP_075183282.1:1-454/1-454  HGEGKELERIETEAQRLDGMINDLLALSRNQHK----NALVSES
WP_011411993.1:1-453/1-453  HGEGHELTRIETEAQRLDSMINDLLVLSRNQHK----NELSREV
WP_200547474.1:1-454/1-454  HGEAKELERIEMEAQRLDGMINDLLVLSRTQHK----NALVSEA
MDF7679492.1:1-457/1-457    SGESNELERIGTEAQRLDSMINDLLVMSRNQAS----SALMSKT
WP_275770795.1:1-454/1-454  QGEGKELGRIEMEAQRLDGMINDLLVLSRTQHK----NALVSEA
WP_130994546.1:1-456/1-456  HGEYNELSRIEMEAHRLDSMINDLLALSRNQHK----TELEREH
WP_038244702.1:1-454/1-454  GEGKELERIEMEAHRLDSMINDLLVLSRSQHK----NELLREPI
MHO1689840.1:1-440/1-440    NGESKELERIETEAQRLDGMITELLVMSRNQQK----NVLVSET
WP_029685069.1:1-454/1-454  SGESKELERIETEARRLDGMINDLLVLSRTQHN----NALVSEA
CAK9886973.1:1-457/1-457    QGETKELERIEMEAQRLDGMINDLLVLSRTQHN----NALVSEA
WP_250332878.1:1-454/1-454  AGESKELERIETEAQRLDGMINDLLDLSRTQHK----NALISEV
WP_331122116.1:1-456/1-456  HGEGHELARIETEAQRLDSMINDLLVLSRNQHK----NELTREY
MDI5822559.1:1-363/1-363    GGESKELERIETEAQRLDSMINDLLVMSRNQQK----NALVSET
CAK8738061.1:1-453/1-453    HGEGHELARIETEAQRLDSMINDLLVLSRNQHK----NELSREV
KMJ05144.1:1-447/1-447      HGEGHELARIETEAQRLDSMINDLLALSRGQQK----GELAREQ
WP_262980282.1:1-466/1-466  HGENKELERIETEAQRLDSMINDLLVLSRSQHK----NELLREN
WP_222159117.1:1-457/1-457  QGENNELNRIETETQRLDSMINDLLVLSRNQHK----NELGREY
WP_308953884.1:1-393/1-393  SGESKELERIETEAHRLDSMINDLLVMSRNQAK----NALVSET
WP_311746338.1:1-452/1-452  SGESKELERIETETQRLDGMINDLLVLSRNQYK----NELLRET
WP_005290989.1:1-457/1-457  HGEYSELARIETEAQRLDSMINDLLALSRNQHK----TELDREP
WP_150436050.1:1-456/1-456  QGEGHELARIETETQRLDSMINDLLVLSRTQHK----NELFREP
WP_136166646.1:1-456/1-456  QGEGHELARIETETQRLDGMINDLLVLSRNQHK----NELTREF
WP_099120890.1:1-456/1-456  HGESKELERIETEAQLLDSMINDLLVLSRNQHK----NELLREN
WP_026740871.1:1-456/1-456  QGESNELTRIETETQRLDSMIGDLLVLSRNQHK----NELHREP
WP_059290299.1:1-345/1-345  SGESKELERIETEAQRLDSMINDLLVMSRNQQK----NALVSET
WP_057084397.1:1-455/1-455  QGEGNELNRIETETQRLDGMINDLLVLSRNQHK----HELSREE
WP_079847877.1:1-351/1-351  GGESKELERIETEAQRLDSMINDLLVMSRNQQK----NALVSET
WP_038223658.1:1-456/1-456  HGESKELQRIETETQRLDEMINDLLVLSRNQHK----NELLREN
VDZ81716.1:1-347/1-347      SGESKELERIETEAQRLDSMINDLLVMSRNQQK----NALVSET
WP_115458042.1:1-453/1-453  HGEFNELTRIETESSRLDGMINDLLTLSRNQHK----NDLERVI
VDZ91286.1:1-354/1-354      SGESKELERIEMEAHRLDSMINDLLVMSRNQQK----NALVSET
WP_092512122.1:1-458/1-458  HGESKELERIETETQRLDGMINDLLVLSRNQHK----NELLREN
```

```
                                  360       370       380       390
MFU0777515.1:233-689/1-457  VKANQLWGEVLDNAAFEAEQMGKSLTVNFPPGPWPLYGNPNALE
WP_326971658.1:1-457/1-457  VKANQLWGEVLDNAAFEAEQMGKSLTVNFPPGPWPLYGNPNALE
CEC18609.1:1-457/1-457      MKANQLWGEVLDNAAFEAEQMGKSLTVNYPPGPWPLYGNPNALE
WP_313815891.1:1-457/1-457  MKANQLWGEVLDNAAFEAEQMGKSLTVNYPPGPWPLYGNPNALE
WP_219135180.1:1-457/1-457  MKANQLWGEVLDNAAFEAEQMGKSLTVNYPPGPWPLYGNPNALE
WP_440481846.1:1-453/1-453  MKANQLWGEVLDNAAFEAEQMGKSLTVNYPPGPWPLYGNPNAL-
WP_024142286.1:1-451/1-451  MKANQLWGEVLDNAAFEAEQMGKSLTVNYPPGPWPLYGNPNALE
WP_162511297.1:1-437/1-437  LKANQLWGEVLDNAAFEAEQMGKSFSVNFPPGPWPLYGNPNALE
MCH5758577.1:1-435/1-435    MKANQLWGEVLDNAAFEAEQMGKSLTVNYPPGPWPLYGNPNALE
WP_141027719.1:1-431/1-431  MKANQLWGEVLDNAAFEAEQMGKSLTVNYPPGPWPLYGNPNALE
WP_000580400.1:1-429/1-429  MKANQLWGEVLDNAAFEAEQMGKSLTVNYPPGPWPLYGNPNALE
EJD2174219.1:1-427/1-427    MKANQLWGEVLDNAAFEAEQMGKSLTVNYPPGPWPLYGNPNALE
WP_059327478.1:1-415/1-415  IKANQLWSEVLDNAAFEAEQMGKSLTVNFPPGPWPLYGNPNALE
WP_447518914.1:1-456/1-456  VKANQLWNEVLDNAAFEAEQMGKSFTVEYPPGPWPLYGNPNALE
WP_109010238.1:1-413/1-413  IKANQLWSEVLDNAAFEAEQMGKSLTVNFPPGPWPLYGNPNALE
EKT9704796.1:1-483/1-483    VKANQLWNEVLDNAAFEAEQMGKSFTVEYPPGPWPLYGNPNALE
MDF2529073.1:214-643/1-430  VKANHLWHEVLDNAAFEAEQMGKSFTVNFPPGPWPLYGNPNTLE
WP_053276419.1:1-397/1-397  IKANQLWSEVLDNAAFEAEQMGKSLTVNFPPGPWPLYGNPNALE
WP_226573558.1:1-457/1-457  MKANQIWSEVLDNAAFEAEQMGKSLEVTYPPGPWLLYGNPNALE
WP_238712356.1:1-457/1-457  LKANQLWSEMLDNAVFEAEQKGKTLEITYPPGPWLLYGNPNALE
SUH90468.1:1-388/1-388      MKANQLWGEVLDNAAFEAEQMGKSLTVNYPPGPWPLYGNPNALE
WP_465017646.1:1-425/1-425  IKANQLWSEVLDNAAFEAEQMGKSLTVNFPPGPWPLYGNPNALE
WP_061799768.1:1-456/1-456  LKANELWADVLDNASFEAEQMGKQLEVTSPPGSWTLFGNAGALD
WP_287148938.1:1-455/1-455  LKANELWADVLDNARFEAEQMGKQLEITAPPGPWTLFGNASALD
WP_009637716.1:1-456/1-456  LKANELWADVIDNAQFEAEQVGKTLEVTAPPGPWRLIGNPNALD
WP_087637565.1:1-421/1-421  VKANQLWNEVLDNAAFEAEQMGKSFTVEYPPGPWPLYGNPNALE
WP_075183282.1:1-454/1-454  LKANQLWQEVLDDAKFEAEQMGKTLEVPYPPGPWPLYGNPNALE
WP_011411993.1:1-453/1-453  LKANDLWSDVLNDATFEAEQMGKSLEVTSPPGNWTLLGNPSALD
WP_200547474.1:1-454/1-454  IKANHLWSDVLEDAKFEAEQMGKSLEVPYPPGPWPLYGNPSTLD
MDF7679492.1:1-457/1-457    IKASQLWEEVLDNAAFEAEQVGKLFTVAYPPAPWPLYGNANTLE
WP_275770795.1:1-454/1-454  MKANQLWNGVLEDARFEAEQMGKKMDIPYPPGPWPLYGNPHALE
WP_130994546.1:1-456/1-456  LKADELWDDVLDNAKFEAEQVGKTLEIISPPGPWPLFGSHAALD
WP_038244702.1:1-454/1-454  KANELWSDVLENAQFEAEQVDKTLEITSPPGQWTLFGNPAALDS
MHO1689840.1:1-440/1-440    MKANQIWSEVLDNAAFEAEQMGKSLEVTYPPGPWLMYGDPHSLK
WP_029685069.1:1-454/1-454  MKANILWGGVLEDARFEAEQMGKKMDIPYPPGPWPLYGNPHALE
CAK9886973.1:1-457/1-457    IKANHLWSGVLDDARFEAEQMGKTLEVPYPPGPWPLYGNPAALE
WP_250332878.1:1-454/1-454  LRANQLWKDVIDDARFEAEQMGKKMDIPYPPGAWPLYGNPHALE
WP_331122116.1:1-456/1-456  VTAGDLWSDVLDDAKFEAEQMGKTLLIASPPGNWMLVCNPAALD
MDI5822559.1:1-363/1-363    MKANQLWGEVLDNAAFEAEQMGKSLTVNYPPGPWPLYGNPNALE
CAK8738061.1:1-453/1-453    LKANDLWSDVLSDAQFEAEQIGKSLELTSPPGNWTLMGNPSALD
KMJ05144.1:1-447/1-447      LKANELWADVLDNARFEAEQMGKQLEIAAPPGPWTLFGNASALD
WP_262980282.1:1-466/1-466  IKMTDLWNDILDNARFEAEQMDKTLEVTLPPSSWAIYCNPLALS
WP_222159117.1:1-457/1-457  IRADELWGDVLDDARFEAEQMGKTLDVPYPPGPWPLFGNRSALE
WP_308953884.1:1-393/1-393  VKANQLWGEVLDNAAFEAEQMGKSFTVEYPPGPWPLYGNPNALE
WP_311746338.1:1-452/1-452  VKSNELWDDILDNAKFEAEQSNKTLQVTTPPGAWPIYCNPYSLA
WP_005290989.1:1-457/1-457  LRADELWSDVLDNARFEAEQRGKKLEVPTPPGPWPLFGSHAALD
WP_150436050.1:1-456/1-456  LKADELWSDVLDDAGFEAEQMGKVLHVTSPPGPWTILGNPAALD
WP_136166646.1:1-456/1-456  IRADELWGDVLDDARFEAEQMGKTLEVPYPPGPWTLYGNPAALD
WP_099120890.1:1-456/1-456  IKANKIWNDILENAKFEVEQMHKTLDIVSPPGPWIIYCNPAVLG
WP_026740871.1:1-456/1-456  LKADELWSDVLDDASFEAEQMGKTLDVLSPPGPWLLFGNPSALD
WP_059290299.1:1-345/1-345  IKANQLWSEVLDNAAFEAEQMGKSLTVNFPPGPWPLYGNPNALE
WP_057084397.1:1-455/1-455  LQADELWNDVLDDARFEAEQMGKTLEVLSPPGPWPLFGNPTALD
WP_079847877.1:1-351/1-351  MKANQLWGEVLDNAAFEAEQMGKSLTVNYPPGPWPLYGNPNALE
WP_038223658.1:1-456/1-456  IKANDIWHDILENAKFEVEQMNKTLDIVSPPGSWVIYCNPAVLG
VDZ81716.1:1-347/1-347      MKANQLWGEVLDNAAFEAEQMGKSLTVNYPPGPWPLYGNPNALE
WP_115458042.1:1-453/1-453  LKADKLWADVLDNAKFEAEQMGKTLTVTKPAGSWALLGNPGALD
VDZ91286.1:1-354/1-354      VKANHLWHEVLDNAAFEAEQMGKSFTVNFPPGPWPLYGNPNTLE
WP_092512122.1:1-458/1-458  IKACDIWHDILDNAKFEAEQMNKKLDIVSPPKNWVVYCNPSALG
```

```
                               400       410       420       430
MFU0777515.1:233-689/1-457  SALENIVRNALRYSHTQIEVGFAVDIDGITITVDDDGPGVSPED
WP_326971658.1:1-457/1-457  SALENIVRNALRYSHTKIEVGFAVDIDGITITVDDDGPGVSPED
CEC18609.1:1-457/1-457      SALENIVRNALRYSHTKIEVGFSVDKDGITITVDDDGPGVSPED
WP_313815891.1:1-457/1-457  SALENIVRNALRYSHTKIKVGFSVDKDGITITVDDDGPGVSPED
WP_219135180.1:1-457/1-457  SALENIVRNALRYSHTKIEVGFSVDKDGITITVDDDGPGVSPED
WP_440481846.1:1-453/1-453  ---ENIVRNALRYSHTKIEVGFSVDKDGITITVDDDGPGVSPED
WP_024142286.1:1-451/1-451  SALENIVRNALRYSHTKIEVGFSVDKDGITITVDDDGPGVSPED
WP_162511297.1:1-437/1-437  SALENIVRNALRYSHTKIEVGFAVDKDGITITVDDDGPGVSPED
MCH5758577.1:1-435/1-435    SALENIVRNALRYSHTKIEVGFSVDKDGITITVDDDGPGVSPED
WP_141027719.1:1-431/1-431  SALENIVRNALRYSHTKIEVGFSVDKDGITITVDDDGPGVSPED
WP_000580400.1:1-429/1-429  SALENIVRNALRYSHTKIEVGFSVDKDGITITVDDDGPGVSPED
EJD2174219.1:1-427/1-427    SALENIVRNALRYSHTKIEVGFSVDKDGITITVDDDGPGVSPED
WP_059327478.1:1-415/1-415  SALENIVRNALRYSHTKIEVGFAVDKDGITITVDDDGPGVSPED
WP_447518914.1:1-456/1-456  SALENIVRNALRYSHTKISVSFSVDKDGITVNVDDDGPGVSPED
WP_109010238.1:1-413/1-413  SALENIVRNALRYSHTKIEVGFAVDKDGITITVDDDGPGVSPED
EKT9704796.1:1-483/1-483    SALENIVRNALRYSHTKISVSFSVDKDGITVNVDDDGPGVSPED
MDF2529073.1:214-643/1-430  SALENIVRNALRYSHTKIEVAFSVDKDGITIIVDDDGPGVSPED
WP_053276419.1:1-397/1-397  SALENIVRNALRYSHTKIEVGFAVDKDGITITVDDDGPGVSP--
WP_226573558.1:1-457/1-457  SALENIVRNALRYSHTHIAVNFSVDNQGITVTVDDDGPGVSPED
WP_238712356.1:1-457/1-457  SALENIVRNALRYSHTRIAVNFSVDKQGVTVTVDDDGPGVSAED
SUH90468.1:1-388/1-388      SALENIVRNALRYSHTKIEVGFSVDKDGITITVDDDG-------
WP_465017646.1:1-425/1-425  SALENIVRNALRYSNTKIEVGFAVDKDGITITVDDDGPGVSPED
WP_061799768.1:1-456/1-456  SALENIVRNALRYSHTRIAVAFSADNQGVTIVVDDDGPGVSAED
WP_287148938.1:1-455/1-455  SALENIVRNALRYSHTRIAVAFSADNQGVTIQVDDDGPGVSAED
WP_009637716.1:1-456/1-456  SALENIVRNALRYSHQHIALNFTADSDGVTIMVDDDGPGVSEED
WP_087637565.1:1-421/1-421  SALENIVRNALRYSHTKISVSFSVDKDGITVNVDDDGPGVSPED
WP_075183282.1:1-454/1-454  SAVENIIRNALRYSWSRIQVSFSVDNQGMTLHVDDDGPGVSPED
WP_011411993.1:1-453/1-453  SALENIVRNALRYSHQRITVGFSADQQGITITVDDDGPGVSEDD
WP_200547474.1:1-454/1-454  SALENIVRNALRYSHSKISVSFSVDKKGVTVHVDDDGPGVSPED
MDF7679492.1:1-457/1-457    SALENIIRNALRYSHNRIEVSFSVDKSGITVNVDDDGPGVSKED
WP_275770795.1:1-454/1-454  SALENIVRNALRYSHTHISVSFSVDISGITVHVDDDGPGVSPED
WP_130994546.1:1-456/1-456  SAVENIVRNALRYSHHQIAVTFSCDNQGITIHVDDDGPGVAPED
WP_038244702.1:1-454/1-454  ALENIVRNALRYSHHHIAVAFSADNQGITITVDDDGPGVSPEDR
MHO1689840.1:1-440/1-440    SALENIVRNALRYSHVKIAVNFSVDNQGITITVDDDGPGVSPED
WP_029685069.1:1-454/1-454  SALENIIRNALRYSHSHISVAFSVDRSGITVHVDDDGPGVSAED
CAK9886973.1:1-457/1-457    SALENIVRNALRYSHSHIMVSFSVDNSGITIHVDDDGPGISEED
WP_250332878.1:1-454/1-454  SAVENIIRNALRYSHSAISISFSVDRTGLTLHVDDDGPGVDPHD
WP_331122116.1:1-456/1-456  SALENVVRNALRYSNQQISVTFTADAQGVTIIVDDDGPGVSAED
MDI5822559.1:1-363/1-363    SALENIVRNALRYSHTKIEVGFSVDKDGITITVDDDGPGVSPED
CAK8738061.1:1-453/1-453    SALENIVRNALRYSHQRISVGFSADQQGITITVDDDGPGVSEDD
KMJ05144.1:1-447/1-447      SALENIVRNALRYSHTRIAVAFSADNQGVTIQVDDDGPGVSAED
WP_262980282.1:1-466/1-466  SAFENIVRNALRYSHHHIAVVFHTDNQGITITVDDDGPGVNPED
WP_222159117.1:1-457/1-457  SAFENVVRNALRYSNTHISVAFAVDNQGITINVDDDGPGVNPED
WP_308953884.1:1-393/1-393  SALENIVRNALRYSHTKISVSFSVDKDGITVNVDDDGPGVSLED
WP_311746338.1:1-452/1-452  SAFENIVRNALRYSNSRIEVAFTEQNQGITIIVDDDGPGVSPED
WP_005290989.1:1-457/1-457  SAFENIVRNALRYSNSHIVIHFSCDKQGITIHVDDDGPGVAPQD
WP_150436050.1:1-456/1-456  SALENVVRNALRYSNHTISVAFTTDSQGVTITVDDDGPGVSAED
WP_136166646.1:1-456/1-456  SALENIVRNALRYSHHHIEVAFSVDNQGITIKVDDDGPGVSPED
WP_099120890.1:1-456/1-456  SALENIVRNALRYSKSHIAVAFKADNHGVTITVDDDGPGVSPED
WP_026740871.1:1-456/1-456  SALENVVRNALRYSRTHIEVSFSVDGQGVTILVGDDGPGVSPED
WP_059290299.1:1-345/1-345  SALENIVRNALRYSNTKIEVGFAVDKDGITITVDDDGPGVSPED
WP_057084397.1:1-455/1-455  SALENVVRNALRYSHSRIAVSFSVDAQGVTIVVGDDGPGVSPED
WP_079847877.1:1-351/1-351  --------------------------------------------
WP_038223658.1:1-456/1-456  SALENIVRNALRYSSSHIAVAFKADNHGVTITVDDDGPGVSPED
VDZ81716.1:1-347/1-347      SALENIVRNALRYSHTKIEVGFSVDKDGITITVDDDGPGVSPED
WP_115458042.1:1-453/1-453  SAFENIVRNALRYSHNQIAISFSNDNHGVLIHVDDDGPGVAPED
VDZ91286.1:1-354/1-354      SAL-----------------------------------------
WP_092512122.1:1-458/1-458  SALENIVRNALRYSSSHIAVAFKADSQGVTITVDDDGPGVSPED
```

```
                                    450       460       470       480
MFU0777515.1:233-689/1-457  REQIFRPFYRTDEARDRESGGTGLGLAIVETAIQQHRGWVKAED
WP_326971658.1:1-457/1-457  REQIFRPFYRTDEARDRESGGTGLGLAIVETAIQQHRGWVKAED
CEC18609.1:1-457/1-457      REQIFRPFYRTDEARDRESGGTGLGLAIVESAMQQHRGWVKADD
WP_313815891.1:1-457/1-457  REQIFRPFYRTDEARDRESGGTGLGLAIVESAMQQHRGWVKADD
WP_219135180.1:1-457/1-457  REQIFRPFYRTDEARDRESGGTGLGLAIVESAMQQHRGWVKADD
WP_440481846.1:1-453/1-453  REQIFRPFYRTDEARDRESGGTGLGLAIVESAMQQHRGWVKADD
WP_024142286.1:1-451/1-451  REQIFRPFYRTDEARDRESGGTGLGLAIVESAMQQHRGWVKADD
WP_162511297.1:1-437/1-437  REQIFRPFYRTDEARDRESGGTGLGLAIVETAIQQHRGWGKA--
MCH5758577.1:1-435/1-435    REQIFRPFYRTDEARDRESGGTGLGLAIVESAMQQHRGWV----
WP_141027719.1:1-431/1-431  REQIFRPFYRTDEARDRESGGTGLGLAIVESAMQQQ--------
WP_000580400.1:1-429/1-429  REQIFRPFYRTDEARDRESGGTGLGLAIVESAMQ----------
EJD2174219.1:1-427/1-427    REQIFRPFYRTDEARDRESGGTGLGLAIVESA------------
WP_059327478.1:1-415/1-415  REQIFRPFYRTDEARDRESGGTGLGLAIVETAIQQHRGWVKAED
WP_447518914.1:1-456/1-456  REQIFRPFYRTDEARDRESGGTGLGLAIVETAIQQHRGWVKADD
WP_109010238.1:1-413/1-413  REQIFRPFYRTDEARDRESGGTGLGLAIVETAIQQHRGWVKAED
EKT9704796.1:1-483/1-483    REQIFRPFYRTDEARDRESGGTGLGLAIVETAIQQHRGWVKADD
MDF2529073.1:214-643/1-430  REQIFRPFYRTDEARDRESGGTGLGLAIVETAMQQHRGWVKADD
WP_053276419.1:1-397/1-397  --------------------------------------------
WP_226573558.1:1-457/1-457  REHIFRPFYRTDEARDRESGGTGLGLAIVDSAIQQHRGWVKADD
WP_238712356.1:1-457/1-457  REQIFRPFFRTDEARDRETGGTGLGLAIVETAVQQHRGWVKADN
SUH90468.1:1-388/1-388      --------------------------------------------
WP_465017646.1:1-425/1-425  REQIFRPFYRTDEARDRESGGTGLGLAIVETAIQQHRGWVKAED
WP_061799768.1:1-456/1-456  REQIFRPFYRTDEARDRESGGTGLGLAIVEAAVNQHRGWVKAED
WP_287148938.1:1-455/1-455  REQIFRPFYRTDEARDRESGGTGLGLAIVEAAINQHRGWVKAED
WP_009637716.1:1-456/1-456  REQIFRPFYRTDEARDRESGGTGLGLAIVETAVQQHRGWVRAED
WP_087637565.1:1-421/1-421  REQIFRPFYRTDEARDRESGGTGLGL------------------
WP_075183282.1:1-454/1-454  REQIFRPFYRTDEARDRESGGTGLGLAIVETVIQQHRGWVKADD
WP_011411993.1:1-453/1-453  REQIFRPFYRTDEARDRESGGTGLGLAIVETAVMQHRGWVKAED
WP_200547474.1:1-454/1-454  REQIFRPFYRTDEARDRESGGTGLGLAIVENAIQQHHGWVKADD
MDF7679492.1:1-457/1-457    REQIFRPFYRTDEARDRESGGTGLGLAIVEAAIQQHRGWVKADD
WP_275770795.1:1-454/1-454  REQIFRPFYRTDEARDRESGGTGLGLAIVETAVQQHRGWVKADD
WP_130994546.1:1-456/1-456  REQIFRPFYRTDEARDRESGGTGLGLAIVETVVEQHNGWVKAED
WP_038244702.1:1-454/1-454  EQIFRPFYRTDEARDRESGGTGLGLAIVETAVSQHRGWVRAEDS
MHO1689840.1:1-440/1-440    REQIFRPFYRTDEARDRESGGTGLGLAIVETAVQQHRGWVKAKD
WP_029685069.1:1-454/1-454  REQIFRPFYRTDEARDRESGGTGLGLAIVDTALQQHHGWVKAED
CAK9886973.1:1-457/1-457    REHIFRPFYRTDEARDRESGGTGLGLAIVDTALQQHHGWVKASD
WP_250332878.1:1-454/1-454  REQIFRPFYRTDEARDRASGGTGLGLAIVDTVIQQHHGHVKAED
WP_331122116.1:1-456/1-456  REQIFRPFYRTDEARDRASGGSGLGLAIVEKAVEQHHGWVKAQD
MDI5822559.1:1-363/1-363    REQIFRPFYRTDEARDRESGGTGLGLAIVESAMQQHRGWVKADD
CAK8738061.1:1-453/1-453    REQIFRPFYRTDEARDRESGGTGLGLAIVETAVMQHRGWVKAED
KMJ05144.1:1-447/1-447      REQIFRPFYRTDEARDRESGGTGLGLAIVEAAVNQHRGWCCGCR
WP_262980282.1:1-466/1-466  REHIFRPFYRTDEARDRESGGTGLGLAIVETAINQHRGWVRAED
WP_222159117.1:1-457/1-457  REQIFRPFYRTDEARDRASGGTGLGLAIVENAITQHKGWVKAGD
WP_308953884.1:1-393/1-393  REQIFRPFYRTDEARDRESGGTGLGLAIVETAIQQHRGWVKADD
WP_311746338.1:1-452/1-452  REHIFRPFYRTDEARDRESGGTGLGLAIVETAVSQHRGHVKADD
WP_005290989.1:1-457/1-457  REQIFRPFYRTDEARDRESGGTGLGLAIVSTVVEQHHGWVRAED
WP_150436050.1:1-456/1-456  REQIFRPFYRTDEARDRESGGTGLGLAIVETAITQHRGWVKADD
WP_136166646.1:1-456/1-456  REQIFRPFYRTDEARDRESGGTGLGLAIVETAISQHKGWVKAED
WP_099120890.1:1-456/1-456  REHIFRPFYRTDEARDRESGGTGLGLAIVETAVEQHRGWVKAED
WP_026740871.1:1-456/1-456  REQIFRPFYRTDEARDRESGGTGLGLAIVETAISQHHGWVKADA
WP_059290299.1:1-345/1-345  REQIFRPFYRTDEARDRESGGTGLGLAIVETAIQQHRGWVKAED
WP_057084397.1:1-455/1-455  REQIFRPFYRTDEARDRESGGTGLGLAIVETAISQHRGWAKADE
WP_079847877.1:1-351/1-351  --------------------------------------------
WP_038223658.1:1-456/1-456  REQIFRPFYRTDEARDRESGGTGLGLAIVETAVSQHRGWVKAED
VDZ81716.1:1-347/1-347      REQIFRPFYRTDEARDRASGGTGLGLAIVETAIQQHRGW-----
WP_115458042.1:1-453/1-453  REHIFEPFYRTDEARDRESGGTGLGLAIVATVVSQHRGWVRAED
VDZ91286.1:1-354/1-354      --------------------------------------------
WP_092512122.1:1-458/1-458  REQIFRPFYRTDEARDRESGGTGLGLAIVETAISQHRGWVKAED
```

| | 490 500 |
|---|---|
| *MFU0777515.1:233-689/1-457* | SPLGGLRLVIWLPLYKRA |
| *WP_326971658.1:1-457/1-457* | CPLGGLRLVIWLPLYKRS |
| *CEC18609.1:1-457/1-457* | SPLGGLRLTLWLPLYKRT |
| *WP_313815891.1:1-457/1-457* | SPLGGLRLTLWLPLYKRT |
| *WP_219135180.1:1-457/1-457* | SPLGGLRLTLWLPLYKRT |
| *WP_440481846.1:1-453/1-453* | SPLGGLRLTLWLPLYKRT |
| *WP_024142286.1:1-451/1-451* | SPLGGLRLTLWL------ |
| *WP_162511297.1:1-437/1-437* | ------------------ |
| *MCH5758577.1:1-435/1-435* | ------------------ |
| *WP_141027719.1:1-431/1-431* | ------------------ |
| *WP_000580400.1:1-429/1-429* | ------------------ |
| *EJD2174219.1:1-427/1-427* | ------------------ |
| *WP_059327478.1:1-415/1-415* | SPLGGLRLVIWLPLYKRS |
| *WP_447518914.1:1-456/1-456* | SPLGGLRLTIWLPLYKRT |
| *WP_109010238.1:1-413/1-413* | SPLGGLRLVIWLPLYKRS |
| *EKT9704796.1:1-483/1-483* | SPLGGLRLTIWLPLYKRT |
| *MDF2529073.1:214-643/1-430* | SPLGGLRLTLWLPLYKRS |
| *WP_053276419.1:1-397/1-397* | ------------------ |
| *WP_226573558.1:1-457/1-457* | SPLGGLRLVLWLPLYHRS |
| *WP_238712356.1:1-457/1-457* | SPLGGLRLTLWLPLHRRT |
| *SUH90468.1:1-388/1-388* | ------------------ |
| *WP_465017646.1:1-425/1-425* | SPLGGLRLVIWLPLYKRS |
| *WP_061799768.1:1-456/1-456* | SPLGGLRLVLWLPLHHQ- |
| *WP_287148938.1:1-455/1-455* | SPLGGLRLVLWLPLHHQ- |
| *WP_009637716.1:1-456/1-456* | SPLGGLRLIIWLPLQQR- |
| *WP_087637565.1:1-421/1-421* | ------------------ |
| *WP_075183282.1:1-454/1-454* | SPLGGLRLTLWLPLY--- |
| *WP_011411993.1:1-453/1-453* | SPLGGLRLIIWLPL---- |
| *WP_200547474.1:1-454/1-454* | SPLGGLRLTIWLPLY--- |
| *MDF7679492.1:1-457/1-457* | SPLGGLRLTLWLPLYKRT |
| *WP_275770795.1:1-454/1-454* | SPLGGLRLTLWLPLY--- |
| *WP_130994546.1:1-456/1-456* | SPLGGLRLTLWLPLYTR- |
| *WP_038244702.1:1-454/1-454* | PLGGLRLTIWLPLH---- |
| *MHO1689840.1:1-440/1-440* | S----------------- |
| *WP_029685069.1:1-454/1-454* | SPLGGLRLIIWLPLY--- |
| *CAK9886973.1:1-457/1-457* | SPLGGLRLTLWLPLYISS |
| *WP_250332878.1:1-454/1-454* | SPLGGLRLTIWLPLY--- |
| *WP_331122116.1:1-456/1-456* | SPLGGLRLIMWLPLHHR- |
| *MDI5822559.1:1-363/1-363* | SPLGGLRLTLWLP----- |
| *CAK8738061.1:1-453/1-453* | SPLGGLRLIIWLPF---- |
| *KMJ05144.1:1-447/1-447* | CIINAYRL---------- |
| *WP_262980282.1:1-466/1-466* | SPLGGLRLVIWLPLHGR- |
| *WP_222159117.1:1-457/1-457* | SPLGGLRLTIWLPLNER- |
| *WP_308953884.1:1-393/1-393* | SPLGGLRLTIWLPLYKRT |
| *WP_311746338.1:1-452/1-452* | SPLGGLRVEIWLP----- |
| *WP_005290989.1:1-457/1-457* | SPLGGLRLTLWLPLSSRS |
| *WP_150436050.1:1-456/1-456* | SPLGGLRLTIWLPLHQR- |
| *WP_136166646.1:1-456/1-456* | SPLGGLRLVIWLPLDQR- |
| *WP_099120890.1:1-456/1-456* | SPLGGLRLVIWLPLHGR- |
| *WP_026740871.1:1-456/1-456* | SPLGGLQLTIWLPLYHR- |
| *WP_059290299.1:1-345/1-345* | SPLGGLRLVIWLPLYKRS |
| *WP_057084397.1:1-455/1-455* | SPLGGLQLTLWLPLYQ-- |
| *WP_079847877.1:1-351/1-351* | ------------------ |
| *WP_038223658.1:1-456/1-456* | SPLGGLRLMIWLPLHGR- |
| *VDZ81716.1:1-347/1-347* | ------------------ |
| *WP_115458042.1:1-453/1-453* | SPLGGMRLALWLPL---- |
| *VDZ91286.1:1-354/1-354* | ------------------ |
| *WP_092512122.1:1-458/1-458* | SPLGGLRLVIWLPLHGR- |

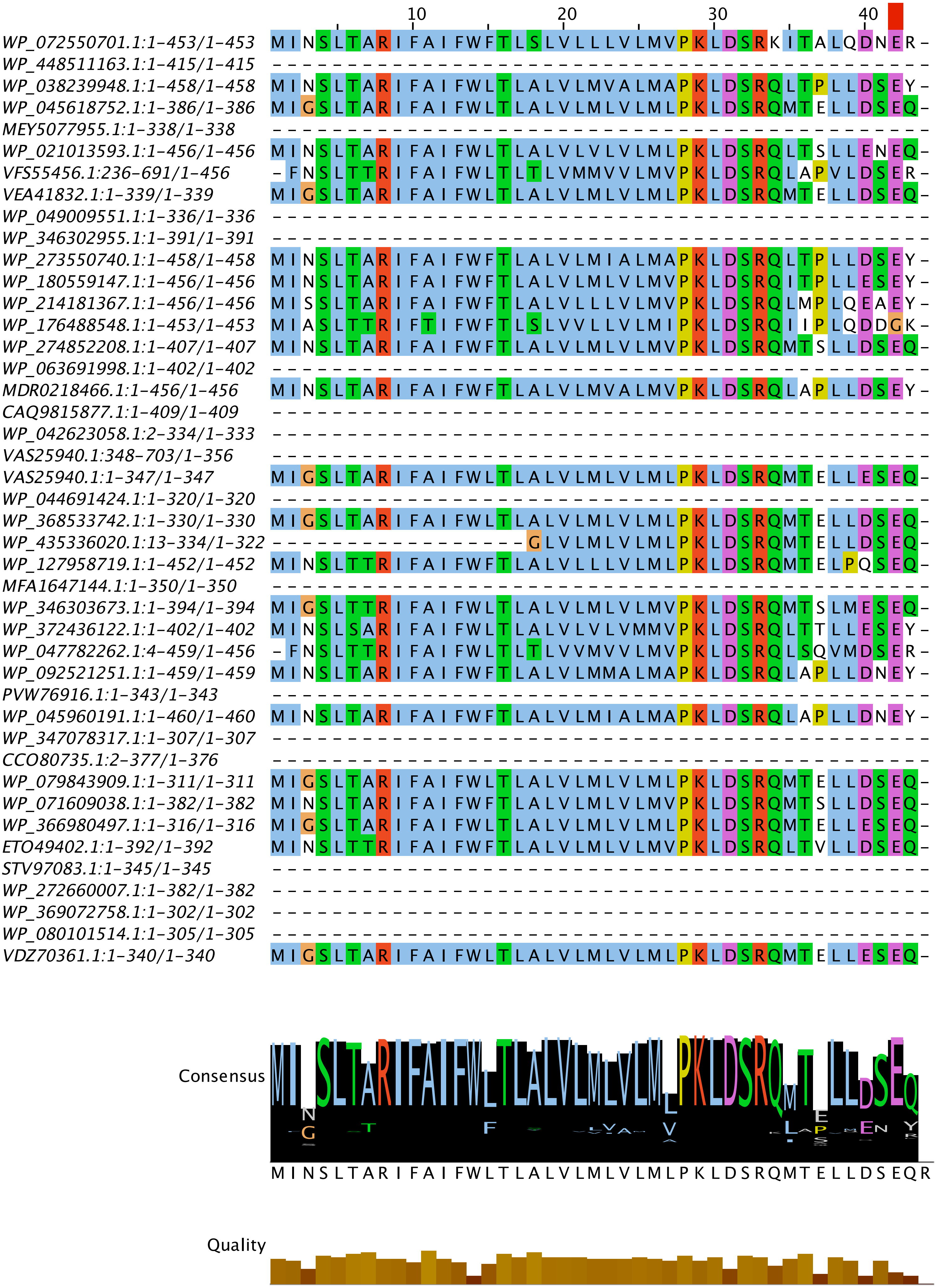

10 20 30 40
WP_072550701.1:1–453/1–453 MINSLTARIFAIFWFTLSLVLLLVLMVPKLDSRKITALQDNER-
WP_448511163.1:1–415/1–415 --------------------------------------------
WP_038239948.1:1–458/1–458 MINSLTARIFAIFWLTLALVLMVALMAPKLDSRQLTPLLDSEY-
WP_045618752.1:1–386/1–386 MIGSLTARIFAIFWLTLALVLMLVLMLPKLDSRQMTELLDSEQ-
MEY5077955.1:1–338/1–338 --------------------------------------------
WP_021013593.1:1–456/1–456 MINSLTARIFAIFWLTLALVLVLVLMLPKLDSRQLTSLLENEQ-
VFS55456.1:236–691/1–456 -FNSLTTRIFAIFWLTLTLVMMVVLMVPKLDSRQLAPVLDSER-
VEA41832.1:1–339/1–339 MIGSLTARIFAIFWLTLALVLMLVLMLPKLDSRQMTELLDSEQ-
WP_049009551.1:1–336/1–336 --------------------------------------------
WP_346302955.1:1–391/1–391 --------------------------------------------
WP_273550740.1:1–458/1–458 MINSLTARIFAIFWFTLALVLMIALMAPKLDSRQLTPLLDSEY-
WP_180559147.1:1–456/1–456 MINSLTARIFAIFWFTLALVLMLVLMVPKLDSRQITPLLESEY-
WP_214181367.1:1–456/1–456 MISSLTARIFAIFWFTLALVLLLVLMVPKLDSRQLMPLQEAEY-
WP_176488548.1:1–453/1–453 MIASLTTRIFTIFWFTLSLVVLLVLMIPKLDSRQIIPLQDDGK-
WP_274852208.1:1–407/1–407 MINSLTARIFAIFWFTLALVLMLVLMVPKLDSRQMTSLLDSEQ-
WP_063691998.1:1–402/1–402 --------------------------------------------
MDR0218466.1:1–456/1–456 MINSLTARIFAIFWFTLALVLMVALMVPKLDSRQLAPLLDSEY-
CAQ9815877.1:1–409/1–409 --------------------------------------------
WP_042623058.1:2–334/1–333 --------------------------------------------
VAS25940.1:348–703/1–356 --------------------------------------------
VAS25940.1:1–347/1–347 MIGSLTARIFAIFWLTLALVLMLVLMLPKLDSRQMTELLESEQ-
WP_044691424.1:1–320/1–320 --------------------------------------------
WP_368533742.1:1–330/1–330 MIGSLTARIFAIFWLTLALVLMLVLMLPKLDSRQMTELLDSEQ-
WP_435336020.1:13–334/1–322 -----------------GLVLMLVLMLPKLDSRQMTELLDSEQ-
WP_127958719.1:1–452/1–452 MINSLTTRIFAIFWFTLALVLLLVLMLPKLDSRQMTELPQSEQ-
MFA1647144.1:1–350/1–350 --------------------------------------------
WP_346303673.1:1–394/1–394 MIGSLTTRIFAIFWLTLALVLMLVLMVPKLDSRQMTSLMESEQ-
WP_372436122.1:1–402/1–402 MINSLSARIFAIFWLTLALVLVLVMMVPKLDSRQLTTLLESEY-
WP_047782262.1:4–459/1–456 -FNSLTTRIFAIFWLTLTLVVMVVLMVPKLDSRQLSQVMDSER-
WP_092521251.1:1–459/1–459 MINSLTARIFAIFWFTLALVLMMALMAPKLDSRQLAPLLDNEY-
PVW76916.1:1–343/1–343 --------------------------------------------
WP_045960191.1:1–460/1–460 MINSLTARIFAIFWFTLALVLMIALMAPKLDSRQLAPLLDNEY-
WP_347078317.1:1–307/1–307 --------------------------------------------
CCO80735.1:2–377/1–376 --------------------------------------------
WP_079843909.1:1–311/1–311 MIGSLTARIFAIFWLTLALVLMLVLMLPKLDSRQMTELLDSEQ-
WP_071609038.1:1–382/1–382 MINSLTARIFAIFWFTLALVLMLVLMVPKLDSRQMTSLLDSEQ-
WP_366980497.1:1–316/1–316 MIGSLTARIFAIFWLTLALVLMLVLMLPKLDSRQMTELLESEQ-
ETO49402.1:1–392/1–392 MINSLTTRIFAIFWFTLALVLMLVLMVPKLDSRQLTVLLDSEQ-
STV97083.1:1–345/1–345 --------------------------------------------
WP_272660007.1:1–382/1–382 --------------------------------------------
WP_369072758.1:1–302/1–302 --------------------------------------------
WP_080101514.1:1–305/1–305 --------------------------------------------
VDZ70361.1:1–340/1–340 MIGSLTARIFAIFWLTLALVLMLVLMLPKLDSRQMTELLESEQ-
Consensus
MINSLTARIFAIFWLTLALVLMLVLMLPKLDSRQMTELLDSEQR
Quality

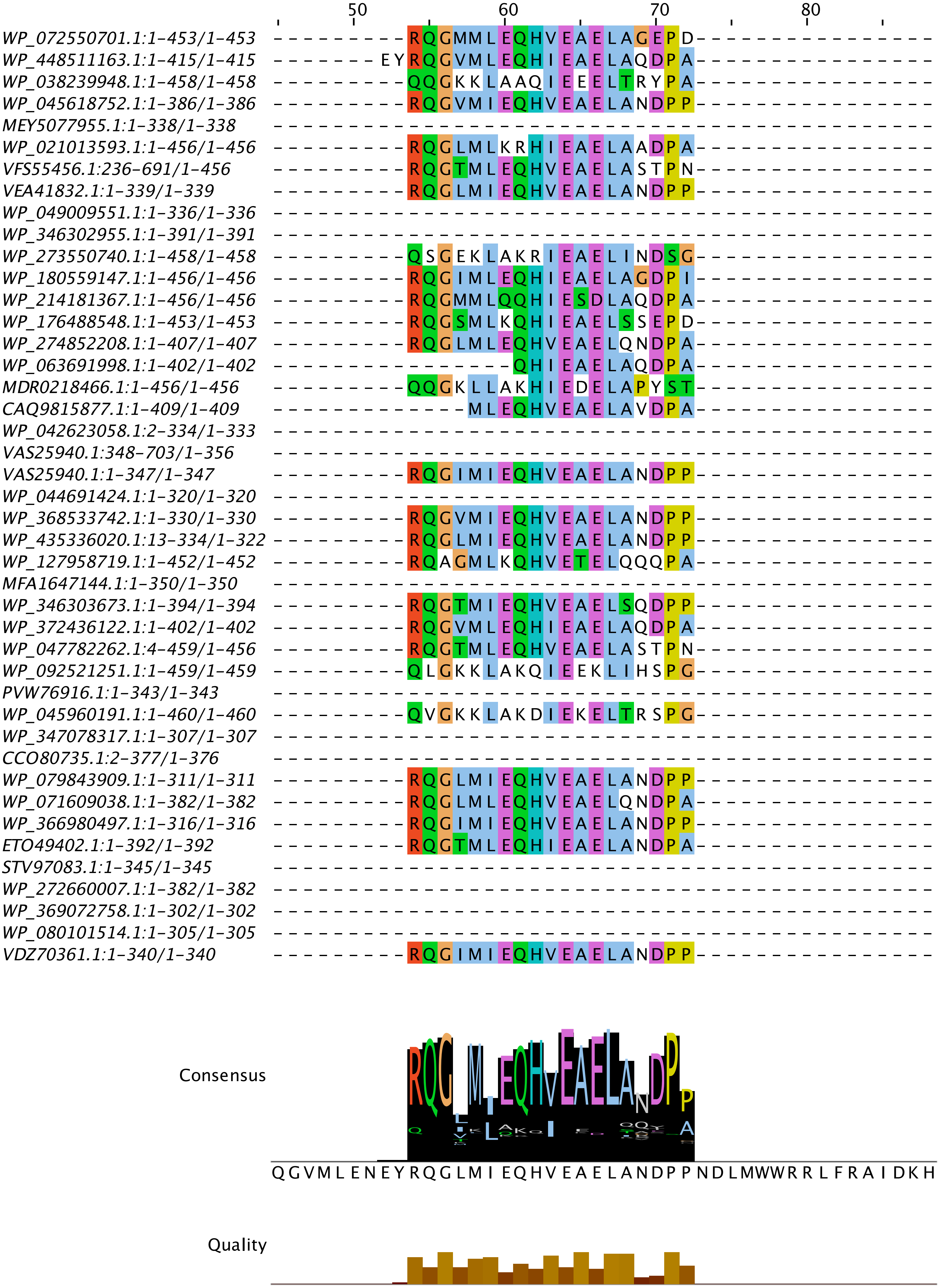

50 60 70 80
WP_072550701.1:1-453/1-453 ---------RQGMMLEQHVEAELAGEPD----------------
WP_448511163.1:1-415/1-415 -------EYRQGVMLEQHIEAELAQDPA----------------
WP_038239948.1:1-458/1-458 ---------QQGKKLAAQIEEELTRYPA----------------
WP_045618752.1:1-386/1-386 ---------RQGVMIEQHVEAELANDPP----------------
MEY5077955.1:1-338/1-338 --------------------------------------------
WP_021013593.1:1-456/1-456 ---------RQGLMLKRHIEAELAADPA----------------
VFS55456.1:236-691/1-456 ---------RQGTMLEQHVEAELASTPN----------------
VEA41832.1:1-339/1-339 ---------RQGLMIEQHVEAELANDPP----------------
WP_049009551.1:1-336/1-336 --------------------------------------------
WP_346302955.1:1-391/1-391 --------------------------------------------
WP_273550740.1:1-458/1-458 ---------QSGEKLAKRIEAELINDSG----------------
WP_180559147.1:1-456/1-456 ---------RQGIMLEQHIEAELAGDPI----------------
WP_214181367.1:1-456/1-456 ---------RQGMMLQQHIESDLAQDPA----------------
WP_176488548.1:1-453/1-453 ---------RQGSMLKQHIEAELSSEPD----------------
WP_274852208.1:1-407/1-407 ---------RQGLMLEQHVEAELQNDPA----------------
WP_063691998.1:1-402/1-402 ----------------QHIEAELAQDPA----------------
MDR0218466.1:1-456/1-456 ---------QQGKLLAKHIEDELAPYST----------------
CAQ9815877.1:1-409/1-409 -------------MLEQHVEAELAVDPA----------------
WP_042623058.1:2-334/1-333 --------------------------------------------
VAS25940.1:348-703/1-356 --------------------------------------------
VAS25940.1:1-347/1-347 ---------RQGIMIEQHVEAELANDPP----------------
WP_044691424.1:1-320/1-320 --------------------------------------------
WP_368533742.1:1-330/1-330 ---------RQGVMIEQHVEAELANDPP----------------
WP_435336020.1:13-334/1-322 ---------RQGLMIEQHVEAELANDPP----------------
WP_127958719.1:1-452/1-452 ---------RQAGMLKQHVETELQQQPA----------------
MFA1647144.1:1-350/1-350 --------------------------------------------
WP_346303673.1:1-394/1-394 ---------RQGTMIEQHVEAELSQDPP----------------
WP_372436122.1:1-402/1-402 ---------RQGVMLEQHIEAELAQDPA----------------
WP_047782262.1:4-459/1-456 ---------RQGTMLEQHVEAELASTPN----------------
WP_092521251.1:1-459/1-459 ---------QLGKKLAKQIEEKLIHSPG----------------
PVW76916.1:1-343/1-343 --------------------------------------------
WP_045960191.1:1-460/1-460 ---------QVGKKLAKDIEKELTRSPG----------------
WP_347078317.1:1-307/1-307 --------------------------------------------
CCO80735.1:2-377/1-376 --------------------------------------------
WP_079843909.1:1-311/1-311 ---------RQGLMIEQHVEAELANDPP----------------
WP_071609038.1:1-382/1-382 ---------RQGLMLEQHVEAELQNDPA----------------
WP_366980497.1:1-316/1-316 ---------RQGIMIEQHVEAELANDPP----------------
ETO49402.1:1-392/1-392 ---------RQGTMLEQHIEAELANDPA----------------
STV97083.1:1-345/1-345 --------------------------------------------
WP_272660007.1:1-382/1-382 --------------------------------------------
WP_369072758.1:1-302/1-302 --------------------------------------------
WP_080101514.1:1-305/1-305 --------------------------------------------
VDZ70361.1:1-340/1-340 ---------RQGIMIEQHVEAELANDPP----------------
Consensus
QGVMLENEYRQGLMIEQHVEAELANDPPNDLMWWRRLFRAIDKH
Quality

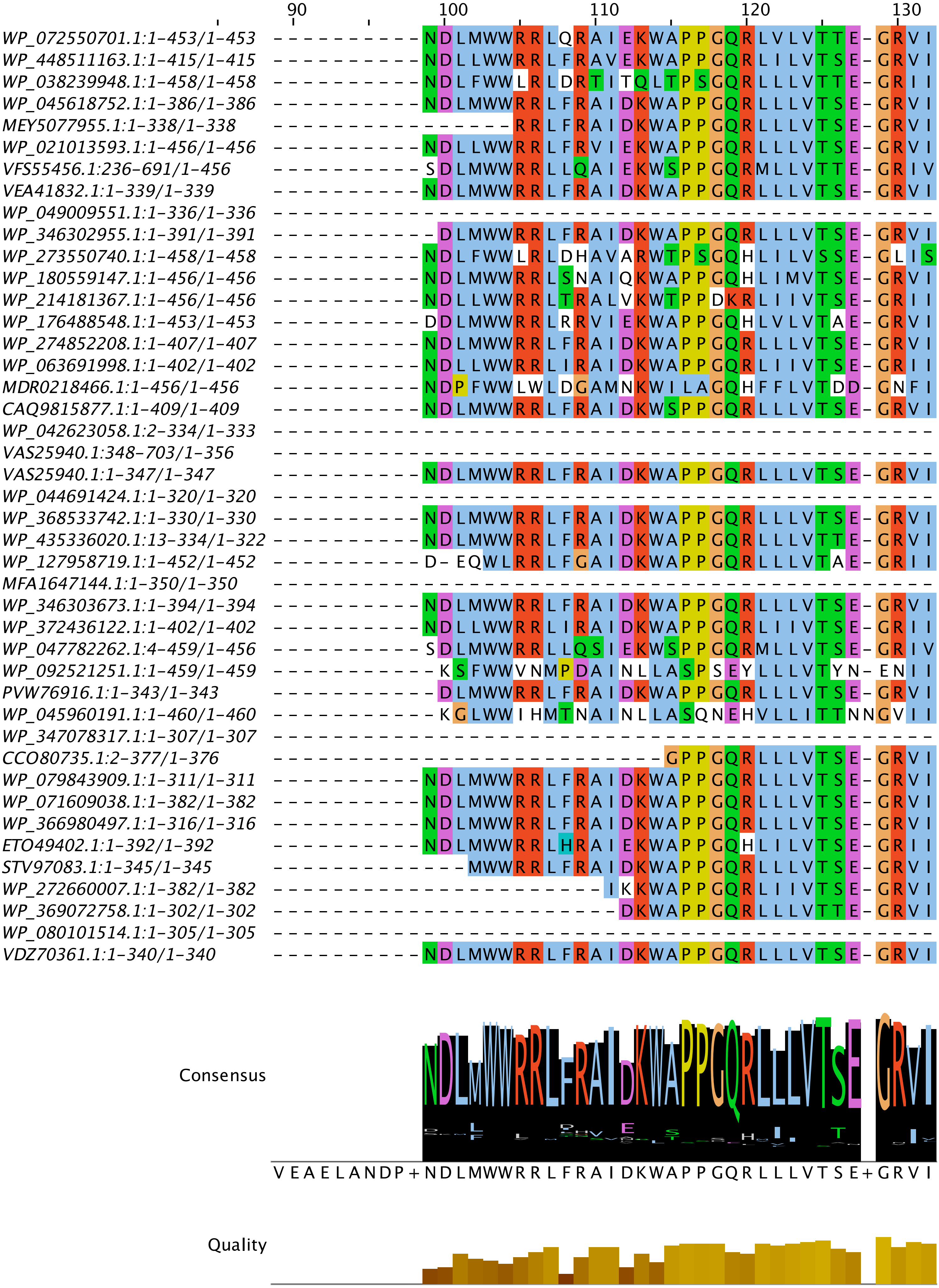

90 100 110 120 130
WP_072550701.1:1-453/1-453 ----------NDLMWWRRLQRAIEKWAPPGQRLVLVTTE-GRVI
WP_448511163.1:1-415/1-415 ----------NDLLWWRRLFRAVEKWAPPGQRLILVTSE-GRVI
WP_038239948.1:1-458/1-458 ----------NDLFWWLRLDRTITQLTPSGQRLLLVTTE-GRII
WP_045618752.1:1-386/1-386 ----------NDLMWWRRLFRAIDKWAPPGQRLLLVTSE-GRVI
MEY5077955.1:1-338/1-338 ----------------RRLFRAIDKWAPPGQRLLLVTSE-GRVI
WP_021013593.1:1-456/1-456 ----------NDLLWWRRLFRVIEKWAPPGQRLLLVTSE-GRVI
VFS55456.1:236-691/1-456 ----------SDLMWWRRLLQAIEKWSPPGQRMLLVTTE-GRIV
VEA41832.1:1-339/1-339 ----------NDLMWWRRLFRAIDKWAPPGQRLLLVTSE-GRVI
WP_049009551.1:1-336/1-336 --------------------------------------------
WP_346302955.1:1-391/1-391 -----------DLMWWRRLFRAIDKWAPPGQRLLLVTSE-GRVI
WP_273550740.1:1-458/1-458 ----------NDLFWWLRLDHAVARWTPSGQHLILVSSE-GLIS
WP_180559147.1:1-456/1-456 ----------NDLMWWRRLSNAIQKWAPPGQHLIMVTSE-GRVI
WP_214181367.1:1-456/1-456 ----------NDLLWWRRLTRALVKWTPPDKRLIIVTSE-GRII
WP_176488548.1:1-453/1-453 ----------DDLMWWRRLRRVIEKWAPPGQHLVLVTAE-GRVI
WP_274852208.1:1-407/1-407 ----------NDLMWWRRLFRAIDKWAPPGQRLLLVTSE-GRVI
WP_063691998.1:1-402/1-402 ----------NDLLWWRRLIRAIDKWAPPGQRLIIVTSE-GRII
MDR0218466.1:1-456/1-456 ----------NDPFWWLWLDGAMNKWILAGQHFFLVTDD-GNFI
CAQ9815877.1:1-409/1-409 ----------NDLMWWRRLFRAIDKWSPPGQRLLLVTSE-GRVI
WP_042623058.1:2-334/1-333 --------------------------------------------
VAS25940.1:348-703/1-356 --------------------------------------------
VAS25940.1:1-347/1-347 ----------NDLMWWRRLFRAIDKWAPPGQRLLLVTSE-GRVI
WP_044691424.1:1-320/1-320 --------------------------------------------
WP_368533742.1:1-330/1-330 ----------NDLMWWRRLFRAIDKWAPPGQRLLLVTSE-GRVI
WP_435336020.1:13-334/1-322 ----------NDLMWWRRLFRAIDKWAPPGQRLLLVTTE-GRVI
WP_127958719.1:1-452/1-452 ----------D-EQWLRRLFGAIDKWAPPGQRLLLVTAE-GRII
MFA1647144.1:1-350/1-350 --------------------------------------------
WP_346303673.1:1-394/1-394 ----------NDLMWWRRLFRAIDKWAPPGQRLLLVTSE-GRVI
WP_372436122.1:1-402/1-402 ----------NDLLWWRRLIRAIDKWAPPGQRLIIVTSE-GRII
WP_047782262.1:4-459/1-456 ----------SDLMWWRRLLQSIEKWSPPGQRMLLVTSE-GRIV
WP_092521251.1:1-459/1-459 -----------KSFWWVNMPDAINLLASPSEYLLLVTYN-ENII
PVW76916.1:1-343/1-343 -----------DLMWWRRLFRAIDKWAPPGQRLLLVTSE-GRVI
WP_045960191.1:1-460/1-460 -----------KGLWWIHMTNAINLLASQNEHVLLITTNNGVII
WP_347078317.1:1-307/1-307 --------------------------------------------
CCO80735.1:2-377/1-376 --------------------------GPPGQRLLLVTSE-GRVI
WP_079843909.1:1-311/1-311 ----------NDLMWWRRLFRAIDKWAPPGQRLLLVTSE-GRVI
WP_071609038.1:1-382/1-382 ----------NDLMWWRRLFRAIDKWAPPGQRLLLVTSE-GRVI
WP_366980497.1:1-316/1-316 ----------NDLMWWRRLFRAIDKWAPPGQRLLLVTSE-GRVI
ETO49402.1:1-392/1-392 ----------NDLMWWRRLHRAIEKWAPPGQHLILVTSE-GRII
STV97083.1:1-345/1-345 -------------MWWRRLFRAIDKWAPPGQRLLLVTSE-GRVI
WP_272660007.1:1-382/1-382 ----------------------IKKWAPPGQRLIIVTSE-GRVI
WP_369072758.1:1-302/1-302 -----------------------DKWAPPGQRLLLVTTE-GRVI
WP_080101514.1:1-305/1-305 --------------------------------------------
VDZ70361.1:1-340/1-340 ----------NDLMWWRRLFRAIDKWAPPGQRLLLVTSE-GRVI
Consensus
VEAELANDP+NDLMWWRRLFRAIDKWAPPGQRLLLVTSE+GRVI
Quality

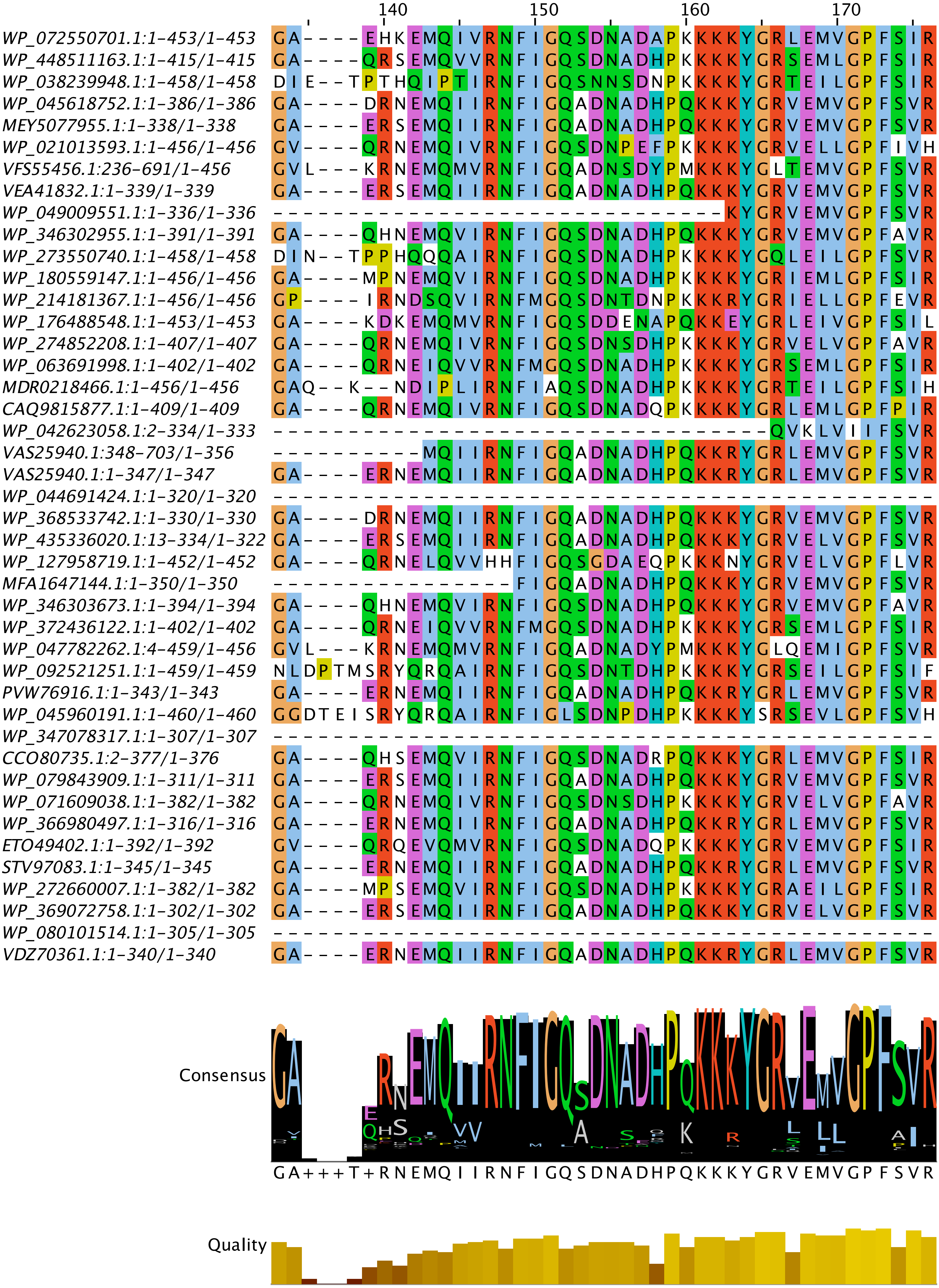

140 150 160 170
WP_072550701.1:1-453/1-453 GA----EHKEMQIVRNFIGQSDNADAPKKKKYGRLEMVGPFSIR
WP_448511163.1:1-415/1-415 GA----QRSEMQVVRNFIGQSDNADHPKKKKYGRSEMLGPFSIR
WP_038239948.1:1-458/1-458 DIE--TPTHQIPTIRNFIGQSNNSDNPKKKKYGRTEILGPFSIR
WP_045618752.1:1-386/1-386 GA----DRNEMQIIRNFIGQADNADHPQKKKYGRVEMVGPFSVR
MEY5077955.1:1-338/1-338 GA----ERSEMQIIRNFIGQADNADHPQKKKYGRVEMVGPFSVR
WP_021013593.1:1-456/1-456 GV----QRNEMQIVRNFIGQSDNPEFPKKKKYGRVELLGPFIVH
VFS55456.1:236-691/1-456 GVL---KRNEMQMVRNFIGQADNSDYPMKKKYGLTEMVGPFSVR
VEA41832.1:1-339/1-339 GA----ERSEMQIIRNFIGQADNADHPQKKKYGRVEMVGPFSVR
WP_049009551.1:1-336/1-336 ------------------------------KYGRVEMVGPFSVR
WP_346302955.1:1-391/1-391 GA----QHNEMQVIRNFIGQSDNADHPQKKKYGRVEMVGPFAVR
WP_273550740.1:1-458/1-458 DIN--TPPHQQQAIRNFIGQSDNADHPKKKKYGQLEILGPFSVR
WP_180559147.1:1-456/1-456 GA----MPNEMQVIRNFIGQSDNADHPKKKKYGRIEMLGPFSIR
WP_214181367.1:1-456/1-456 GP----IRNDSQVIRNFMGQSDNTDNPKKKRYGRIELLGPFEVR
WP_176488548.1:1-453/1-453 GA----KDKEMQMVRNFIGQSDDENAPQKKEYGRLEIVGPFSIL
WP_274852208.1:1-407/1-407 GA----QRNEMQIVRNFIGQSDNSDHPKKKKYGRVELVGPFAVR
WP_063691998.1:1-402/1-402 GA----QRNEIQVVRNFMGQSDNADHPKKKKYGRSEMLGPFSIR
MDR0218466.1:1-456/1-456 GAQ--K--NDIPLIRNFIAQSDNADHPKKKKYGRTEILGPFSIH
CAQ9815877.1:1-409/1-409 GA----QRNEMQIVRNFIGQSDNADQPKKKKYGRLEMLGPFPIR
WP_042623058.1:2-334/1-333 ---------------------------------QVKLVIIFSVR
VAS25940.1:348-703/1-356 ----------MQIIRNFIGQADNADHPQKKRYGRLEMVGPFSVR
VAS25940.1:1-347/1-347 GA----ERNEMQIIRNFIGQADNADHPQKKRYGRLEMVGPFSVR
WP_044691424.1:1-320/1-320 --------------------------------------------
WP_368533742.1:1-330/1-330 GA----DRNEMQIIRNFIGQADNADHPQKKKYGRVEMVGPFSVR
WP_435336020.1:13-334/1-322 GA----ERSEMQIIRNFIGQADNADHPQKKKYGRVELVGPFSVR
WP_127958719.1:1-452/1-452 GA----QRNELQVVHHFIGQSGDAEQPKKKNYGRVELVGPFLVR
MFA1647144.1:1-350/1-350 ----------------FIGQADNADHPQKKKYGRVEMVGPFSVR
WP_346303673.1:1-394/1-394 GA----QHNEMQVIRNFIGQSDNADHPQKKKYGRVEMVGPFAVR
WP_372436122.1:1-402/1-402 GA----QRNEIQVVRNFMGQSDNADHPKKKKYGRSEMLGPFSIR
WP_047782262.1:4-459/1-456 GVL---KRNEMQMVRNFIGQADNADYPMKKKYGLQEMIGPFSVR
WP_092521251.1:1-459/1-459 NLDPTMSRYQRQAIRNFIGQSDNTDHPKKKKYGRSEILGPFSIF
PVW76916.1:1-343/1-343 GA----ERNEMQIIRNFIGQADNADHPQKKRYGRLEMVGPFSVR
WP_045960191.1:1-460/1-460 GGDTEISRYQRQAIRNFIGLSDNPDHPKKKKYSRSEVLGPFSVH
WP_347078317.1:1-307/1-307 --------------------------------------------
CCO80735.1:2-377/1-376 GA----QHSEMQVIRNFIGQSDNADRPQKKKYGRLEMVGPFSIR
WP_079843909.1:1-311/1-311 GA----ERSEMQIIRNFIGQADNADHPQKKKYGRVEMVGPFSVR
WP_071609038.1:1-382/1-382 GA----QRNEMQIVRNFIGQSDNSDHPKKKKYGRVELVGPFAVR
WP_366980497.1:1-316/1-316 GA----ERNEMQIIRNFIGQADNADHPQKKRYGRLEMVGPFSVR
ETO49402.1:1-392/1-392 GV----QRQEVQMVRNFIGQSDNADQPKKKKYGRVEMVGPFSIR
STV97083.1:1-345/1-345 GA----ERNEMQIIRNFIGQADNADHPQKKRYGRLEMVGPFSVR
WP_272660007.1:1-382/1-382 GA----MPSEMQVIRNFIGQSDNADHPKKKKYGRAEILGPFSIR
WP_369072758.1:1-302/1-302 GA----ERSEMQIIRNFIGQADNADHPQKKKYGRVELVGPFSVR
WP_080101514.1:1-305/1-305 --------------------------------------------
VDZ70361.1:1-340/1-340 GA----ERNEMQIIRNFIGQADNADHPQKKRYGRLEMVGPFSVR
Consensus GA+++T+RNEMQIIRNFIGQSDNADHPQKKKYGRVEMVGPFSVR
Quality

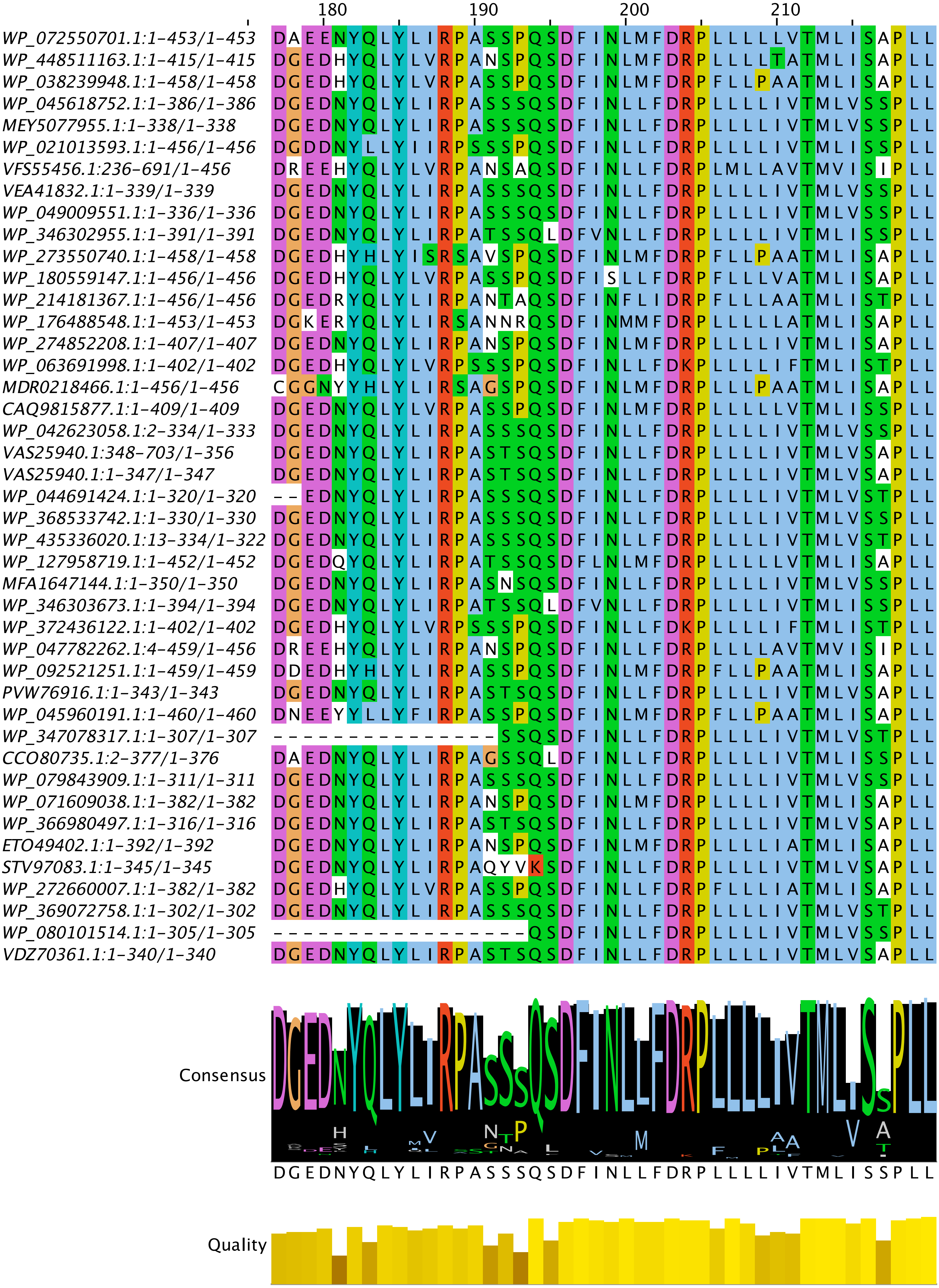

180 190 200 210
WP_072550701.1:1-453/1-453 DAEENYQLYLIRPASSPQSDFINLMFDRPLLLLLVTMLISAPLL
WP_448511163.1:1-415/1-415 DGEDHYQLYLVRPANSPQSDFINLMFDRPLLLLTATMLISAPLL
WP_038239948.1:1-458/1-458 DGEDHYQLYLVRPASSPQSDFINLMFDRPFLLPAATMLISAPLL
WP_045618752.1:1-386/1-386 DGEDNYQLYLIRPASSSQSDFINLLFDRPLLLLIVTMLVSSPLL
MEY5077955.1:1-338/1-338 DGEDNYQLYLIRPASSSQSDFINLLFDRPLLLLIVTMLVSSPLL
WP_021013593.1:1-456/1-456 DGDDNYLLYIIRPSSSPQSDFINLLFDRPLLLLIVTMLISSPLL
VFS55456.1:236-691/1-456 DREEHYQLYLVRPANSAQSDFINLLFDRPLMLLAVTMVISIPLL
VEA41832.1:1-339/1-339 DGEDNYQLYLIRPASSSQSDFINLLFDRPLLLLIVTMLVSSPLL
WP_049009551.1:1-336/1-336 DGEDNYQLYLIRPASSSQSDFINLLFDRPLLLLIVTMLVSSPLL
WP_346302955.1:1-391/1-391 DGEDNYQLYLIRPATSSQLDFVNLLFDRPLLLLIVTMLISSPLL
WP_273550740.1:1-458/1-458 DGEDHYHLYISRSAVSPQSDFINLMFDRPFLLPAATMLISAPLL
WP_180559147.1:1-456/1-456 DGEDHYQLYLVRPASSPQSDFISLLFDRPFLLLVATMLISAPLL
WP_214181367.1:1-456/1-456 DGEDRYQLYLIRPANTAQSDFINFLIDRPFLLLAATMLISTPLL
WP_176488548.1:1-453/1-453 DGKERYQLYLIRSANNRQSDFINMMFDRPLLLLLATMLISAPLL
WP_274852208.1:1-407/1-407 DGEDNYQLYLIRPANSPQSDFINLMFDRPLLLLIVTMLISAPLL
WP_063691998.1:1-402/1-402 DGEDHYQLYLVRPSSSPQSDFINLLFDKPLLLLIFTMLISTPLL
MDR0218466.1:1-456/1-456 CGGNYYHLYLIRSAGSPQSDFINLMFDRPLLLPAATMLISAPLL
CAQ9815877.1:1-409/1-409 DGEDNYQLYLVRPASSPQSDFINLMFDRPLLLLLVTMLISSPLL
WP_042623058.1:2-334/1-333 DGEDNYQLYLIRPASSSQSDFINLLFDRPLLLLIVTMLVSSPLL
VAS25940.1:348-703/1-356 DGEDNYQLYLIRPASTSQSDFINLLFDRPLLLLIVTMLVSAPLL
VAS25940.1:1-347/1-347 DGEDNYQLYLIRPASTSQSDFINLLFDRPLLLLIVTMLVSAPLL
WP_044691424.1:1-320/1-320 --EDNYQLYLIRPASSSQSDFINLLFDRPLLLLIVTMLVSTPLL
WP_368533742.1:1-330/1-330 DGEDNYQLYLIRPASSSQSDFINLLFDRPLLLLIVTMLVSSPLL
WP_435336020.1:13-334/1-322 DGEDNYQLYLIRPASSSQSDFINLLFDRPLLLLIVTMLVSTPLL
WP_127958719.1:1-452/1-452 DGEDQYQLYLIRPATSSQSDFLNLMFDRPLLLLLVTMLISAPLL
MFA1647144.1:1-350/1-350 DGEDNYQLYLIRPASNSQSDFINLLFDRPLLLLIVTMLVSSPLL
WP_346303673.1:1-394/1-394 DGEDNYQLYLIRPATSSQLDFVNLLFDRPLLLLIVTMLISSPLL
WP_372436122.1:1-402/1-402 DGEDHYQLYLVRPSSSPQSDFINLLFDKPLLLLIFTMLISTPLL
WP_047782262.1:4-459/1-456 DREEHYQLYLIRPANSPQSDFINLLFDRPLLLLAVTMVISIPLL
WP_092521251.1:1-459/1-459 DDEDHYHLYLIRPASSPQSDFINLMFDRPFLLPAATMLISAPLL
PVW76916.1:1-343/1-343 DGEDNYQLYLIRPASTSQSDFINLLFDRPLLLLIVTMLVSAPLL
WP_045960191.1:1-460/1-460 DNEEYYLLYFIRPASSPQSDFINLMFDRPFLLPAATMLISAPLL
WP_347078317.1:1-307/1-307 ---------------SSQSDFINLLFDRPLLLLIVTMLVSTPLL
CCO80735.1:2-377/1-376 DAEDNYQLYLIRPAGSSQLDFINLLFDRPLLLLIVTMLISSPLL
WP_079843909.1:1-311/1-311 DGEDNYQLYLIRPASSSQSDFINLLFDRPLLLLIVTMLVSSPLL
WP_071609038.1:1-382/1-382 DGEDNYQLYLIRPANSPQSDFINLMFDRPLLLLIVTMLISAPLL
WP_366980497.1:1-316/1-316 DGEDNYQLYLIRPASTSQSDFINLLFDRPLLLLIVTMLVSAPLL
ETO49402.1:1-392/1-392 DGEDNYQLYLIRPANSPQSDFINLMFDRPLLLLIATMLISAPLL
STV97083.1:1-345/1-345 DGEDNYQLYLIRPAQYVKSDFINLLFDRPLLLLIVTMLVSAPLL
WP_272660007.1:1-382/1-382 DGEDHYQLYLVRPASSPQSDFINLLFDRPFLLLIATMLISAPLL
WP_369072758.1:1-302/1-302 DGEDNYQLYLIRPASSSQSDFINLLFDRPLLLLIVTMLVSTPLL
WP_080101514.1:1-305/1-305 -----------------QSDFINLLFDRPLLLLIVTMLVSSPLL
VDZ70361.1:1-340/1-340 DGEDNYQLYLIRPASTSQSDFINLLFDRPLLLLIVTMLVSAPLL
Consensus DGEDNYQLYLIRPASSSQSDFINLLFDRPLLLLIVTMLISSPLL
Quality

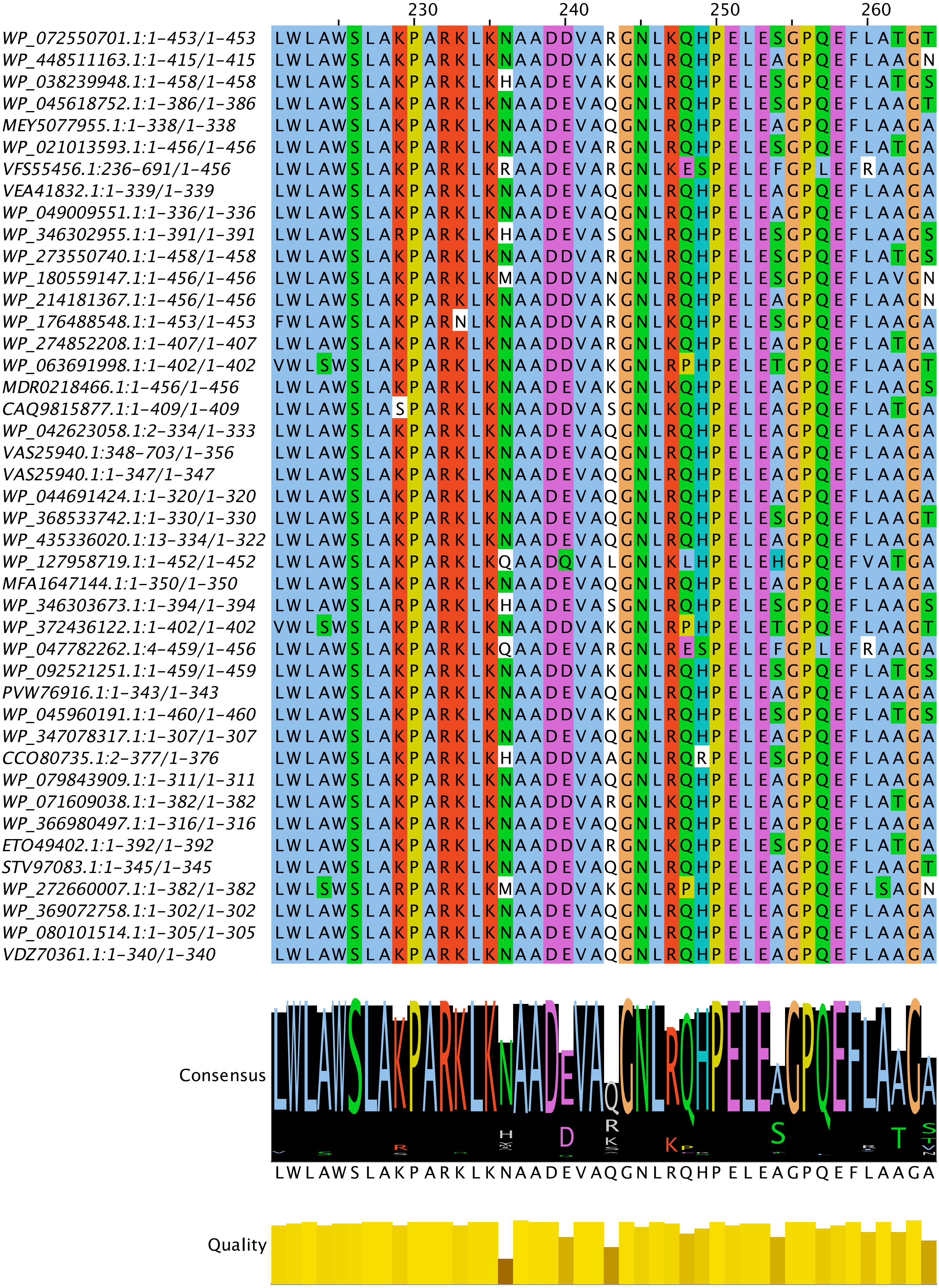

230 240 250 260
WP_072550701.1:1-453/1-453 LWLAWSLAKPARKLKNAADDVARGNLKQHPELESGPQEFLATGT
WP_448511163.1:1-415/1-415 LWLAWSLAKPARKLKNAADDVAKGNLRQHPELEAGPQEFLAAGN
WP_038239948.1:1-458/1-458 LWLAWSLAKPARKLKHAADEVAKGNLRQHPELESGPQEFLATGS
WP_045618752.1:1-386/1-386 LWLAWSLAKPARKLKNAADEVAQGNLRQHPELESGPQEFLAAGT
MEY5077955.1:1-338/1-338 LWLAWSLAKPARKLKNAADEVAQGNLRQHPELEAGPQEFLAAGA
WP_021013593.1:1-456/1-456 LWLAWSLAKPARKLKNAADEVARGNLRQHPELESGPQEFLATGA
VFS55456.1:236-691/1-456 LWLAWSLAKPARKLKRAADEVARGNLKESPELEFGPLEFRAAGA
VEA41832.1:1-339/1-339 LWLAWSLAKPARKLKNAADEVAQGNLRQHPELEAGPQEFLAAGA
WP_049009551.1:1-336/1-336 LWLAWSLAKPARKLKNAADEVAQGNLRQHPELEAGPQEFLAAGA
WP_346302955.1:1-391/1-391 LWLAWSLARPARKLKHAADEVASGNLRQHPELESGPQEFLAAGS
WP_273550740.1:1-458/1-458 LWLAWSLAKPARKLKNAADDVARGNLRQHPELESGPQEFLATGS
WP_180559147.1:1-456/1-456 LWLAWSLAKPARKLKMAADDVANGNLRQHPELESGPQEFLAVGN
WP_214181367.1:1-456/1-456 LWLAWSLAKPARKLKNAADDVAKGNLRQHPELEAGPQEFLAAGN
WP_176488548.1:1-453/1-453 FWLAWSLAKPARNLKNAADDVARGNLKQHPELESGPQEFLAAGA
WP_274852208.1:1-407/1-407 LWLAWSLAKPARKLKNAADDVARGNLKQHPELEAGPQEFLATGA
WP_063691998.1:1-402/1-402 VWLSWSLAKPARKLKNAADDVAKGNLRPHPELETGPQEFLAAGT
MDR0218466.1:1-456/1-456 LWLAWSLAKPARKLKNAADDVAKGNLKQHPELEAGPQEFLAAGS
CAQ9815877.1:1-409/1-409 LWLAWSLASPARKLKNAADDVASGNLKQHPELEAGPQEFLATGA
WP_042623058.1:2-334/1-333 LWLAWSLAKPARKLKNAADEVAQGNLRQHPELEAGPQEFLAAGA
VAS25940.1:348-703/1-356 LWLAWSLAKPARKLKNAADEVAQGNLRQHPELEAGPQEFLAAGA
VAS25940.1:1-347/1-347 LWLAWSLAKPARKLKNAADEVAQGNLRQHPELEAGPQEFLAAGA
WP_044691424.1:1-320/1-320 LWLAWSLAKPARKLKNAADEVAQGNLRQHPELEAGPQEFLAAGA
WP_368533742.1:1-330/1-330 LWLAWSLAKPARKLKNAADEVAQGNLRQHPELESGPQEFLAAGT
WP_435336020.1:13-334/1-322 LWLAWSLAKPARKLKNAADEVAQGNLRQHPELEAGPQEFLAAGA
WP_127958719.1:1-452/1-452 LWLAWSLAKPARKLKQAADQVALGNLKLHPELEHGPQEFVATGA
MFA1647144.1:1-350/1-350 LWLAWSLAKPARKLKNAADEVAQGNLRQHPELEAGPQEFLAAGA
WP_346303673.1:1-394/1-394 LWLAWSLARPARKLKHAADEVASGNLRQHPELESGPQEFLAAGS
WP_372436122.1:1-402/1-402 VWLSWSLAKPARKLKNAADDVAKGNLRPHPELETGPQEFLAAGT
WP_047782262.1:4-459/1-456 LWLAWSLAKPARKLKQAADEVARGNLRESPELEFGPLEFRAAGA
WP_092521251.1:1-459/1-459 LWLAWSLAKPARKLKNAADDVAKGNLRQHPELESGPQEFLATGS
PVW76916.1:1-343/1-343 LWLAWSLAKPARKLKNAADEVAQGNLRQHPELEAGPQEFLAAGA
WP_045960191.1:1-460/1-460 LWLAWSLAKPARKLKNAADDVAKGNLRQHPELESGPQEFLATGS
WP_347078317.1:1-307/1-307 LWLAWSLAKPARKLKNAADEVAQGNLRQHPELEAGPQEFLAAGA
CCO80735.1:2-377/1-376 LWLAWSLAKPARKLKHAADDVAAGNLRQRPELESGPQEFLAAGA
WP_079843909.1:1-311/1-311 LWLAWSLAKPARKLKNAADEVAQGNLRQHPELEAGPQEFLAAGA
WP_071609038.1:1-382/1-382 LWLAWSLAKPARKLKNAADDVARGNLKQHPELEAGPQEFLATGA
WP_366980497.1:1-316/1-316 LWLAWSLAKPARKLKNAADEVAQGNLRQHPELEAGPQEFLAAGA
ETO49402.1:1-392/1-392 LWLAWSLAKPARKLKNAADDVARGNLKQHPELESGPQEFLATGA
STV97083.1:1-345/1-345 LWLAWSLAKPARKLKNAADEVAQGNLRQHPELEAGPQEFLAAGT
WP_272660007.1:1-382/1-382 LWLSWSLARPARKLKMAADDVAKGNLRPHPELEAGPQEFLSAGN
WP_369072758.1:1-302/1-302 LWLAWSLAKPARKLKNAADEVAQGNLRQHPELEAGPQEFLAAGA
WP_080101514.1:1-305/1-305 LWLAWSLAKPARKLKNAADEVAQGNLRQHPELEAGPQEFLAAGA
VDZ70361.1:1-340/1-340 LWLAWSLAKPARKLKNAADEVAQGNLRQHPELEAGPQEFLAAGA
Consensus
LWLAWSLAKPARKLKNAADEVAQGNLRQHPELEAGPQEFLAAGA
Quality

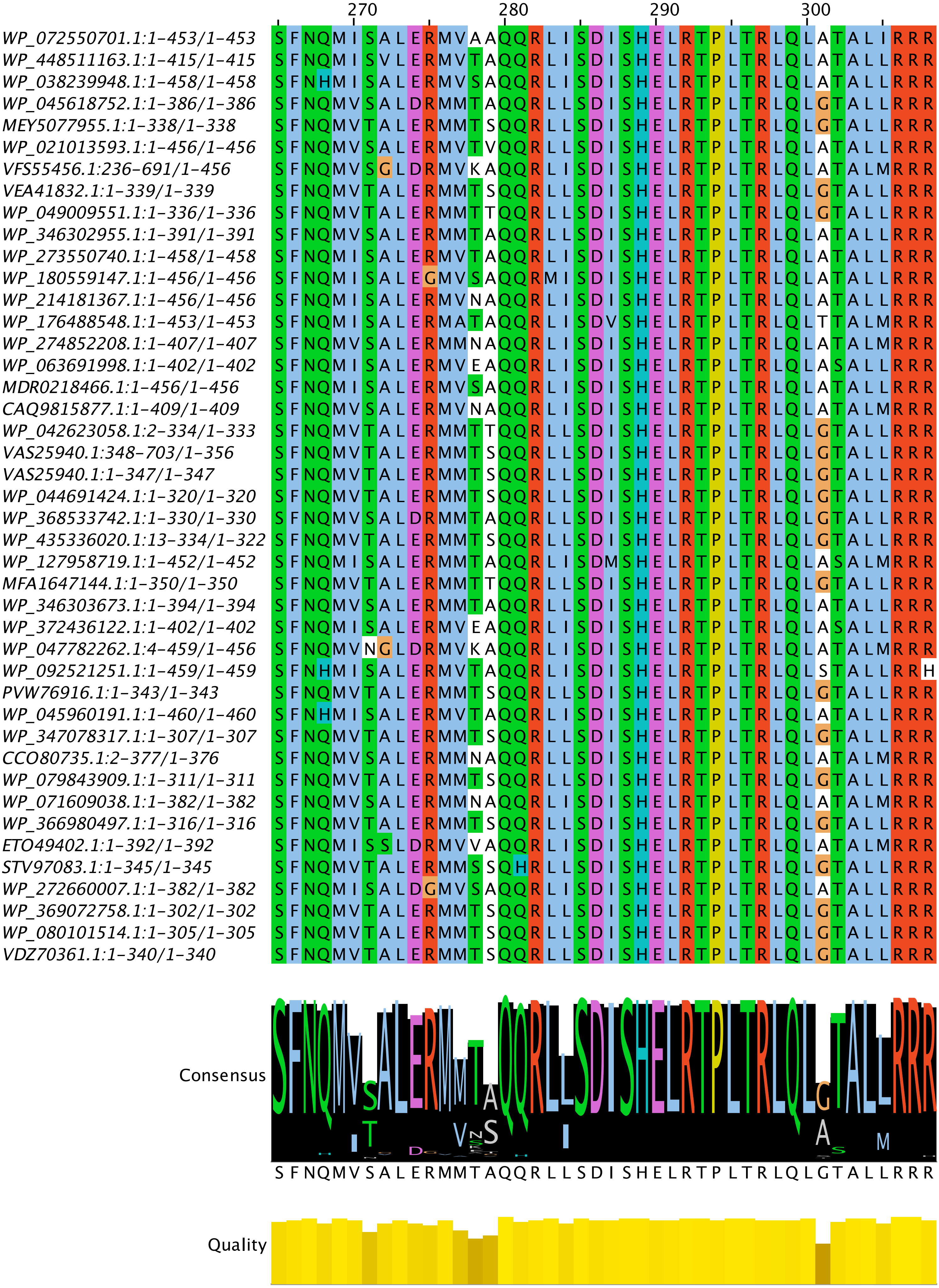

270 280 290 300
WP_072550701.1:1-453/1-453 SFNQMISALERMVAAQQRLISDISHELRTPLTRLQLATALIRRR
WP_448511163.1:1-415/1-415 SFNQMISVLERMVTAQQRLISDISHELRTPLTRLQLATALLRRR
WP_038239948.1:1-458/1-458 SFNHMISALERMVSAQQRLISDISHELRTPLTRLQLATALLRRR
WP_045618752.1:1-386/1-386 SFNQMVSALDRMMTAQQRLLSDISHELRTPLTRLQLGTALLRRR
MEY5077955.1:1-338/1-338 SFNQMVTALERMMTSQQRLLSDISHELRTPLTRLQLGTALLRRR
WP_021013593.1:1-456/1-456 SFNQMVSALERMVTVQQRLLSDISHELRTPLTRLQLATALLRRR
VFS55456.1:236-691/1-456 SFNQMVSGLDRMVKAQQRLISDISHELRTPLTRLQLATALMRRR
VEA41832.1:1-339/1-339 SFNQMVTALERMMTSQQRLLSDISHELRTPLTRLQLGTALLRRR
WP_049009551.1:1-336/1-336 SFNQMVTALERMMTTQQRLLSDISHELRTPLTRLQLGTALLRRR
WP_346302955.1:1-391/1-391 SFNQMVSALERMMTAQQRLLSDISHELRTPLTRLQLATALLRRR
WP_273550740.1:1-458/1-458 SFNQMISALERMVTAQQRLISDISHELRTPLTRLQLATALLRRR
WP_180559147.1:1-456/1-456 SFNQMISALEGMVSAQQRMISDISHELRTPLTRLQLATALLRRR
WP_214181367.1:1-456/1-456 SFNQMISALERMVNAQQRLISDISHELRTPLTRLQLATALLRRR
WP_176488548.1:1-453/1-453 SFNQMISALERMATAQQRLISDVSHELRTPLTRLQLTTALMRRR
WP_274852208.1:1-407/1-407 SFNQMVSALERMMNAQQRLISDISHELRTPLTRLQLATALMRRR
WP_063691998.1:1-402/1-402 SFNQMISALERMVEAQQRLISDISHELRTPLTRLQLASALLRRR
MDR0218466.1:1-456/1-456 SFNQMISALERMVSAQQRLISDISHELRTPLTRLQLATALLRRR
CAQ9815877.1:1-409/1-409 SFNQMVSALERMVNAQQRLISDISHELRTPLTRLQLATALMRRR
WP_042623058.1:2-334/1-333 SFNQMVTALERMMTTQQRLLSDISHELRTPLTRLQLGTALLRRR
VAS25940.1:348-703/1-356 SFNQMVTALERMMTSQQRLLSDISHELRTPLTRLQLGTALLRRR
VAS25940.1:1-347/1-347 SFNQMVTALERMMTSQQRLLSDISHELRTPLTRLQLGTALLRRR
WP_044691424.1:1-320/1-320 SFNQMVTALERMMTSQQRLLSDISHELRTPLTRLQLGTALLRRR
WP_368533742.1:1-330/1-330 SFNQMVSALDRMMTAQQRLLSDISHELRTPLTRLQLGTALLRRR
WP_435336020.1:13-334/1-322 SFNQMVTALERMMTSQQRLLSDISHELRTPLTRLQLGTALLRRR
WP_127958719.1:1-452/1-452 SFNQMISALERMMTAQQRLISDMSHELRTPLTRLQLASALMRRR
MFA1647144.1:1-350/1-350 SFNQMVTALERMMTTQQRLLSDISHELRTPLTRLQLGTALLRRR
WP_346303673.1:1-394/1-394 SFNQMVSALERMMTAQQRLLSDISHELRTPLTRLQLATALLRRR
WP_372436122.1:1-402/1-402 SFNQMISALERMVEAQQRLISDISHELRTPLTRLQLASALLRRR
WP_047782262.1:4-459/1-456 SFNQMVNGLDRMVKAQQRLISDISHELRTPLTRLQLATALMRRR
WP_092521251.1:1-459/1-459 SFNHMISALERMVTAQQRLISDISHELRTPLTRLQLSTALLRRH
PVW76916.1:1-343/1-343 SFNQMVTALERMMTSQQRLLSDISHELRTPLTRLQLGTALLRRR
WP_045960191.1:1-460/1-460 SFNHMISALERMVTAQQRLISDISHELRTPLTRLQLATALLRRR
WP_347078317.1:1-307/1-307 SFNQMVTALERMMTSQQRLLSDISHELRTPLTRLQLGTALLRRR
CCO80735.1:2-377/1-376 SFNQMVSALERMMNAQQRLLSDISHELRTPLTRLQLATALMRRR
WP_079843909.1:1-311/1-311 SFNQMVTALERMMTSQQRLLSDISHELRTPLTRLQLGTALLRRR
WP_071609038.1:1-382/1-382 SFNQMVSALERMMNAQQRLISDISHELRTPLTRLQLATALMRRR
WP_366980497.1:1-316/1-316 SFNQMVTALERMMTSQQRLLSDISHELRTPLTRLQLGTALLRRR
ETO49402.1:1-392/1-392 SFNQMISSLDRMVVAQQRLISDISHELRTPLTRLQLATALMRRR
STV97083.1:1-345/1-345 SFNQMVTALERMMSSQHRLLSDISHELRTPLTRLQLGTALLRRR
WP_272660007.1:1-382/1-382 SFNQMISALDGMVSAQQRLISDISHELRTPLTRLQLATALLRRR
WP_369072758.1:1-302/1-302 SFNQMVTALERMMTSQQRLLSDISHELRTPLTRLQLGTALLRRR
WP_080101514.1:1-305/1-305 SFNQMVTALERMMTSQQRLLSDISHELRTPLTRLQLGTALLRRR
VDZ70361.1:1-340/1-340 SFNQMVTALERMMTSQQRLLSDISHELRTPLTRLQLGTALLRRR
Consensus
SFNQMVSALERMMTAQQRLLSDISHELRTPLTRLQLGTALLRRR
Quality

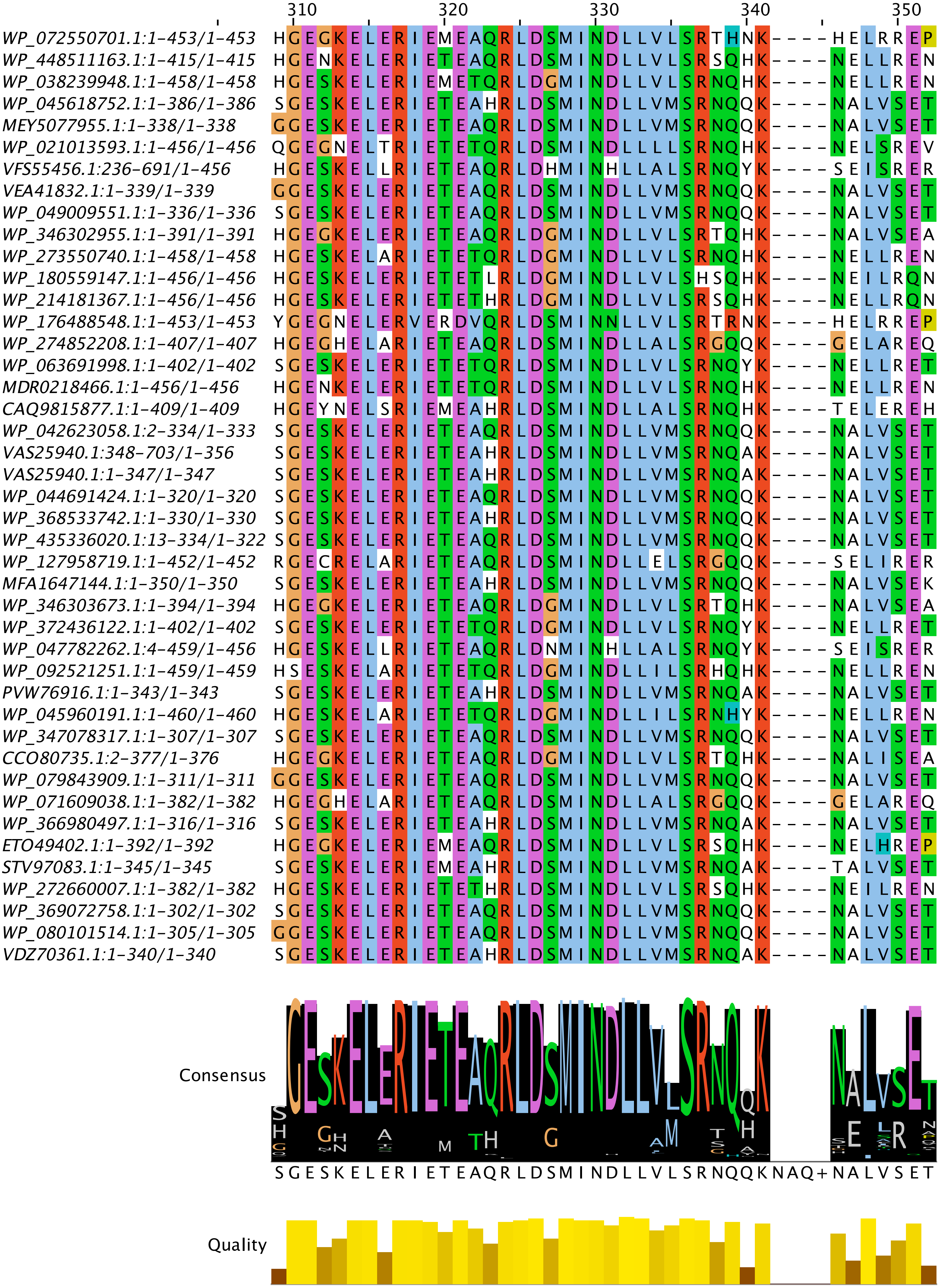

310 320 330 340 350
WP_072550701.1:1-453/1-453 HGEGKELERIEMEAQRLDSMINDLLVLSRTHNK----HELRREP
WP_448511163.1:1-415/1-415 HGENKELERIETEAQRLDSMINDLLVLSRSQHK----NELLREN
WP_038239948.1:1-458/1-458 HGESKELERIEMETQRLDGMINDLLVLSRNQHK----NELLREN
WP_045618752.1:1-386/1-386 SGESKELERIETEAHRLDSMINDLLVMSRNQQK----NALVSET
MEY5077955.1:1-338/1-338 GGESKELERIETEAQRLDSMINDLLVMSRNQQK----NALVSET
WP_021013593.1:1-456/1-456 QGEGNELTRIETETQRLDSMINDLLLLSRNQHK----NELSREV
VFS55456.1:236-691/1-456 HGESKELLRIETEAQRLDHMINHLLALSRNQYK----SEISRER
VEA41832.1:1-339/1-339 GGESKELERIETEAQRLDSMINDLLVMSRNQQK----NALVSET
WP_049009551.1:1-336/1-336 SGESKELERIETEAQRLDSMINDLLVMSRNQQK----NALVSET
WP_346302955.1:1-391/1-391 HGEGKELERIETEAQRLDGMINDLLVLSRTQHK----NALVSEA
WP_273550740.1:1-458/1-458 HGESKELARIETETQRLDGMINDLLVLSRNQHK----NELLREN
WP_180559147.1:1-456/1-456 HGESKELERIETETLRLDGMINDLLVLSHSQHK----NEILRQN
WP_214181367.1:1-456/1-456 HGESKELERIETETHRLDGMINDLLVLSRSQHK----NELLRQN
WP_176488548.1:1-453/1-453 YGEGNELERVERDVQRLDSMINNLLVLSRTRNK----HELRREP
WP_274852208.1:1-407/1-407 HGEGHELARIETEAQRLDSMINDLLALSRGQQK----GELAREQ
WP_063691998.1:1-402/1-402 SGESKELERIETETQRLDSMINDLLVLSRNQYK----NELLRET
MDR0218466.1:1-456/1-456 HGENKELERIETETQRLDSMINDLLVLSRNQHK----NELLREN
CAQ9815877.1:1-409/1-409 HGEYNELSRIEMEAHRLDSMINDLLALSRNQHK----TELEREH
WP_042623058.1:2-334/1-333 SGESKELERIETEAQRLDSMINDLLVMSRNQQK----NALVSET
VAS25940.1:348-703/1-356 SGESKELERIETEAHRLDSMINDLLVMSRNQAK----NALVSET
VAS25940.1:1-347/1-347 SGESKELERIETEAHRLDSMINDLLVMSRNQAK----NALVSET
WP_044691424.1:1-320/1-320 SGESKELERIETEAQRLDSMINDLLVMSRNQQK----NALVSET
WP_368533742.1:1-330/1-330 SGESKELERIETEAHRLDSMINDLLVMSRNQQK----NALVSET
WP_435336020.1:13-334/1-322 SGESKELERIETEAQRLDSMINDLLVMSRNQQK----NALVSET
WP_127958719.1:1-452/1-452 RGECRELARIETEAQRLDSMINDLLELSRGQQK----SELIRER
MFA1647144.1:1-350/1-350 SGESKELERIETEAHRLDSMINDLLVMSRNQQK----NALVSEK
WP_346303673.1:1-394/1-394 HGEGKELERIETEAQRLDGMINDLLVLSRTQHK----NALVSEA
WP_372436122.1:1-402/1-402 SGESKELERIETETQRLDGMINDLLVLSRNQYK----NELLRET
WP_047782262.1:4-459/1-456 HGESKELLRIETEAQRLDNMINHLLALSRNQYK----SEISRER
WP_092521251.1:1-459/1-459 HSESKELARIETETQRLDGMINDLLILSRHQHK----NELLREN
PVW76916.1:1-343/1-343 SGESKELERIETEAHRLDSMINDLLVMSRNQAK----NALVSET
WP_045960191.1:1-460/1-460 HGESKELARIETETQRLDGMINDLLILSRNHYK----NELLREN
WP_347078317.1:1-307/1-307 SGESKELERIETEAQRLDSMINDLLVMSRNQQK----NALVSET
CCO80735.1:2-377/1-376 HGEGKELERIETEAQRLDGMINDLLVLSRTQHK----NALISEA
WP_079843909.1:1-311/1-311 GGESKELERIETEAQRLDSMINDLLVMSRNQQK----NALVSET
WP_071609038.1:1-382/1-382 HGEGHELARIETEAQRLDSMINDLLALSRGQQK----GELAREQ
WP_366980497.1:1-316/1-316 SGESKELERIETEAHRLDSMINDLLVMSRNQAK----NALVSET
ETO49402.1:1-392/1-392 HGEGKELERIEMEAQRLDSMINDLLVLSRSQHK----NELHREP
STV97083.1:1-345/1-345 SGESKELERIEMEAHRLDSMINDLLVMSRNQAK----TALVSET
WP_272660007.1:1-382/1-382 HGESKELERIETETHRLDSMINDLLVLSRSQHK----NEILREN
WP_369072758.1:1-302/1-302 SGESKELERIETEAQRLDSMINDLLVMSRNQQK----NALVSET
WP_080101514.1:1-305/1-305 GGESKELERIETEAQRLDSMINDLLVMSRNQQK----NALVSET
VDZ70361.1:1-340/1-340 SGESKELERIETEAHRLDSMINDLLVMSRNQAK----NALVSET
Consensus
SGESKELERIETEAQRLDSMINDLLVLSRNQQKNAQ+NALVSET
Quality

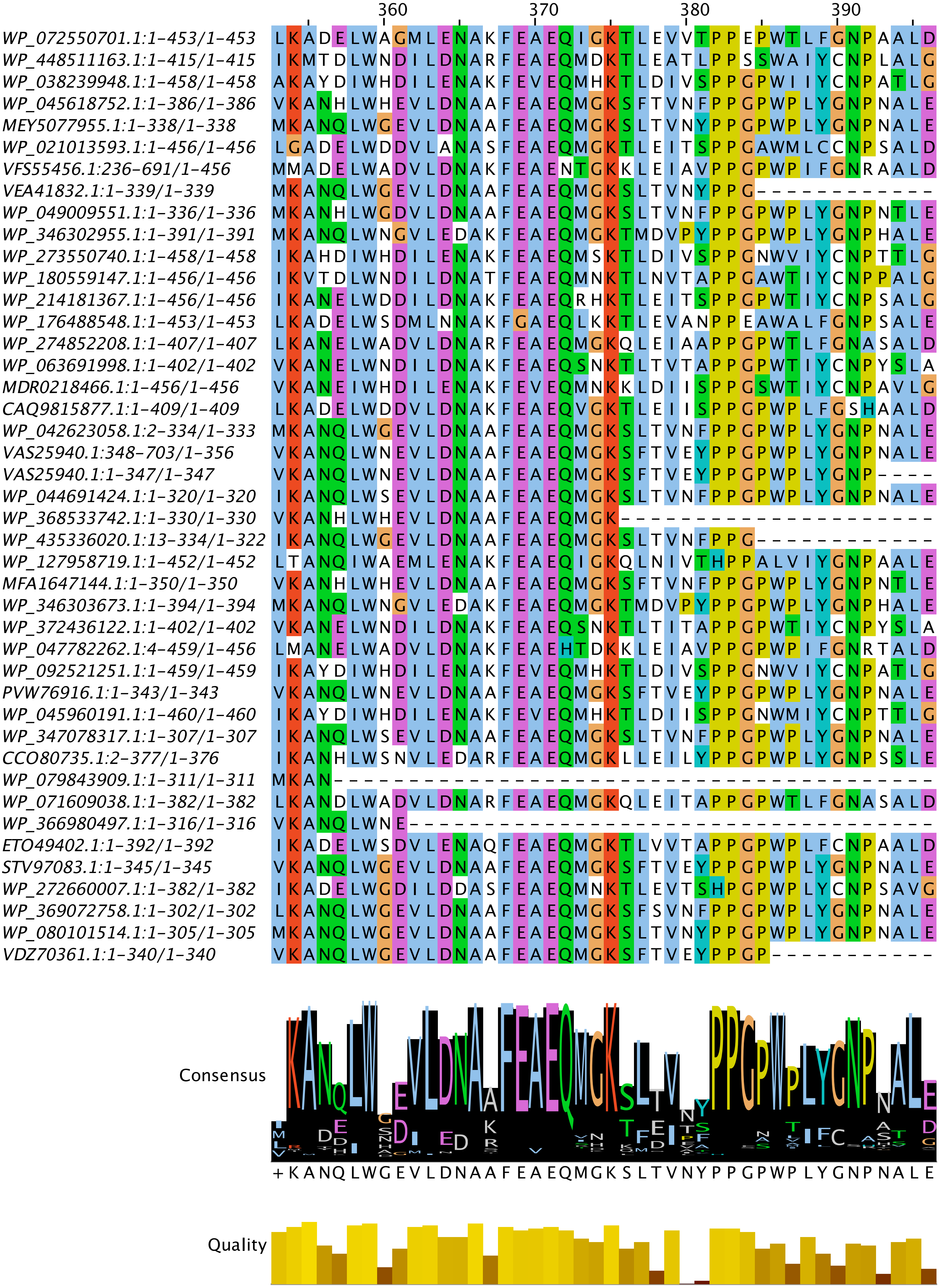

360 370 380 390
WP_072550701.1:1-453/1-453 LKADELWAGMLENAKFEAEQIGKTLEVVTPPEPWTLFGNPAALD
WP_448511163.1:1-415/1-415 IKMTDLWNDILDNARFEAEQMDKTLEATLPPSSWAIYCNPLALG
WP_038239948.1:1-458/1-458 AKAYDIWHDILENAKFEVEQMHKTLDIVSPPGPWIIYCNPATLG
WP_045618752.1:1-386/1-386 VKANHLWHEVLDNAAFEAEQMGKSFTVNFPPGPWPLYGNPNALE
MEY5077955.1:1-338/1-338 MKANQLWGEVLDNAAFEAEQMGKSLTVNYPPGPWPLYGNPNALE
WP_021013593.1:1-456/1-456 LGADELWDDVLANASFEAEQMGKTLEITSPPGAWMLCCNPSALD
VFS55456.1:236-691/1-456 MMADELWADVLDNAKFEAENTGKKLEIAVPPGPWPIFGNRAALD
VEA41832.1:1-339/1-339 MKANQLWGEVLDNAAFEAEQMGKSLTVNYPPG------------
WP_049009551.1:1-336/1-336 MKANHLWGDVLDNAAFEAEQMGKSLTVNFPPGPWPLYGNPNTLE
WP_346302955.1:1-391/1-391 MKANQLWNGVLEDAKFEAEQMGKTMDVPYPPGPWPLYGNPHALE
WP_273550740.1:1-458/1-458 IKAHDIWHDILENAKFEAEQMSKTLDIVSPPGNWVIYCNPTTLG
WP_180559147.1:1-456/1-456 IKVTDLWNDILDNATFEAEQMNKTLNVTAPPGAWTIYCNPPALG
WP_214181367.1:1-456/1-456 IKANELWDDILDNAKFEAEQRHKTLEITSPPGPWTIYCNPSALG
WP_176488548.1:1-453/1-453 LKADELWSDMLNNAKFGAEQLKKTLEVANPPEAWALFGNPSALE
WP_274852208.1:1-407/1-407 LKANELWADVLDNARFEAEQMGKQLEIAAPPGPWTLFGNASALD
WP_063691998.1:1-402/1-402 VKANELWNDILDNAKFEAEQSNKTLTVTAPPGPWTIYCNPYSLA
MDR0218466.1:1-456/1-456 VKANEIWHDILENAKFEVEQMNKKLDIISPPGSWTIYCNPAVLG
CAQ9815877.1:1-409/1-409 LKADELWDDVLDNAKFEAEQVGKTLEIISPPGPWPLFGSHAALD
WP_042623058.1:2-334/1-333 MKANQLWGEVLDNAAFEAEQMGKSLTVNFPPGPWPLYGNPNALE
VAS25940.1:348-703/1-356 VKANQLWNEVLDNAAFEAEQMGKSFTVEYPPGPWPLYGNPNALE
VAS25940.1:1-347/1-347 VKANQLWNEVLDNAAFEAEQMGKSFTVEYPPGPWPLYGNP----
WP_044691424.1:1-320/1-320 IKANQLWSEVLDNAAFEAEQMGKSLTVNFPPGPWPLYGNPNALE
WP_368533742.1:1-330/1-330 VKANHLWHEVLDNAAFEAEQMGK---------------------
WP_435336020.1:13-334/1-322 IKANQLWGEVLDNAAFEAEQMGKSLTVNFPPG------------
WP_127958719.1:1-452/1-452 LTANQIWAEMLENAKFEAEQIGKQLNIVTHPPALVIYGNPAALE
MFA1647144.1:1-350/1-350 VKANHLWHEVLDNAAFEAEQMGKSFTVNFPPGPWPLYGNPNTLE
WP_346303673.1:1-394/1-394 MKANQLWNGVLEDAKFEAEQMGKTMDVPYPPGPWPLYGNPHALE
WP_372436122.1:1-402/1-402 VKANELWNDILDNAKFEAEQSNKTLTITAPPGPWTIYCNPYSLA
WP_047782262.1:4-459/1-456 LMANELWADVLDNAKFEAEHTDKKLEIAVPPGPWPIFGNRTALD
WP_092521251.1:1-459/1-459 IKAYDIWHDILENAKFEVEQMHKTLDIVSPPGNWVIYCNPATLG
PVW76916.1:1-343/1-343 VKANQLWNEVLDNAAFEAEQMGKSFTVEYPPGPWPLYGNPNALE
WP_045960191.1:1-460/1-460 IKAYDIWHDILENAKFEVEQMHKTLDIISPPGNWMIYCNPTTLG
WP_347078317.1:1-307/1-307 IKANQLWSEVLDNAAFEAEQMGKSLTVNFPPGPWPLYGNPNALE
CCO80735.1:2-377/1-376 IKANHLWSNVLEDARFEAEQMGKLLEILYPPGPWPLYGNPSSLE
WP_079843909.1:1-311/1-311 MKAN----------------------------------------
WP_071609038.1:1-382/1-382 LKANDLWADVLDNARFEAEQMGKQLEITAPPGPWTLFGNASALD
WP_366980497.1:1-316/1-316 VKANQLWNE-----------------------------------
ETO49402.1:1-392/1-392 IKADELWSDVLENAQFEAEQMGKTLVVTAPPGPWPLFCNPAALD
STV97083.1:1-345/1-345 VKANQLWGEVLDNAAFEAEQMGKSFTVEYPPGPWPLYGNPNALE
WP_272660007.1:1-382/1-382 IKADELWGDILDDASFEAEQMNKTLEVTSHPGPWPLYCNPSAVG
WP_369072758.1:1-302/1-302 LKANQLWGEVLDNAAFEAEQMGKSFSVNFPPGPWPLYGNPNALE
WP_080101514.1:1-305/1-305 MKANQLWGEVLDNAAFEAEQMGKSLTVNYPPGPWPLYGNPNALE
VDZ70361.1:1-340/1-340 VKANQLWGEVLDNAAFEAEQMGKSFTVEYPPGP-----------
Consensus
+KANQLWGEVLDNAAFEAEQMGKSLTVNYPPGPWPLYGNPNALE
Quality

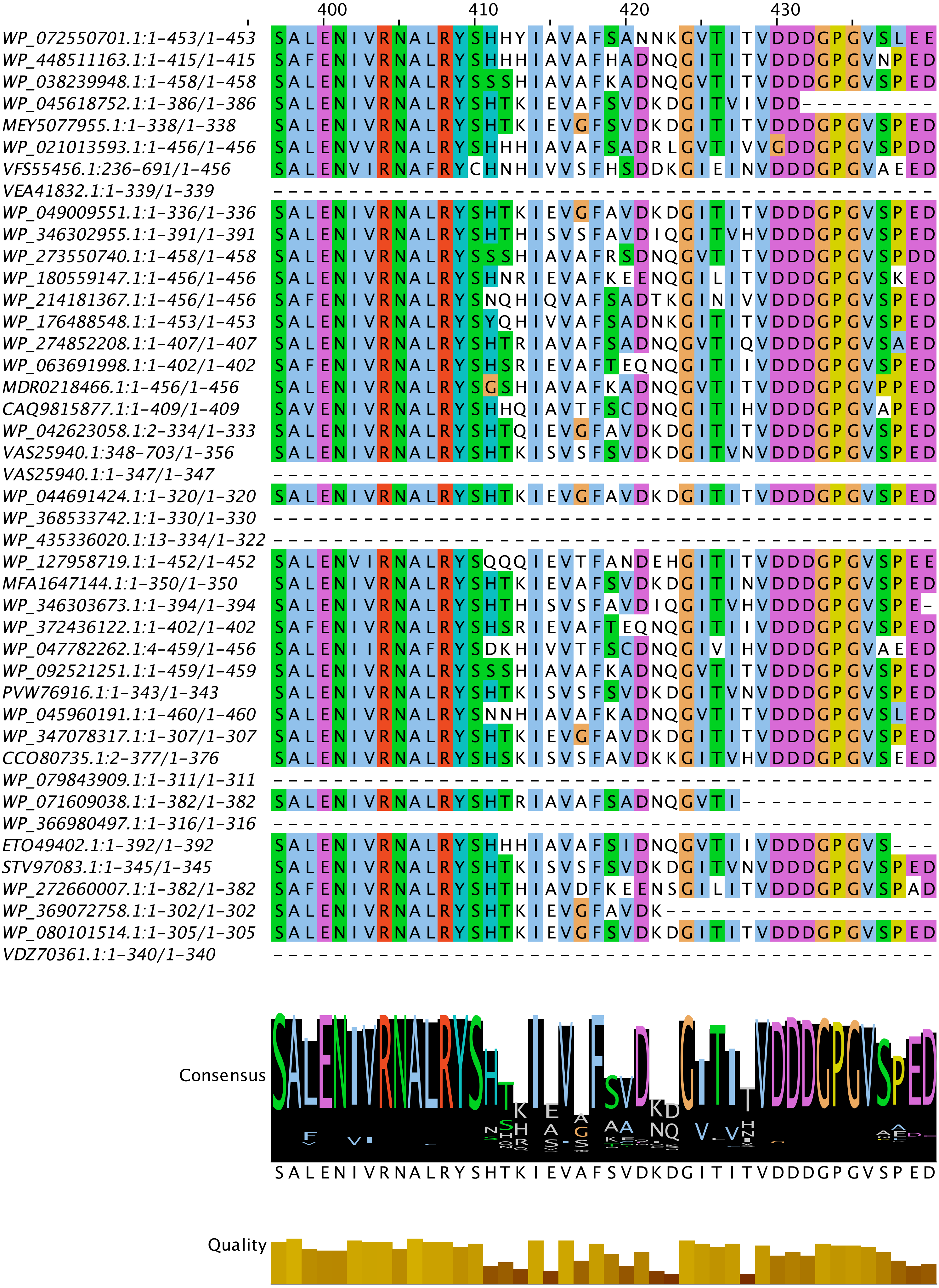

400 410 420 430
WP_072550701.1:1-453/1-453 SALENIVRNALRYSHHYIAVAFSANNKGVTITVDDDGPGVSLEE
WP_448511163.1:1-415/1-415 SAFENIVRNALRYSHHHIAVAFHADNQGITITVDDDGPGVNPED
WP_038239948.1:1-458/1-458 SALENIVRNALRYSSSHIAVAFKADNQGVTITVDDDGPGVSPED
WP_045618752.1:1-386/1-386 SALENIVRNALRYSHTKIEVAFSVDKDGITVIVDD---------
MEY5077955.1:1-338/1-338 SALENIVRNALRYSHTKIEVGFSVDKDGITITVDDDGPGVSPED
WP_021013593.1:1-456/1-456 SALENVVRNALRYSHHHIAVAFSADRLGVTIVVGDDGPGVSPDD
VFS55456.1:236-691/1-456 SALENVIRNAFRYCHNHIVVSFHSDDKGIEINVDDDGPGVAEED
VEA41832.1:1-339/1-339 --------------------------------------------
WP_049009551.1:1-336/1-336 SALENIVRNALRYSHTKIEVGFAVDKDGITITVDDDGPGVSPED
WP_346302955.1:1-391/1-391 SALENIVRNALRYSHTHISVSFAVDIQGITVHVDDDGPGVSPED
WP_273550740.1:1-458/1-458 SALENIVRNALRYSSSHIAVAFRSDNQGVTITVDDDGPGVSPDD
WP_180559147.1:1-456/1-456 SALENIVRNALRYSHNRIEVAFKEENQGILITVDDDGPGVSKED
WP_214181367.1:1-456/1-456 SAFENIVRNALRYSNQHIQVAFSADTKGINIVVDDDGPGVSPED
WP_176488548.1:1-453/1-453 SALENIVRNALRYSYQHIVVAFSADNKGITITVDDDGPGVSPED
WP_274852208.1:1-407/1-407 SALENIVRNALRYSHTRIAVAFSADNQGVTIQVDDDGPGVSAED
WP_063691998.1:1-402/1-402 SAFENIVRNALRYSHSRIEVAFTEQNQGITIIVDDDGPGVSPED
MDR0218466.1:1-456/1-456 SALENIVRNALRYSGSHIAVAFKADNQGVTITVDDDGPGVPPED
CAQ9815877.1:1-409/1-409 SAVENIVRNALRYSHHQIAVTFSCDNQGITIHVDDDGPGVAPED
WP_042623058.1:2-334/1-333 SALENIVRNALRYSHTQIEVGFAVDKDGITITVDDDGPGVSPED
VAS25940.1:348-703/1-356 SALENIVRNALRYSHTKISVSFSVDKDGITVNVDDDGPGVSPED
VAS25940.1:1-347/1-347 --------------------------------------------
WP_044691424.1:1-320/1-320 SALENIVRNALRYSHTKIEVGFAVDKDGITITVDDDGPGVSPED
WP_368533742.1:1-330/1-330 --------------------------------------------
WP_435336020.1:13-334/1-322 --------------------------------------------
WP_127958719.1:1-452/1-452 SALENVIRNALRYSQQQIEVTFANDEHGITITVDDDGPGVSPEE
MFA1647144.1:1-350/1-350 SALENIVRNALRYSHTKIEVAFSVDKDGITINVDDDGPGVSPED
WP_346303673.1:1-394/1-394 SALENIVRNALRYSHTHISVSFAVDIQGITVHVDDDGPGVSPE-
WP_372436122.1:1-402/1-402 SAFENIVRNALRYSHSRIEVAFTEQNQGITIIVDDDGPGVSPED
WP_047782262.1:4-459/1-456 SALENIIRNAFRYSDKHIVVTFSCDNQGIVIHVDDDGPGVAEED
WP_092521251.1:1-459/1-459 SALENIVRNALRYSSSHIAVAFKADNQGVTITVDDDGPGVSPED
PVW76916.1:1-343/1-343 SALENIVRNALRYSHTKISVSFSVDKDGITVNVDDDGPGVSPED
WP_045960191.1:1-460/1-460 SALENIVRNALRYSNNHIAVAFKADNQGVTITVDDDGPGVSLED
WP_347078317.1:1-307/1-307 SALENIVRNALRYSHTKIEVGFAVDKDGITITVDDDGPGVSPED
CCO80735.1:2-377/1-376 SALENIVRNALRYSHSKISVSFAVDKKGITVHVDDDGPGVSEED
WP_079843909.1:1-311/1-311 --------------------------------------------
WP_071609038.1:1-382/1-382 SALENIVRNALRYSHTRIAVAFSADNQGVTI-------------
WP_366980497.1:1-316/1-316 --------------------------------------------
ETO49402.1:1-392/1-392 SALENIVRNALRYSHHHIAVAFSIDNQGVTIIVDDDGPGVS---
STV97083.1:1-345/1-345 SALENIVRNALRYSHTKISVSFSVDKDGITVNVDDDGPGVSPED
WP_272660007.1:1-382/1-382 SAFENIVRNALRYSHTHIAVDFKEENSGILITVDDDGPGVSPAD
WP_369072758.1:1-302/1-302 SALENIVRNALRYSHTKIEVGFAVDK------------------
WP_080101514.1:1-305/1-305 SALENIVRNALRYSHTKIEVGFSVDKDGITITVDDDGPGVSPED
VDZ70361.1:1-340/1-340 --------------------------------------------
Consensus
SALENIVRNALRYSHTKIEVAFSVDKDGITITVDDDGPGVSPED
Quality

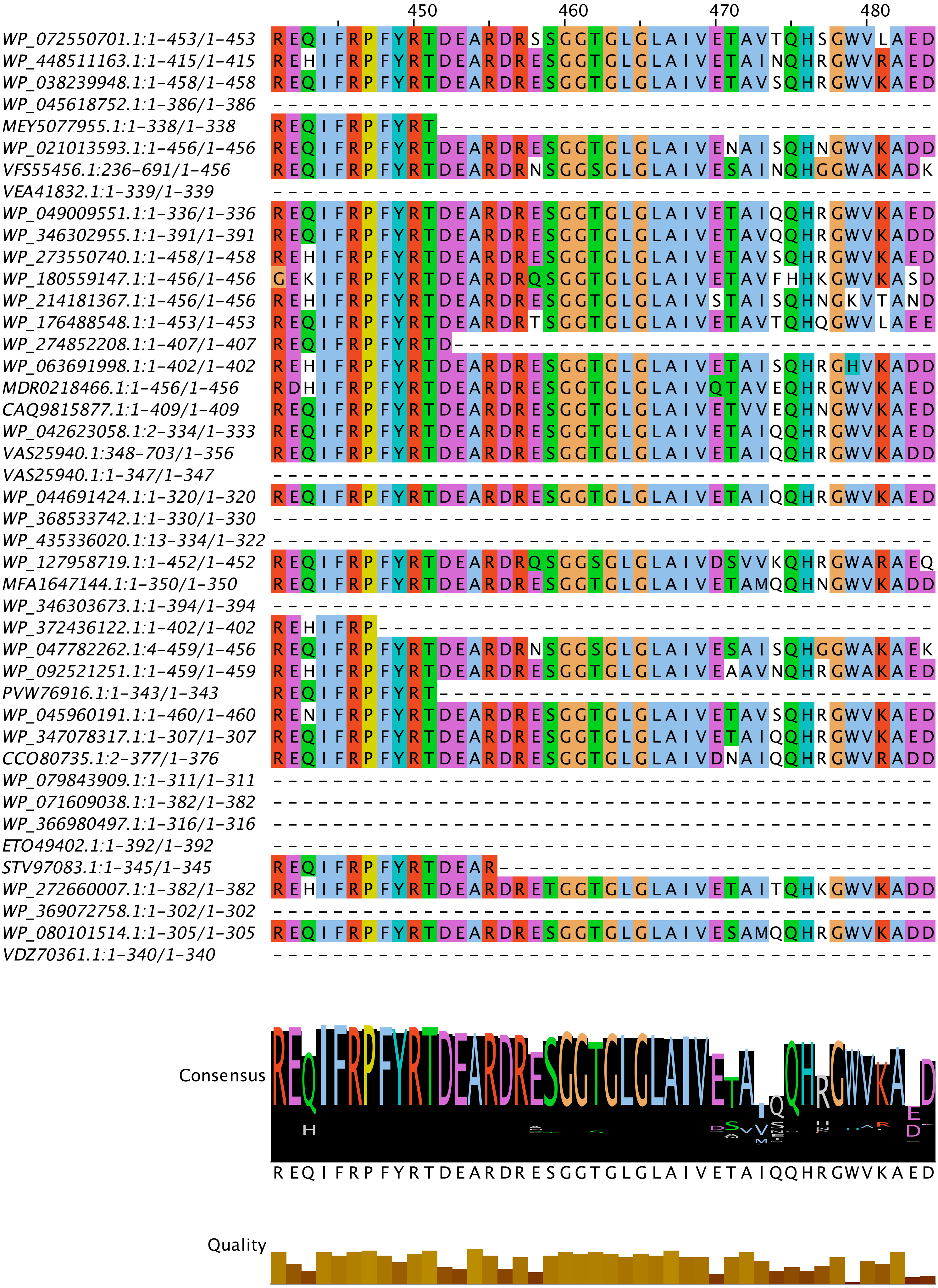

450 460 470 480
WP_072550701.1:1-453/1-453 REQIFRPFYRTDEARDRSSGGTGLGLAIVETAVTQHSGWVLAED
WP_448511163.1:1-415/1-415 REHIFRPFYRTDEARDRESGGTGLGLAIVETAINQHRGWVRAED
WP_038239948.1:1-458/1-458 REQIFRPFYRTDEARDRESGGTGLGLAIVETAVSQHRGWVKAED
WP_045618752.1:1-386/1-386 --------------------------------------------
MEY5077955.1:1-338/1-338 REQIFRPFYRT---------------------------------
WP_021013593.1:1-456/1-456 REQIFRPFYRTDEARDRESGGTGLGLAIVENAISQHNGWVKADD
VFS55456.1:236-691/1-456 REQIFRPFYRTDEARDRNSGGSGLGLAIVESAINQHGGWAKADK
VEA41832.1:1-339/1-339 --------------------------------------------
WP_049009551.1:1-336/1-336 REQIFRPFYRTDEARDRESGGTGLGLAIVETAIQQHRGWVKAED
WP_346302955.1:1-391/1-391 REQIFRPFYRTDEARDRESGGTGLGLAIVETAVQQHRGWVKADD
WP_273550740.1:1-458/1-458 REHIFRPFYRTDEARDRESGGTGLGLAIVETAVSQHRGWVKAED
WP_180559147.1:1-456/1-456 GEKIFRPFYRTDEARDRQSGGTGLGLAIVETAVFHHKGWVKASD
WP_214181367.1:1-456/1-456 REHIFRPFYRTDEARDRESGGTGLGLAIVSTAISQHNGKVTAND
WP_176488548.1:1-453/1-453 REQIFRPFYRTDEARDRTSGGTGLGLAIVETAVTQHQGWVLAEE
WP_274852208.1:1-407/1-407 REQIFRPFYRTD--------------------------------
WP_063691998.1:1-402/1-402 REHIFRPFYRTDEARDRESGGTGLGLAIVETAISQHRGHVKADD
MDR0218466.1:1-456/1-456 RDHIFRPFYRTDEARDRESGGTGLGLAIVQTAVEQHRGWVKAED
CAQ9815877.1:1-409/1-409 REQIFRPFYRTDEARDRESGGTGLGLAIVETVVEQHNGWVKAED
WP_042623058.1:2-334/1-333 REQIFRPFYRTDEARDRESGGTGLGLAIVETAIQQHRGWVKAED
VAS25940.1:348-703/1-356 REQIFRPFYRTDEARDRESGGTGLGLAIVETAIQQHRGWVKADD
VAS25940.1:1-347/1-347 --------------------------------------------
WP_044691424.1:1-320/1-320 REQIFRPFYRTDEARDRESGGTGLGLAIVETAIQQHRGWVKAED
WP_368533742.1:1-330/1-330 --------------------------------------------
WP_435336020.1:13-334/1-322 --------------------------------------------
WP_127958719.1:1-452/1-452 REQIFRPFYRTDEARDRQSGGSGLGLAIVDSVVKQHRGWARAEQ
MFA1647144.1:1-350/1-350 REQIFRPFYRTDEARDRESGGTGLGLAIVETAMQQHNGWVKADD
WP_346303673.1:1-394/1-394 --------------------------------------------
WP_372436122.1:1-402/1-402 REHIFRP-------------------------------------
WP_047782262.1:4-459/1-456 REQIFRPFYRTDEARDRNSGGSGLGLAIVESAISQHGGWAKAEK
WP_092521251.1:1-459/1-459 REHIFRPFYRTDEARDRESGGTGLGLAIVEAAVNQHRGWAKAED
PVW76916.1:1-343/1-343 REQIFRPFYRT---------------------------------
WP_045960191.1:1-460/1-460 RENIFRPFYRTDEARDRESGGTGLGLAIVETAVSQHRGWVKAED
WP_347078317.1:1-307/1-307 REQIFRPFYRTDEARDRESGGTGLGLAIVETAIQQHRGWVKAED
CCO80735.1:2-377/1-376 REQIFRPFYRTDEARDRESGGTGLGLAIVDNAIQQHRGWVRADD
WP_079843909.1:1-311/1-311 --------------------------------------------
WP_071609038.1:1-382/1-382 --------------------------------------------
WP_366980497.1:1-316/1-316 --------------------------------------------
ETO49402.1:1-392/1-392 --------------------------------------------
STV97083.1:1-345/1-345 REQIFRPFYRTDEAR-----------------------------
WP_272660007.1:1-382/1-382 REHIFRPFYRTDEARDRETGGTGLGLAIVETAITQHKGWVKADD
WP_369072758.1:1-302/1-302 --------------------------------------------
WP_080101514.1:1-305/1-305 REQIFRPFYRTDEARDRESGGTGLGLAIVESAMQQHRGWVKADD
VDZ70361.1:1-340/1-340 --------------------------------------------
Consensus
REQIFRPFYRTDEARDRESGGTGLGLAIVETAIQQHRGWVKAED
Quality

| | 490 500 |
|---|---|
| *WP_072550701.1:1-453/1-453* | SQLGGLRLIIWLPI---- |
| *WP_448511163.1:1-415/1-415* | SPLGGLRLVIWLPLHGR- |
| *WP_038239948.1:1-458/1-458* | SPLGGLRLVIWLPLHGR- |
| *WP_045618752.1:1-386/1-386* | ------------------ |
| *MEY5077955.1:1-338/1-338* | ------------------ |
| *WP_021013593.1:1-456/1-456* | SPLGGLQLTIWLPLYQR- |
| *VFS55456.1:236-691/1-456* | SPLGGLRLTIWLPVYVR- |
| *VEA41832.1:1-339/1-339* | ------------------ |
| *WP_049009551.1:1-336/1-336* | SPLGGLRLVIWLPLYKRS |
| *WP_346302955.1:1-391/1-391* | SPLGGLRLTLWLPLY--- |
| *WP_273550740.1:1-458/1-458* | SPLGGLRLMIWLPLHGR- |
| *WP_180559147.1:1-456/1-456* | SPLGGLRLRLWLPLHGR- |
| *WP_214181367.1:1-456/1-456* | SPLGGLRLEIWLPLHPR- |
| *WP_176488548.1:1-453/1-453* | SQLGGLRLIMWLPV---- |
| *WP_274852208.1:1-407/1-407* | ------------------ |
| *WP_063691998.1:1-402/1-402* | SPLGGLRVEIWLP----- |
| *MDR0218466.1:1-456/1-456* | SPLGGLRLMIWLPLHGR- |
| *CAQ9815877.1:1-409/1-409* | SPLGGLRLTLWLPLYTR- |
| *WP_042623058.1:2-334/1-333* | SPLGGLRLVIWLPLYKRS |
| *VAS25940.1:348-703/1-356* | SPLGGLRLTIWLPLYKRT |
| *VAS25940.1:1-347/1-347* | ------------------ |
| *WP_044691424.1:1-320/1-320* | SPLGGLRLVIWLPLYKRS |
| *WP_368533742.1:1-330/1-330* | ------------------ |
| *WP_435336020.1:13-334/1-322* | ------------------ |
| *WP_127958719.1:1-452/1-452* | SRLGGLRLLIWLPF---- |
| *MFA1647144.1:1-350/1-350* | SPLGGLRLTLWLPLYKRS |
| *WP_346303673.1:1-394/1-394* | ------------------ |
| *WP_372436122.1:1-402/1-402* | ------------------ |
| *WP_047782262.1:4-459/1-456* | SPLGGLRLTIWLPLYLR- |
| *WP_092521251.1:1-459/1-459* | SPLGGLRLVIWLPLHGR- |
| *PVW76916.1:1-343/1-343* | ------------------ |
| *WP_045960191.1:1-460/1-460* | SPLGGLRLVIWLPLHGR- |
| *WP_347078317.1:1-307/1-307* | SPLGGLRLVIWLPLYKRS |
| *CCO80735.1:2-377/1-376* | SPLGGLRLTIWLPLY--- |
| *WP_079843909.1:1-311/1-311* | ------------------ |
| *WP_071609038.1:1-382/1-382* | ------------------ |
| *WP_366980497.1:1-316/1-316* | ------------------ |
| *ETO49402.1:1-392/1-392* | ------------------ |
| *STV97083.1:1-345/1-345* | ------------------ |
| *WP_272660007.1:1-382/1-382* | SPLGGLRLQIWLPEHGR- |
| *WP_369072758.1:1-302/1-302* | ------------------ |
| *WP_080101514.1:1-305/1-305* | SPLGGLRLTLWLPLYKRT |
| *VDZ70361.1:1-340/1-340* | ------------------ |

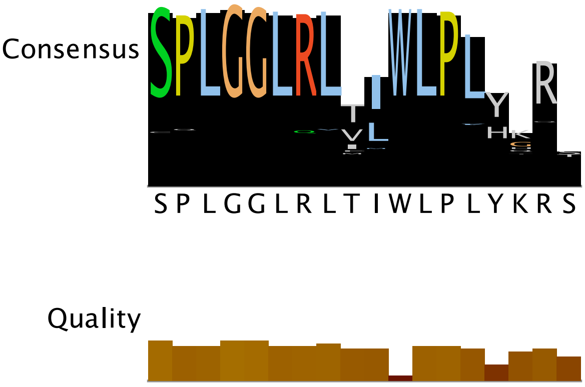
