## Supplementary material for "Phage T7 microprotein Gp1.5 modulates Cpx-mediated stress adaptation to promote infection": Table S1

| **Number** | **Description** | **Referance** |
| --- | --- | --- |
| YZ15 | DH5α, pCA24N | ^1^ |
| YZ18 | BL21 DE3 (wild type) | Lab stock |
| YZ44 | BT340, pCP20 | ^1^ |
| YZ142 | MG1655 (wild type) | ^1^ |
| YZ309 | MG1655, pWRG99 | Lab stock |
| YZ310 | DH5α, pWRG100 | Lab stock |
| YZ593 | DH5α, pBAD33 | Lab stock |
| N/A | DH5α, pBAD33-gp1.5 | ^1^ |
| N/A | DH5α, pBAD33-gp0.3 | ^1^ |
| N/A | DH5α, pBAD33-gp1.1 | ^1^ |
| N/A | DH5α, pBAD33-gp4.2 | ^1^ |
| N/A | DH5α, pBAD33-gp5.7 | ^1^ |
| N/A | DH5α, pBAD33-gp8 | ^1^ |
| N/A | DH5α, pBAD33-gp12 | ^1^ |
| YZ666 | BTH101, F-, *cya*-99, *araD*139, *galE*15, *galK*16, *rpsL*1 (StrR), *hsdR*2, *mcrA*1, *mcrB*1 | Lab stock |
| YZ796 | BTH101, pKT25, pUT18c-Zip | Lab stock |
| YZ797 | BTH101, pKT25-Zip, pUT18c-Zip | Lab stock |
| YZ1346 | MG1655, pBAD33-RBS-T7 gp1.5 suppressor-43 (*cpxA^R93S^*) | Lab stock |
| YZ1385 | DH5α, pUT18C-gp1.5 | Lab stock |
| YZ1391 | DH5α, pKT-gp1.5 | Lab stock |
| YZ1595 | DH5α, pBAD33-gp1.5 DDD(21-23)-AAA | This study |
| YZ1701 | DH5α, pUT18-gp1.5 | This study |
| YZ1702 | DH5α, pKNT25-gp1.5 | This study |
| YZ1717 | MG1655, *cpxA^R93S^* | This study |
| YZ1719 | MG1655, *cpxA ^R93::Cam-Iscel^,* pWRG99 | This study |
| YZ1721 | MG1655, *cpxA^R93S^ ΔcpxR* | This study |
| YZ1728 | MG1655, *cpxA^E91K^* | This study |
| YZ1744 | DH5α, pBADT18C-cpxA | This study |
| YZ1745 | DH5α, pBADT18N-cpxA | This study |
| YZ1746 | DH5α, pBADT25C-cpxA | This study |
| YZ1747 | DH5α, pBADT25N-cpxA | This study |
| YZ1764 | MG1655, *ΔtrxA* | Lab stock |
| YZ1765 | MG1655, *ΔcpxA::kan* | This study |
| YZ1830 | DH5α, pBAD30-gp1.5 (I9E)-flag | This study |
| YZ1831 | DH5α, pBAD30-gp1.5 (L17R)-flag | This study |
| YZ1832 | DH5α, pBAD33-gp1.5 I9E | This study |
| YZ1833 | DH5α, pBAD33-gp1.5 L17R | This study |
| YZ1849 | iVEC3, pGEN-luxCDABE-cpxPp | This study |
| YZ1871 | MG1655, *ΔcpxR* | This study |
| YZ1887 | MG1655, *ΔcpxA::kan ΔcpxR* | This study |
| YZ1910 | MG1655, *ΔcpxP::kan* | This study |
| YZ1911 | DH5α, pBAD33-gp1.5 Y3E | This study |
| YZ1912 | DH5α, pBAD33-gp1.5 L4E | This study |
| YZ1913 | DH5α, pBAD33-gp1.5 L8E | This study |
| YZ1914 | DH5α, pBAD33-gp1.5 I11E | This study |
| YZ1915 | DH5α, pBAD33-gp1.5 M5E | This study |
| YZ1916 | DH5α, pBAD33-gp1.5 P6E | This study |
| YZ1917 | DH5α, pBAD33-gp1.5 L7E | This study |
| YZ1918 | DH5α, pBAD33-gp1.5 V10E | This study |
| YZ1919 | DH5α, pBAD33-gp1.5 L15E | This study |
| YZ1920 | DH5α, pBAD33-gp1.5 L17E | This study |
| YZ1921 | DH5α, pBAD33-gp1.5 H18E | This study |
| YZ1922 | DH5α, pBAD33-gp1.5 C19Y | This study |
| YZ1923 | DH5α, pBAD33-gp1.5 Ctdel6 | This study |
| YZ1924 | DH5α, pBAD33-gp1.5 V12E | This study |
| YZ1925 | DH5α, pBAD33-gp1.5 G13E | This study |
| YZ1928 | DH5α, pBAD33-gp1.5 C14Y | This study |
| YZ1929 | DH5α, pBAD33-gp1.5 A16E | This study |
| YZ1930 | DH5α, pBAD33-gp1.5 H18Y | This study |
| YZ2021 | MG1655, *cpxA::Cam-Iscel*, pWRG99 | This study |
| YZ2022 | MG1655, *cpxR ^D15::Cam-Iscel^*, pWRG99 | This study |
| YZ2027 | MG1655, *cpxA^R93S^, cpxR ^D15::Cam-Iscel^*, pWRG99 | This study |
| YZ2030 | MG1655, *cpxR^D15A^* | This study |
| YZ2031 | MG1655, *cpxA^R93S^*, *cpxR^D15A^* | This study |
| YZ2033 | MG1655, *cpxA^R191L^* | This study |
| YZ2040 | iVEC3, pGEN-luxCDABE-pspAp | This study |
| YZ2043 | DH5α, pCA24N-cpxA R93S | This study |
| YZ2045 | DH5α, pCA24N-cpxA R191L | This study |

1	Kronborg, K., Wang, L., Schicketanz, M., Gerdes, K. & Zhang, Y. E. Phage Portal Proteins Suppress Bacterial Stringent Response to Promote Infection. *bioRxiv*, 2026.2001.2027.700999 (2026). <https://doi.org/10.64898/2026.01.27.700999>
