## Supplementary material for "Phage T7 microprotein Gp1.5 modulates Cpx-mediated stress adaptation to promote infection": Table S2

| **Number** | **Description** | **Sequence** |
| --- | --- | --- |
| pYZ 34 | pCA24Nf | GGCCCTTTCGTCTTCACCTC |
| pYZ 35 | pCA24Nr | GGCAACCGAGCGTTCTGAAC |
| pYZ 64 | pKD4-k1 | cagtcatagccgaatagcct |
| pYZ 72 | pNTRSD-seqF | GGAAACAGAATTAAGCTATG |
| pYZ 73 | pNTRSD-seqR | GTATCAGGCTGAAAATCTTC |
| pYZ 403 | IsceI-Cam-seqF | CCCTTGTTACACCGTTTTCC |
| pYZ 404 | pBAD33-seqF | ACACTTTGCTATGCCATAGC |
| pYZ 405 | pBAD33-seqR | CAGACCGCTTCTGCGTTCTG |
| pYZ 470 | pUT18C-seqF | TGTTCGACGATGGGCTG |
| pYZ 471 | pKT25-seqR | CTTCGCTATTACGCCAGC |
| pYZ 472 | pKT25-seqF | GCCATTATGCCGCATCTG |
| pYZ 588 | pUT18C-seqR2 | gagcagattgtactgagagtgc |
| pYZ 869 | pK(N)T25-seq-R | ccttcgccacggccttgatg |
| pYZ 870 | pK(N)T25-seq-F | TTCCGGCTCGTATGTTG |
| pYZ 954 | QCGp1.5-DDD-A/N-F | TATGCCAGATGGTCACGC |
| pYZ 955 | QCGp1.5-DDD-AAA-R | tgaccatctggcataGcaGcaGcgctacagtggagcgc |
| pYZ1040 | DcpxA-conf-F | GCACATTTCCAACCTGC |
| pYZ1041 | DcpxA-conf-R | GCTATCAGCGTCGCATC |
| pYZ1050 | 60mer-cpxA-F | accgccaggacagcgtttgttattggtgaccaccgaaggcCTAGACTATATTACCCTGTTATCCC |
| pYZ1051 | 60mer-cpxA-R | cgaatgatctgcatttcgctgcgttcagcgccgatcacgcATTTAAATGGCGCGCCTTAC |
| pYZ1073 | XbaI-cpxA-F | gcTCTAGAGATGATAGGCAGCTTAACCG |
| pYZ1074 | XmaI-cpxA-R | cccCCCGGGGACTCCGCTTATACAGCG |
| pYZ1075 | XbaI-gp1.5-F | gcTCTAGAGatgatgtacttaatgccattactc |
| pYZ1076 | XmaI-gp1.5-R | cccCCCGGGGAGCGTGACCATCTGG |
| pYZ1142 | 80mer-cpxAE91K | gtgggcaccgccaggacagcgtttgttattggtgaccaccaAAGGCCgcgtgatcggcgctgaacgcagcgaaatgcagatcattcg |
| pYZ1143 | 80mer-cpxA24 | ggcaccgccaggacagcgtttgttattggtgaccaccgaaggccgcgtggaactggtcggtccgttctccgtgcgtgatg |
| pYZ1144 | DcpxR-conf-F | TGGCTTAATGAACTGACTGC |
| pYZ1145 | DcpxR-conf-R | CATGCTGCTCAATCATCAG |
| pYZ1158 | iVEC-B2H-R | AGTCGGGAAACCTGTCGTG |
| pYZ1159 | IVEC-B2H-F | ACACAGGAAACAGCTATGACCA |
| pYZ1160 | iVEC-araCBAD-F | ctggcacgacaggtttcccgactGGTGATGTCGGCGATATAG |
| pYZ1161 | iVEC-araCBAD-R | catggtcatagctgtttcctgtgtCGGGTATGGAGAAACAGTAGAG |
| pYZ1162 | M13rev | TGGTCATAGCTGTTTCCTGT |
| pYZ1163 | araC-R | GGATGAAGCGCACCAG |
| pYZ1203 | 40bp-gp1.5-trxA-F | taactggtaatacgactcactaaaggaggtacacaccATGAGCGATAAAATTATTCACC |
| pYZ1204 | 40bp-gp1.5-trxA-R | atgaagtcgaaacatatagtgtctcctttagtgagtcgtaTTACGCCAGGTTAGCG |
| pYZ1205 | dgp1.5-conf-F | tacgactcactaaaggaggtac |
| pYZ1206 | dgp1.5-conf-R | gaagtcgaaacatatagtgtct |
| pYZ1217 | QC-gp1.5-I9E-F | cattactcGAAgtcattgtaggatgccttgc |
| pYZ1218 | QC-gp1.5-I9E-R | acaatgacTTCgagtaatggcattaagtacataccc |
| pYZ1219 | QC-gp1.5-L17R-F | ccttgcgcGccactgtagcgatgatgatatg |
| pYZ1220 | QC-gp1.5-L17R-R | tacagtggCgcgcaaggcatcctac |
| pYZ1226 | iVECcpxPp-F | tgtcattttctgaaactctcatgtgTGTTTAAATACCTCCGAGGC |
| pYZ1227 | iVECcpxPp-R | taatgaatgaaatttttttagtcatCATTTGCTCCCAAAATCTTTC |
| pYZ1228 | pGEN-seq-F | aatcgtttgcactgtctctg |
| pYZ1229 | pGEN-seq-R | ttcattttctacaacatcataaagg |
| pYZ1238 | QC-gp1.5_M2E-F | CCATGGgtGAgtacttaatgccattactcatcg |
| pYZ1239 | QC-gp1.5_M2E-R | ttaagtacTCacCCATGGTATATCTCCTTC |
| pYZ1240 | QC-gp1.5_Y3E-F | TGGgtatgGaGttaatgccattactcatcgtc |
| pYZ1241 | QC-gp1.5_Y3E-R | cattaaCtCcatacCCATGGTATATCTCCTTC |
| pYZ1242 | QC-gp1.5_L4E-F | gtatgtacGAaatgccattactcatcgtc |
| pYZ1243 | QC-gp1.5_L4E-R | atggcattTCgtacatacCCATGGTATATCTCC |
| pYZ1244 | QC-gp1.5_M5E-F | tgtacttaGAgccattactcatcgtcattg |
| pYZ1245 | QC-gp1.5_M5E-R | aatggcTCtaagtacatacCCATGGTATATCTC |
| pYZ1246 | QC-gp1.5_P6E-F | acttaatgGAattactcatcgtcattgtagg |
| pYZ1247 | QC-gp1.5_P6E-R | tgagtaatTCcattaagtacatacCCATGG |
| pYZ1248 | QC-gp1.5_L7E-F | taatgccaGAactcatcgtcattgtaggatg |
| pYZ1249 | QC-gp1.5_L7E-R | cgatgagtTCtggcattaagtacatacCCATG |
| pYZ1250 | QC-gp1.5_L8E-F | tgccattaGAGatcgtcattgtaggatgcc |
| pYZ1251 | QC-gp1.5_L8E-R | atgacgatCTCtaatggcattaagtacatacCC |
| pYZ1252 | QC-gp1.5_V10E-F | actcatcgAGattgtaggatgccttgcg |
| pYZ1253 | QC-gp1.5_V10E-R | cctacaatCTcgatgagtaatggcattaag |
| pYZ1254 | QC-gp1.5_I11E-F | tcatcgtcGAAgtaggatgccttgcgctccac |
| pYZ1255 | QC-gp1.5_I11E-R | atcctacTTCgacgatgagtaatggcattaag |
| pYZ1256 | QC-gp1.5_V12E-F | cgtcattgAaggatgccttgcgctccactg |
| pYZ1257 | QC-gp1.5_V12E-R | ggcatcctTcaatgacgatgagtaatggc |
| pYZ1258 | QC-gp1.5_G13E-F | cattgtagAatgccttgcgctccactgta |
| pYZ1259 | QC-gp1.5_G13E-R | caaggcatTctacaatgacgatgagtaatggc |
| pYZ1260 | QC-gp1.5_C14E-F | ttgtaggaGAGcttgcgctccactgtagc |
| pYZ1261 | QC-gp1.5_C14E-R | agcgcaagCTCtcctacaatgacgatgagtaatg |
| pYZ1262 | QC-gp1.5_C14Y-F | ttgtaggaTATcttgcgctccactgtagc |
| pYZ1263 | QC-gp1.5_C14Y-R | agcgcaagATAtcctacaatgacgatgagtaatg |
| pYZ1264 | QC-gp1.5_L15E-F | taggatgcGAAgcgctccactgtagcgatgat |
| pYZ1265 | QC-gp1.5_L15E-R | tggagcgcTTCgcatcctacaatgacgatgag |
| pYZ1266 | QC-gp1.5_A16E-F | atgccttgAgctccactgtagcgatgatg |
| pYZ1267 | QC-gp1.5_A16E-R | agtggagcTcaaggcatcctacaatgacg |
| pYZ1268 | QC-gp1.5_L17E-F | gccttgcgGAGcactgtagcgatgatgatatgc |
| pYZ1269 | QC-gp1.5_L17E-R | ctacagtgCTCcgcaaggcatcctacaatgac |
| pYZ1270 | QC-gp1.5_H18E-F | tgcgctcGaGtgtagcgatgatgatatgcc |
| pYZ1271 | QC-gp1.5_H18E-R | cgctacaCtCgagcgcaaggcatcctac |
| pYZ1272 | QC-gp1.5_H18Y-F | tgcgctcTaTtgtagcgatgatgatatgcc |
| pYZ1273 | QC-gp1.5_H18Y-R | cgctacaAtAgagcgcaaggcatcctac |
| pYZ1274 | QC-gp1.5_C19E-F | cgctccacGAGagcgatgatgatatgccagat |
| pYZ1275 | QC-gp1.5_C19E-R | tcatcgctCTCgtggagcgcaaggcatccta |
| pYZ1276 | QC-gp1.5_C19Y-F | cgctccacTATagcgatgatgatatgccagat |
| pYZ1277 | QC-gp1.5_C19Y-R | tcatcgctATAgtggagcgcaaggcatccta |
| pYZ1278 | QC-gp1.5_Ctdel6-F | atgatgattaaGAATTCGAGCTCCGTC |
| pYZ1279 | QC-gp1.5_Ctdel6-R | AATTCttaatcatcatcgctacagtggag |
| pYZ1280 | pBAD33-araC_seq-F | ATCTGCTCATGTTTGACAGC |
| pYZ1306 | pGEN-seq-R | CAGATTTCGTGATGCTTGTC |
| pYZ1341 | gp1.5-conf-u160bp-F | AATTCCTTGCGGCTTTG |
| pYZ1342 | gp1.5-conf-d160bp-R | ACGCTCGGTGCCAAAG |
| pYZ1488 | 60mer_cpxA:cam-Iscel_F | CTTGCGTGGTCGCGGCTATCTGATGGTTTCTGCTTCatgACTAGACTATATTACCCTGTTATCCC |
| pYZ1489 | 60mer_cpxA:cam-Iscel_R | ATGCGGCGTAAACGCCTTATCCTGCCTGCAAATGCGAAGTATTTAAATGGCGCGCCTTAC |
| pYZ1496 | cpxAA187E_F | GAGTCTGGaAAAACCGGCGCGTAAG |
| pYZ1497 | cpxAA187E_R | CCGGTTTTtCCAGACTCCAGGCCAAC |
| pYZ1498 | cpxAR191L_F | ACCGGCGttgAAGCTGAAAAACGCTGCC |
| pYZ1499 | cpxAR191L_R | TCAGCTTcaaCGCCGGTTTTGCCAGA |
| pYZ1505 | iVECpspAp2-F | tgtcattttctgaaactctcatgtgGTTCGCCTCACCAAGTA |
| pYZ1506 | iVECpspAp2-R | taatgaatgaaatttttttagtcatAATGTTGTCCTCTTGATTTC |
| pYZ1516 | HindIII-gp1.7-R1 | CCCaagcttatacacccagttgcttgtac |
| pYZ1517 | 60mer_cpxRD51:cam-Iscel_F | CTTGATCTTCTGGACGACAGCATTGATTTACTTTTGCTTGCTAGACTATATTACCCTGTTATCCC |
| pYZ1518 | 60mer_cpxRD51:cam-Iscel_R | TTTTAATGTGTCGATACCATTTTTCTTCGGCATCATTACGATTTAAATGGCGCGCCTTAC |
| pYZ1519 | 80mer-cpxRD51A | CTTGATCTTCTGGACGACAGCATTGATTTACTTTTGCTTGcCGTAATGATGCCGAAGAAAAATGGTATCGACACATTAAAA |
| pYZ1528 | QC_cpxAR93S_F | CCGAAGGCAGCGTTATCGGTGCTGAACG |
| pYZ1529 | QC_cpxAR93S_R | gatAacgcTGCCTTCggtggtcaccaata |
| pYZ1532 | 40bp-gp1-trxA-F | tgctggatacatggctaagctgatttgggaatctgtgagcTAAATGAGCGATAAAATTATTCACC |
| pYZ1533 | BamHI-gp1(830bpdown)-F | ggGGATCCaagtcaagctgggcactaag |
| pYZ1535 | T7gp1.1-seqF | ggtagccaccttcgtaagac |
| pYZ1536 | T7gp1.3-seqF | tagggacaatgcttaaggtc |
